# Loss of the RNA-binding protein PTBP1 in intestinal epithelial cells disrupts spatial organization of the mouse colonic mucosa

**DOI:** 10.64898/2026.12.07.771985

**Authors:** Ruijie Zhang, Siyuan Liang, Guanying Bianca Xu, Lingfan Jiang, Tianhan Wang, Abrory A. C. Pramana, Alexis Lindahl, Wenyan Mei, Yuan-Xiang Pan, Hong Chen, Michael Robben

## Abstract

**Background:** Intestinal epithelial loss of polypyrimidine tract binding protein 1 (PTBP1) causes spontaneous colitis, but its effects on epithelial specialization and mucosal organization remain incompletely defined.

**Objective:** To characterize epithelial defense programs, spatial organization, and lymphoid responses following intestinal epithelial PTBP1 loss.

**Design:** We integrated histopathology, molecular assays, single-cell RNA sequencing data (three mice per genotype), and spatial transcriptomics (eight controls and seven knockouts) in mice with constitutive intestinal epithelial *Ptbp1* deletion initiated during embryogenesis and controls. Spatial unrolling of colon sections (three mice per genotype) mapped epithelial organization along proximal–distal and serosa–luminal axes. We also assessed lymphoid organization and spatial gene-expression patterns in surrounding tissue.

**Results:** Epithelial PTBP1 loss diminished mature-colonocyte defense programs, with lower epithelial REG3B/REG3G expression and reduced STAT3 activation in whole-colon tissue. These changes coexisted with proliferative expansion, goblet-cell depletion, and increased intestinal permeability. Exploratory analyses identified epithelial splice-junction changes involving RNA-processing and cell-cycle genes. Spatial unrolling revealed weakened proximal–distal colonocyte gradients and disrupted crypt-depth organization, with progenitor-associated signals extending toward the lumen. Knockout colons showed increased immature isolated lymphoid follicle frequency, while dark-zone-like compartments exhibited inflammatory enrichment, weaker cell-cycle programs, and lower inferred B-cell abundance. Complementary spatial analyses identified altered patterns of immune-defense-associated gene expression in tissue surrounding lymphoid structures.

**Conclusion:** These findings support a role for PTBP1 in maintaining epithelial defense programs and regional specialization. Constitutive epithelial PTBP1 loss is accompanied by proliferative expansion and mucosal lymphoid remodeling.

**KEY MESSAGES:** **What is already known on this topic**

- Constitutive intestinal epithelial deletion of polypyrimidine tract binding protein 1 (PTBP1) causes spontaneous colitis in mice, but its effects on specialized colonocyte functions and mucosal spatial organization remain incompletely defined.

**What this study adds**

- Constitutive loss of PTBP1 in the mouse intestinal epithelium causes proliferative expansion, reduced antimicrobial programs in mature colonocytes, disrupted proximal–distal and crypt-depth epithelial organization, and increased intestinal permeability.
- Barrier dysfunction and inflammation accompany gut-associated lymphoid tissue (GALT) remodeling, including increased isolated lymphoid follicle frequency and altered spatial patterns of immune-defense-associated signals around lymphoid structures.

**How this study might affect research, practice or policy**

- These findings extend the role of epithelial PTBP1 beyond proliferative control to colonocyte antimicrobial specialization and spatial organization, providing a cellular and spatial basis for testing how these epithelial defects contribute to barrier dysfunction and lymphoid remodeling in colitis.

## INTRODUCTION

The colonic epithelium forms a rapidly renewing barrier that supports water and electrolyte absorption while separating luminal microbes from underlying tissues [1–3]. Homeostasis depends on ordered crypt architecture, coordinated stem-to-surface maturation, and specialized epithelial functions, including mucus production, microbial sensing, and antimicrobial defense [1, 2, 4]. These functions vary along crypt-depth and proximal–distal axes, which organize regional colonocyte states and local immune and microbial niches [1, 4–6]. Distinct mid–distal colonocyte populations can recruit T-cell help during bacterial infection, linking epithelial regional identity to barrier defense [6].

Epithelial dysfunction can contribute to mucosal inflammation. Disrupted mucus integrity permits microbial encroachment, while antimicrobial effectors influence bacterial containment and inflammatory responses [2, 7–9]. Cytokine pathways, including JAK–STAT signaling, connect epithelial defense to survival and regeneration, but their effects depend on tissue and disease context [10–12]. Colonic lymphoid structures, including isolated lymphoid follicles (ILFs) and colonic patches, provide organized sites for mucosal immunity [13, 14]. Epithelial injury during experimental colitis can promote microbiota-dependent formation of additional colonic lymphoid tissues, linking barrier disruption and microbial exposure to changes in mucosal immune organization [15]. Altered organization of colonic lymphoid aggregates has also been documented in patients with ulcerative colitis [16].

Post-transcriptional regulation provides an additional level of control over epithelial identity and stress responses. Polypyrimidine tract-binding protein 1 (PTBP1), also known as heterogeneous nuclear ribonucleoprotein I (hnRNP I), regulates alternative pre-mRNA splicing [17, 18], a process implicated in intestinal inflammation [19] and in the development of colorectal tumors [20]. In these tumors, PTBP1 is overexpressed [21] and can promote cancer-cell growth through its effects on energy metabolism and cell survival [22, 23]. In mice, constitutive Villin-Cre–mediated deletion of *Ptbp1* in the intestinal epithelium disrupts neonatal immune adaptation and causes spontaneous colitis followed by colorectal neoplasia [24]. Previous single-cell profiling of this model inferred epithelial–immune communication, but the effects of PTBP1 loss on mature colonocyte defense and regional epithelial organization remain incompletely defined [25].

In this study, we investigated the effects of constitutive intestinal epithelial PTBP1 loss on colonic tissue anatomy and function. PTBP1 loss was accompanied by longer and wider colonic crypts, altered mature colonocyte states, and increased intestinal permeability. We analyzed splice-junction usage in single-cell and spatial transcriptomic data to identify RNA-processing changes associated with PTBP1 loss. Here, we report reduced mature-colonocyte antimicrobial programs, disrupted epithelial organization along the proximal–distal and crypt-depth axes, and mucosal lymphoid remodeling with altered spatial patterns of immune-defense-associated signals in surrounding tissue.

## METHODS

### Animals and tissue phenotyping

Intestinal epithelial PTBP1 knockout (KO; *Ptbp1^flox/flox^*; Villin-Cre^+/−^) mice [24] were compared with Cre-negative *Ptbp1^flox/flox^* wild-type (WT) controls under University of Illinois Urbana-Champaign Institutional Animal Care and Use Committee (IACUC) protocol 20119. Previous characterization of this model reported no sex-related difference in the development of colonic inflammation [24]. Mice received an AIN-93M diet from weaning. Separate experimental cohorts were used. Hematoxylin and eosin (H&E) and Alcian blue–periodic acid–Schiff (AB–PAS) staining assessed crypt morphology and goblet cells. Crypt measurements were summarized per mouse; goblet-cell counting was blinded.

### Intestinal permeability

Following a 12-h fast with water available, seven mice per genotype received fluorescein isothiocyanate–conjugated dextran (FITC–dextran; 4 kDa; Sigma-Aldrich, 46944; 60 mg/mL in phosphate-buffered saline; 150 µL/mouse) by oral gavage. Plasma collected at 4 h was diluted 1:10 and measured fluorometrically at excitation/emission wavelengths of 495/525 nm. FITC–dextran concentrations were interpolated from a standard curve and multiplied by 10 to account for dilution. Genotypes were compared using a two-sided Welch’s t-test.

### RNA isolation and quantitative PCR

RNA was extracted from whole-colon tissue from 26 WT and 30 KO mice using TRIzol and the Direct-zol RNA Miniprep Plus Kit (Zymo Research). cDNA was synthesized using the High-Capacity cDNA Reverse Transcription Kit (Applied Biosystems, Thermo Fisher Scientific). *Reg3b* and *Reg3g* were quantified in technical duplicate using SYBR Green PCR Master Mix on an Applied Biosystems StepOnePlus or 7500 Real-Time PCR System. Transcript abundance was calculated from gene-specific standard curves and normalized to the geometric mean of *Rpl7a*, *Actb*, and *Tbp* [26].

### Immunofluorescence and image quantification

REG3B and REG3G were assessed on optimal cutting temperature compound (OCT)-embedded colonic Swiss-roll sections from 6 WT and 5 KO mice using anti-REG3B (Bio-Techne, AF5110) and anti-REG3G (LifeSpan BioSciences, LS-B15393). PTBP1 staining (clone A-4, Santa Cruz Biotechnology, sc-515282) was evaluated descriptively in two fields from one mouse per genotype. Paraffin sections from a separate cohort (3 WT and 3 KO) were stained with Alexa Fluor 488-conjugated anti-Ki-67 (clone SolA15, Thermo Fisher Scientific, 53-5698-82). Images were acquired on Zeiss LSM 700 or 880 confocal microscopes. Image quantification was blinded to genotype. Epithelial REG3 signal was normalized to DAPI-positive area and averaged within each mouse, separately by region for REG3B. The fraction of Ki-67-positive epithelial nuclei was calculated for every analyzable crypt in each acquired image and averaged per mouse.

### Protein extraction and western blotting

Whole-colon lysates from four mice per genotype were immunoblotted for STAT3 phosphorylated at Tyr705 (pSTAT3, Abcam, ab76315), total STAT3 (Cell Signaling Technology, 9139), and β-actin (Santa Cruz Biotechnology, sc-47778). Bands were detected with SuperSignal West Dura substrate (Thermo Fisher Scientific) and quantified using a Thermo Fisher Scientific iBright system. For each mouse, the pSTAT3/total STAT3 ratio was calculated from band intensities normalized to their respective β-actin loading controls.

### Single-cell transcriptomics and splice-junction analysis

Colonic scRNA-seq data from our previously published study (BioProject PRJNA1027348; three mice per genotype; [25]) were aligned to mm10 using STARsolo [27], retaining gene-expression and splice-junction counts. Seurat processing comprised quality control, SCTransform normalization, dimensionality reduction, clustering, and marker-based annotation, followed by intestinal epithelial cell (IEC) subsetting [28–30]. Differential IEC subtype composition between genotypes was assessed using speckle [31]. Monocle3 trajectories were rooted in *Lgr5*-positive stem cells [32]. Rank-based gene-set scores calculated using singscore [33] were used to construct proximal–distal identity and crypt-depth maturation indices; sample–cell-type summaries were analyzed using mixed-effects models. Crypt-depth concordance with pseudotime was assessed by Spearman correlation. Seurat differential expression, clusterProfiler enrichment [34], and pySCENIC regulon analyses [35] characterized epithelial changes.

Differential expression was tested within annotated cell populations (Bonferroni-adjusted p < 0.05; |log_2_FC| > 1); regulon activity was compared at the cell level. MARVEL tested subtype-specific junction usage [36]; differential junctions required p < 0.05 and an absolute KO–WT difference in percent spliced in (|ΔPSI|) ≥ 5 percentage points. *Ptbp1* junctions were mapped to the floxed interval; genes containing differential splice junctions were intersected with public PTBP1 cross-linking and immunoprecipitation (CLIP) targets [37].

### Spatial transcriptomic analysis

Visium profiling used colonic Swiss rolls from litter-matched male mice aged 10–11 weeks (8 WT/8 KO). KO_691 was excluded for low tissue-associated reads, leaving 8 WT/7 KO libraries. Space Ranger alignment and Seurat processing preceded compartment annotation and epithelial reclustering. SCTransform-based anchor transfer projected IEC states onto spots [38]. In sections from three mice per genotype with preserved Swiss-roll architecture, manually annotated transects defined normalized proximal–distal and serosa–luminal coordinates for colon unrolling. Spatial weighted gene co-expression network analysis (WGCNA) [39] used mouse-specific spatial pseudobulk bins; module eigengenes were modeled with spatial splines, genotype interactions, and mouse random effects. Differential subtype/domain abundance was assessed using speckle.

Across 8 WT and 7 KO mice, a weighted lymphoid gene signature and spatial adjacency were used to identify foci within lamina propria and lymphoid spots. Marker and spatial evidence were reviewed to classify foci as immature isolated lymphoid follicles, mature lymphoid follicles, or unassigned. For each mouse, frequency was expressed as foci per 1,000 tissue spots and mean size as spots per focus.

Four lymphoid program scores were used for Leiden clustering [40], and marker-defined compartments were mapped onto matched H&E sections. Hallmark gene set enrichment analysis of mouse-level compartment profiles excluded classifier genes [41, 42]. A single-cell reference with refined non-IEC annotations was used to infer spatial cell abundance with cell2location [43]. Surrounding tissue comprised the first three rings of adjacent Visium spots outside lymphoid foci, with overlapping spots counted once per mouse (online supplemental figure S16). Focus classification, compartment analysis, and spatial testing procedures are detailed in online supplemental methods S13–S16.

### Statistical analysis

Mouse-level phenotypes were compared using two-sided Mann–Whitney *U* tests, two-sided Welch’s t-tests, repeated-measures mixed models with Šídák comparisons, or Spearman correlations, as applicable. A one-sided Welch’s *t*-test compared mouse-level mean floxed-region *Ptbp1* junction counts per IEC, with lower counts in KO mice as the prespecified alternative. Data are presented as mean ± SD unless specified otherwise.

Focus frequency, mean focus size, and inferred B-cell abundance in dark-zone-like compartments were compared by two-sided permutation of mouse genotype labels. Within each mouse, SPARK-X [44], Moran’s *I* [45], and mark-weighted Ripley’s *K* [46] tested gene-wise spatial patterns around lymphoid foci (Benjamini–Hochberg *q* < 0.05 per method). For each gene, a two-sided Fisher’s exact test compared the proportion of eligible mice with a detected pattern between genotypes (*p* < 0.05).

### Patient and public involvement

Patients and the public were not involved in this animal study.

## RESULTS

### Epithelial PTBP1 loss remodels colonic crypts and depletes goblet cells

We examined mice with Villin-Cre-mediated deletion of *Ptbp1* exons 3–8 in intestinal epithelial cells (IECs) and wild-type (WT) controls [24] (figure 1A, online supplemental figure S1). Knockout (KO) mice weighed less than WT mice from 4 to 6 weeks of age. At 6 weeks, KO colons were shorter and weighed approximately 1.5 times as much as WT colons (figure 1B–E). Compared with WT controls, KO mice had longer crypts in both the proximal and distal colon (figure 1F–G), as well as wider crypts and lower crypt density (figure 1H–I). Alcian blue–periodic acid–Schiff staining showed fewer goblet cells per crypt in KO mice (figure 1J). Immunofluorescence confirmed the expected reduction in nuclear PTBP1 in the KO epithelium examined (figure 1K).

**Figure 1.**
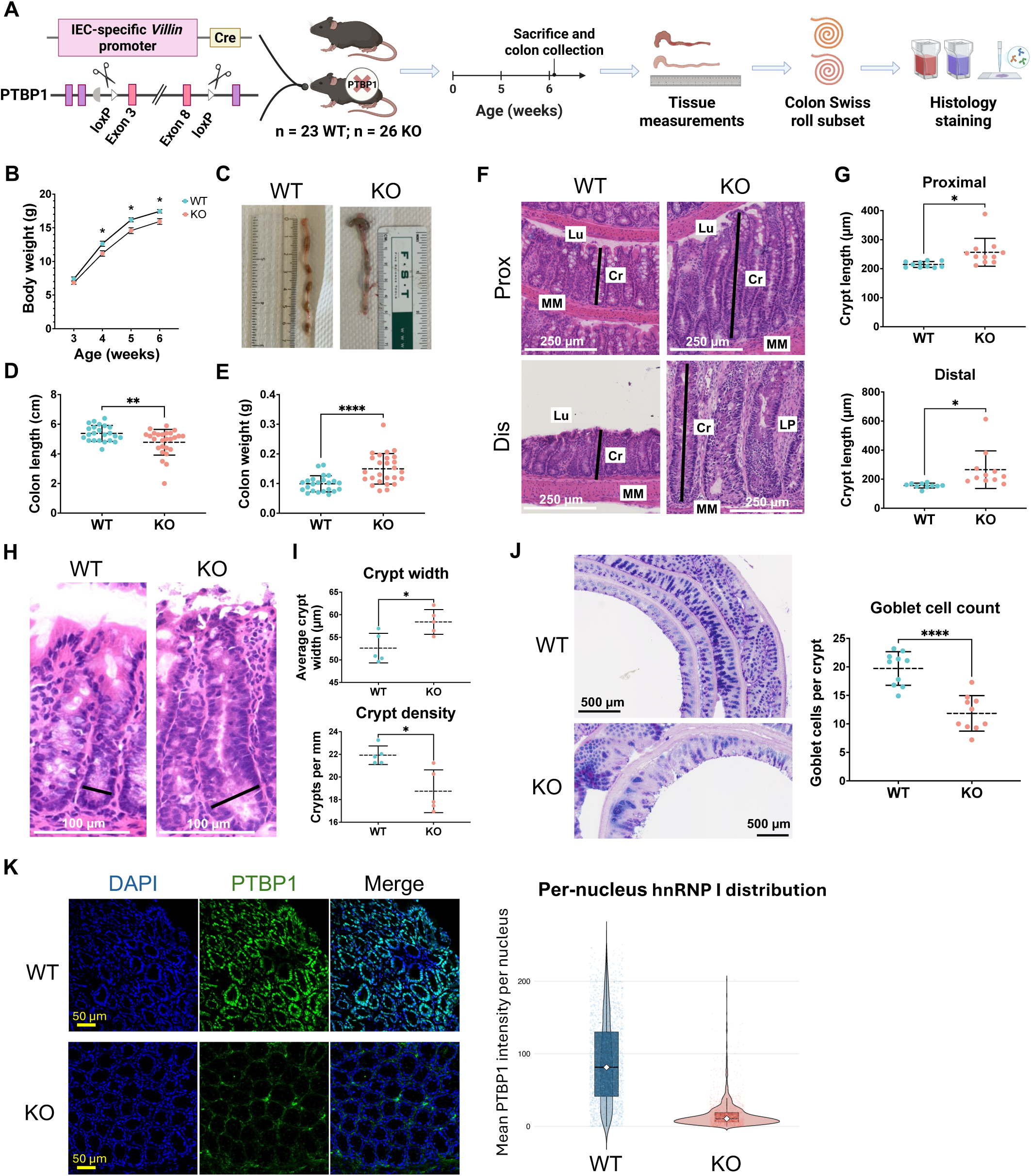
Epithelial PTBP1 deletion alters growth and colonic crypt architecture. (A) Intestinal epithelial cell (IEC)-specific PTBP1 conditional knockout model and experimental workflow. Wild-type (WT) and knockout (KO) colons were collected at 6 weeks for tissue measurements, with a subset used for Swiss-roll histology. (B) Body weight from 3 to 6 weeks, shown as mean ± SEM. (C) Representative WT and KO colons. (D–E) Colon length and weight. (F–G) Representative hematoxylin and eosin (H&E) sections and crypt-length measurements in proximal and distal colon. Black lines in F indicate measured crypt lengths. (H–I) Representative H&E images and quantification of crypt width and density; black lines in H indicate measured crypt widths. (J) Alcian blue–periodic acid–Schiff staining and goblet-cell counts per crypt. (K) Representative PTBP1 immunofluorescence and distributions of mean fluorescence intensity per nucleus. Points represent individual nuclei. Boxes indicate the interquartile range, horizontal lines indicate medians, whiskers extend to the most extreme observations within 1.5 times the interquartile range, and white diamonds indicate means. DAPI labels nuclei. Individual points in D, E, G, I, and J represent mice; these quantifications show mean ± SD. Sample sizes are WT, n=23 and KO, n=26 in B, D, and E; WT, n=10 and KO, n=11 in G; n=5 per genotype in I; and n=10 per genotype in J. Panel K presents descriptive per-nucleus measurements from one mouse per genotype. Body weight was analyzed using a mixed-effects model with Šídák-adjusted WT–KO comparisons at each age. Quantifications in D, E, G, I, and J were compared using two-sided Welch’s t-tests, with proximal and distal crypt lengths tested separately. *p<0.05, **p<0.01, ****p<0.0001. Lu, lumen; Cr, crypt; LP, lamina propria; MM, muscularis mucosae. Scale bars are shown in the images.

### PTBP1 loss shifts colonocyte defense states and inferred maturation profiles

We reanalyzed our published colonic scRNA-seq data from three WT and three mice with Villin-Cre-mediated intestinal epithelial *Ptbp1* deletion [25]. Re-clustering IECs identified by *Epcam*, *Vil1*, and *Cdh1* expression resolved 11 states spanning progenitor, absorptive, and secretory lineages (figure 2A–C). Regional markers distinguished proximal mature colonocytes (P-MC; *Car1/Hmgcs2*) and distal mature colonocytes (D-MC; *Slc26a3/Tgm3*) [47], whereas mid-mature colonocytes (Mid-MC) showed intermediate expression of all four markers. Regional mature colonocyte clusters were further distinguished by immune defense gene expression, with KO-dominant states predominating over WT-dominant states in both proximal and distal lineages in KO mice and a distinct injury-associated *Krt13*⁺*Clu*⁺ distal state occurring more frequently in KO than in WT mice [47–49] (figure 2D).

**Figure 2.**
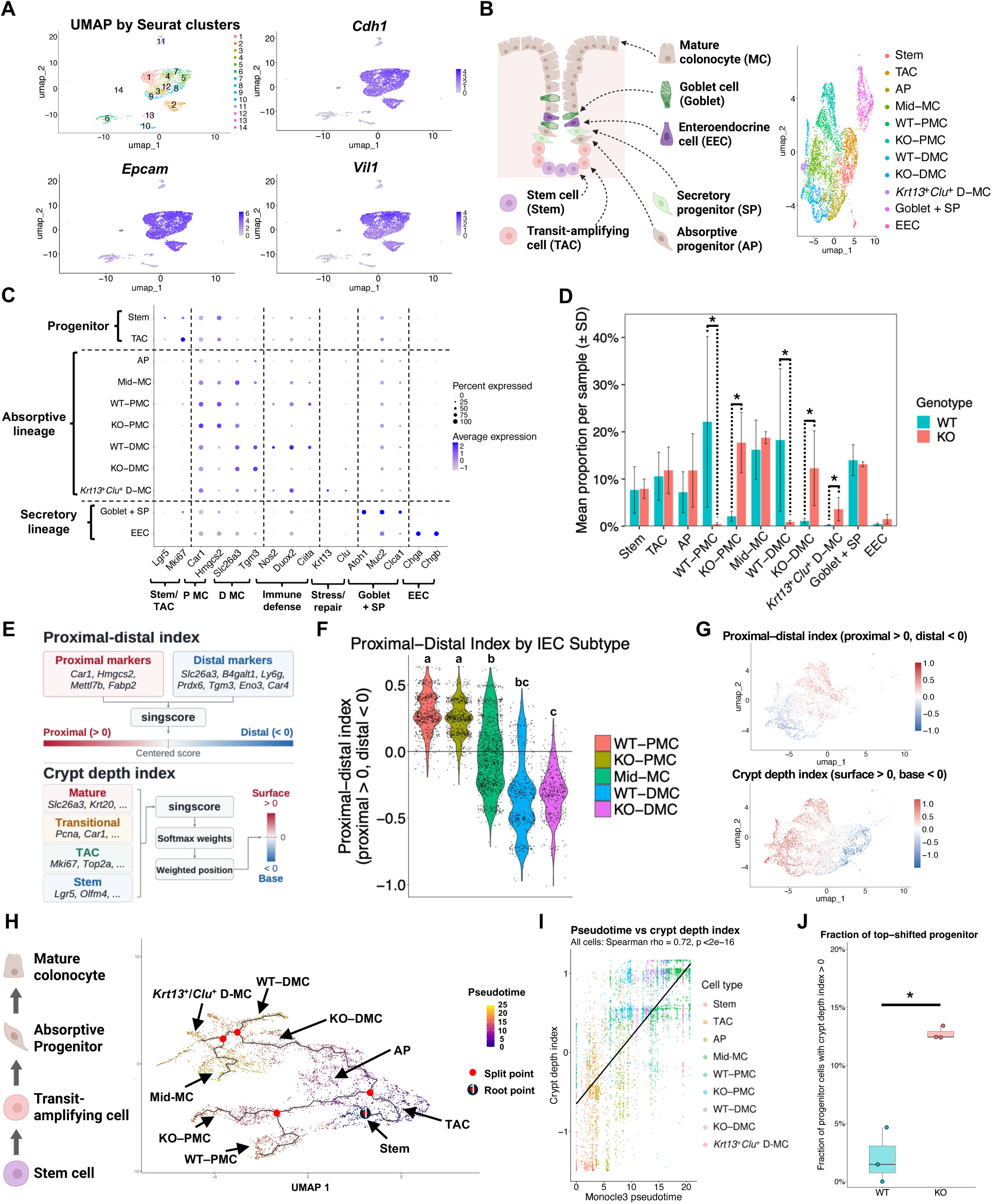
Epithelial PTBP1 deletion shifts IEC states and transcriptomic maturation profiles. (A) Uniform manifold approximation and projection (UMAP) of the single-cell RNA sequencing (scRNA-seq) dataset from three mice per genotype, with Seurat clusters and epithelial marker expression. (B) IEC-state schematic and reclustered IEC UMAP. States include stem cells (Stem), transit-amplifying cells (TAC), absorptive progenitors (AP), mid-mature colonocytes (Mid-MC), proximal and distal mature colonocytes (P-MC and D-MC), *Krt13*^+^*Clu*^+^ D-MC, goblet cells and secretory progenitors (Goblet + SP), and enteroendocrine cells (EEC). Mature colonocytes were subdivided into WT-dominant (WT–PMC and WT–DMC) and KO-dominant (KO–PMC and KO–DMC) states based on relatively higher and lower defense-gene expression. (C) Annotation markers; dot size indicates the percentage of expressing cells and color indicates scaled average expression. (D) IEC-state proportions per sample, shown as mean ± SD; differential abundance was assessed using speckle; *p<0.05 after false discovery rate (FDR) adjustment. (E) Construction of expression-based proximal–distal and crypt-depth indices. Positive and negative regional scores indicate proximal and distal identity; positive and negative crypt-depth scores indicate surface-associated and crypt-base-associated expression profiles. (F) Regional-index distributions across mature colonocyte states. Violins and dots show individual-cell scores; statistical comparisons used median scores for each sample–cell-type combination in a linear mixed-effects model, followed by Tukey-adjusted comparisons. Groups that do not share a letter differ significantly. (G) UMAP projection of both indices. (H) Monocle3 trajectory of the absorptive lineage, rooted in *Lgr5*-positive stem cells. (I) Correlation between pseudotime and crypt-depth index; each point is an absorptive-lineage IEC, colored by state. Spearman ρ=0.72, p<2×10⁻¹⁶. (J) Per-mouse fractions of progenitors (Stem and TAC) with crypt-depth index >0. Boxes indicate the interquartile range, horizontal lines indicate medians, and individual points represent mice (n=3 per genotype). Groups were compared using a two-sided Welch’s t-test. *p<0.05.

Previous studies have used landmark gene expression to infer intestinal epithelial position and relate it to differentiation state [50, 51]. To distinguish regional identity from maturation in the colon, we constructed separate expression-derived indices using singscore [33] (figure 2E). The proximal–distal and crypt-depth indices were consistent with marker-based assignments of regional identity and maturation state, respectively (figure 2F–G, online supplemental figure S2C). In the absorptive lineage, pseudotime correlated with the crypt-depth index (Spearman ρ = 0.72, *p* < 2 × 10⁻¹⁶; figure 2H–I). These indices allowed us to infer the relative positions of individual cells along both axes from their gene expression. We observed a higher proportion of progenitor cells (stem and transit-amplifying cells) with inferred positions toward the crypt top in KO mice than in WT mice (crypt-depth index > 0; figure 2J).

### Epithelial defense suppression accompanies reduced STAT3 signaling

Across pooled IECs, 403 genes were differentially expressed between KO and WT mice. For the subtype-specific comparisons, we combined WT-dominant and KO-dominant states within each regional mature colonocyte population. Distal mature colonocytes showed the greatest number of differentially expressed genes (DEGs) (figure 3A, online supplemental table S1). Of the 403 DEGs in pooled IECs, 129 were annotated to immune or defense responses, and most of these genes (113 of 129, 87.6%) showed lower expression in KO IECs, consistent with the pathway analysis (figure 3B, online supplemental figure S3; online supplemental table S2). These included *Duox2*, *Nos2*, *Reg3*, and the MHC class II genes (online supplemental table S2).

**Figure 3.**
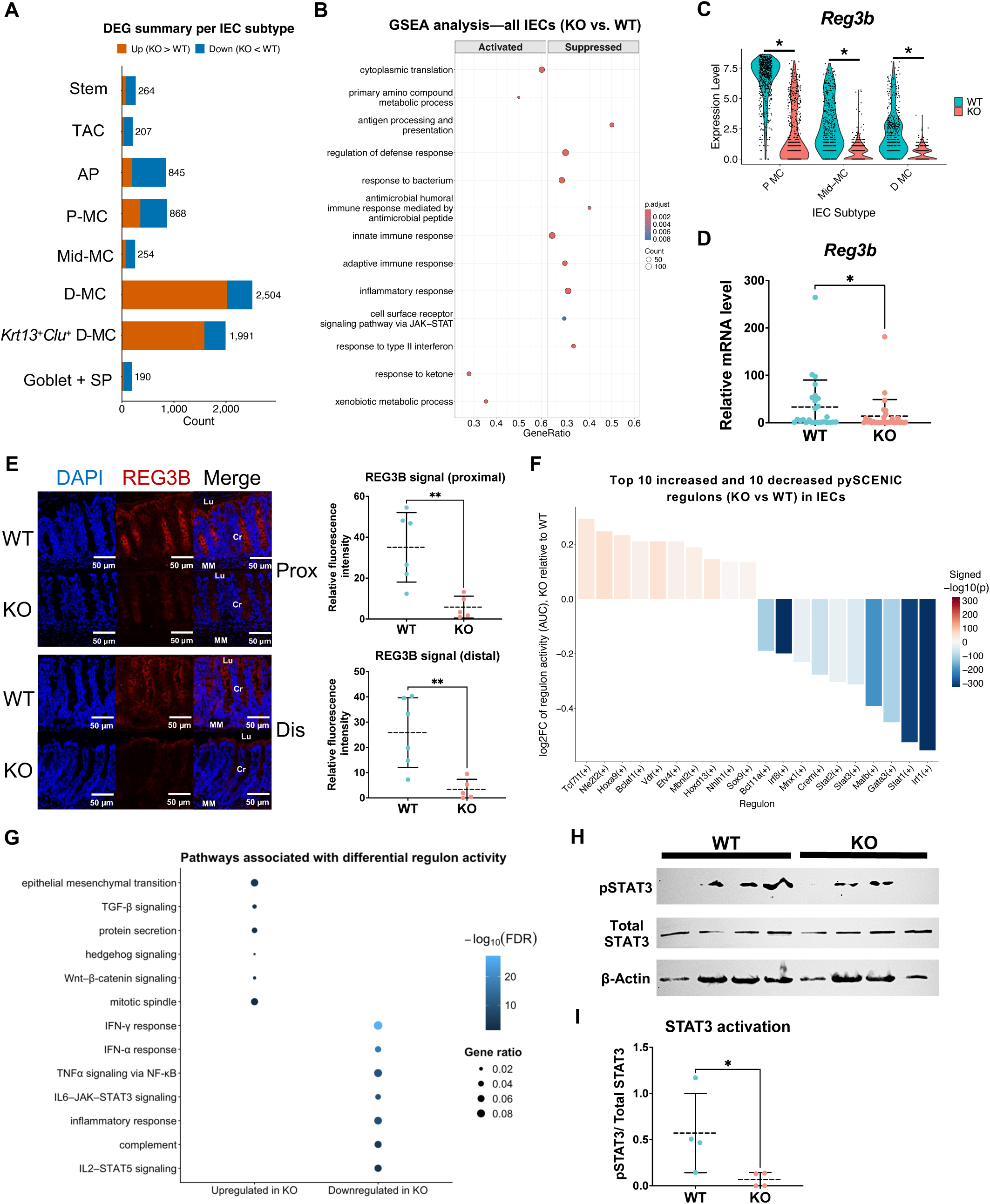
Epithelial PTBP1 deletion reduces defense-gene expression and STAT3 phosphorylation. (A) Differentially expressed gene (DEG) counts across IEC states, separated by direction of change (Bonferroni-adjusted p<0.05 and |log₂ fold change|>1). P-MC and D-MC combine the corresponding WT-dominant and KO-dominant states. The *Krt13*^+^*Clu*^+^ comparison is between KO *Krt13*^+^*Clu*^+^ D-MC and WT D-MC; other comparisons are KO versus WT within the indicated state. (B) Gene set enrichment analysis (GSEA) of Gene Ontology (GO) biological processes in pooled IECs, separated by positive and negative enrichment in KO. GeneRatio indicates the proportion of genes in each tested gene set belonging to its core-enrichment (leading-edge) subset. Dot size indicates the number of core-enrichment genes, and color indicates adjusted p-value. (C) Single-cell *Reg3b* expression in P-MC, Mid-MC, and D-MC. WT–KO comparisons within each state used cell-level, two-sided Wilcoxon rank-sum tests. *Bonferroni-adjusted p<0.05. (D) Whole-colon *Reg3b* quantitative PCR, normalized to the geometric mean of *Rpl7a*, *Actb,* and *Tbp* (WT, n=26; KO, n=30). (E) REG3B immunofluorescence in proximal and distal colon and epithelial fluorescence intensity normalized to DAPI-positive area (WT, n=6; KO, n=5). (F) The 10 most increased and 10 most decreased pySCENIC regulons, ranked by log_2_ fold change in inferred activity (area under the curve, AUC) in KO versus WT IECs. Color indicates the signed −log₁₀(P) from cell-level, two-sided Welch’s t-tests, with positive values indicating higher mean regulon activity in KO and negative values indicating lower mean regulon activity in KO. (G) Hallmark overrepresentation analysis of target genes from the top 50 regulons with higher and the top 50 with lower inferred activity in KO. Dot size indicates gene ratio, and color indicates −log₁₀(FDR). (H–I) Representative immunoblots and quantification of the phosphorylated-to-total STAT3 ratio in whole-colon lysates, calculated from β-actin-normalized band intensities (n=4 mice per genotype). Individual points in D, E, and I represent mice; summaries show mean ± SD. Genotype comparisons in D, E, and I used two-sided Mann–Whitney U tests; proximal and distal measurements in E were tested separately. *p<0.05, **p<0.01, except that C uses Bonferroni-adjusted p-values. DAPI labels nuclei. Lu, lumen; Cr, crypt; MM, muscularis mucosae. Scale bars are shown in E.

*Reg3b* and *Reg3g* showed the largest decreases in expression in KO mice among pooled IEC DEGs annotated to defense response (online supplemental figure S4A and online supplemental table S2). Both transcripts were less abundant across all three mature colonocyte populations, and whole-colon qPCR showed the same pattern (figure 3C–D, online supplemental figure S4B–C). Epithelial staining for both REG3 proteins was also weaker in KO mice, with the REG3B reduction evident in both proximal and distal colon (figure 3E, online supplemental figure S4D).

Inferred activity of IRF and STAT transcription factors was lower in KO IECs (figure 3F, online supplemental figure S5). Target-gene enrichment linked reduced transcription factor activity to immune responses and increased activity to epithelial–mesenchymal transition and cell division (figure 3G). Consistent with reduced inferred STAT3 activity in KO IECs, immunoblotting showed a lower ratio of phosphorylated to total STAT3 in KO whole-colon lysates (figure 3H–I, online supplemental figure S6).

### Splice-junction changes are most numerous in epithelial progenitors

Given PTBP1’s role in RNA splicing, we compared splice-junction usage in WT and KO IECs (figure 4A). Junction counts within the floxed *Ptbp1* region were lower in KO IECs, consistent with epithelial deletion (figure 4B; online supplemental figure S7A). In pooled IECs, we identified 41 differential splice junctions (DSJs) in 31 genes, with 10 junctions showing higher usage and 31 showing lower usage in KO mice (figure 4C, online supplemental table S3). One *Hnrnpa1* junction with higher usage in KO IECs mapped to a transcript annotated for nonsense-mediated decay (NMD), a pathway that can degrade transcripts containing premature stop codons [52], and mouse-level analysis likewise showed higher normalized counts of NMD-associated junctions in KO-dominant colonocytes from KO mice (figure 4C, online supplemental figures S7B–C). Pathway analysis of the 31 genes highlighted RNA processing, translation, oxidative stress responses, MAPK signaling, and cell-cycle regulation (figure 4D, online supplemental table S3).

**Figure 4.**
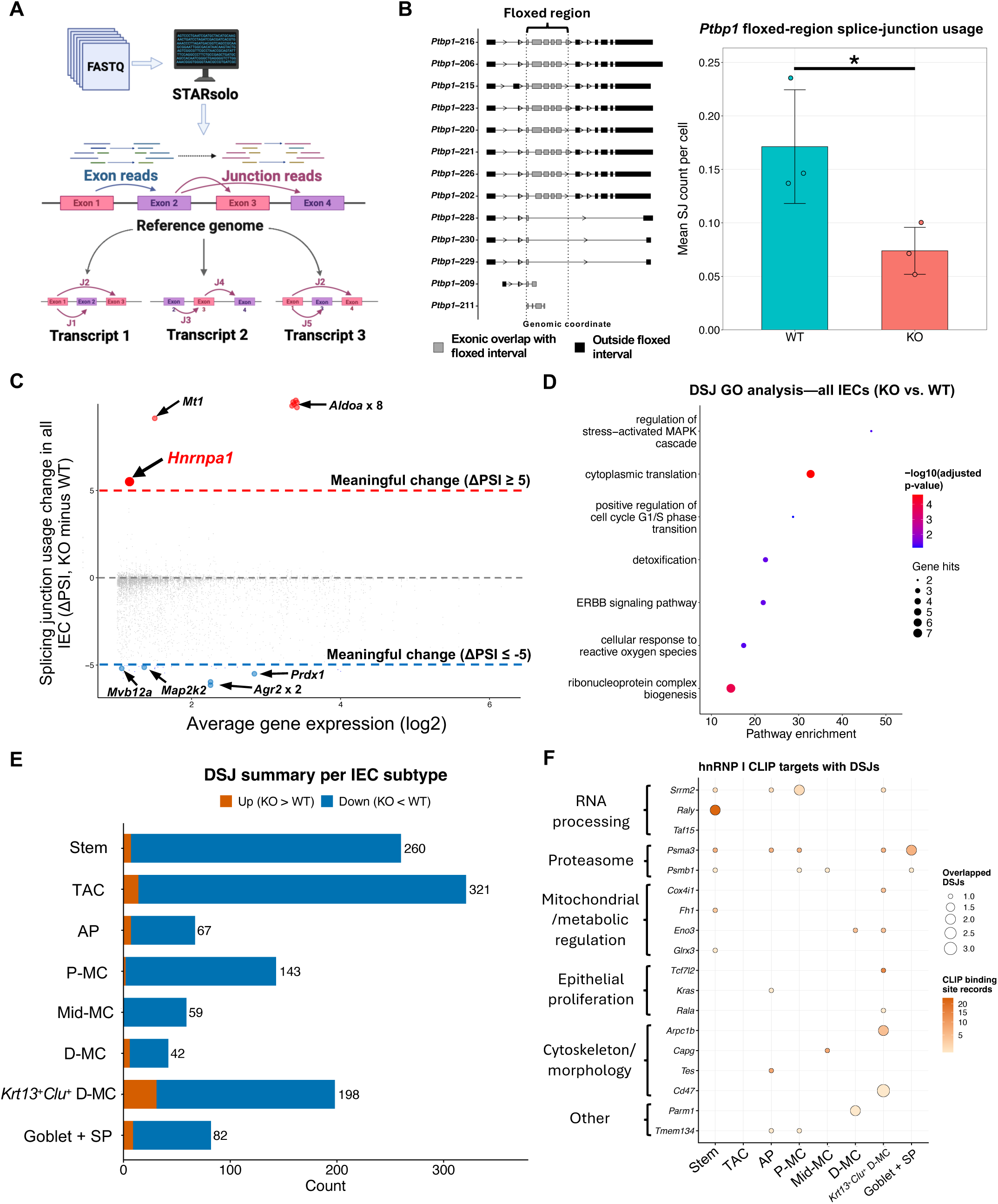
Epithelial PTBP1 deletion alters IEC splice-junction usage. (A) Splice-junction (SJ) analysis workflow. STARsolo-derived exon and junction reads were mapped to reference transcript structures. (B) *Ptbp1* transcript models and mean floxed-region SJ counts per IEC, aggregated within each mouse. Gray exonic regions overlap the floxed interval; black regions lie outside it. Bars show mean ± SD, and points represent mice (n=3 per genotype). A one-sided Welch’s t-test assessed lower counts in KO. *p<0.05. (C) KO–WT changes in percent spliced in (ΔPSI, in percentage points) plotted against average gene expression. Dashed lines mark ΔPSI of +5 and −5 percentage points; selected differential splice junctions (DSJs; nominal p<0.05 and |ΔPSI|≥5 percentage points) are labeled. (D) GO enrichment of DSJ-associated genes in pooled IECs. The x-axis shows fold enrichment (GeneRatio/BgRatio), calculated as the proportion of analyzed DSJ-associated genes annotated to each GO term divided by the corresponding proportion in the background gene set. Dot size indicates the number of DSJ-associated genes annotated to each term, and color indicates −log10(adjusted p-value). (E) DSJ counts by IEC state and direction of junction-usage change. P-MC and D-MC combine WT-dominant and KO-dominant states; the *Krt13*^+^*Clu*^+^ comparison is between KO *Krt13*^+^*Clu*^+^ D-MC and WT D-MC. (F) Candidate direct targets identified by gene-level overlap between DSJ-associated genes and public mouse PTBP1 cross-linking and immunoprecipitation (CLIP) target annotations from POSTAR3, grouped by function. Dot size indicates the number of DSJs associated with each gene in each IEC subtype, and color indicates the summed number of database-reported CLIP binding-site records.

Across eight epithelial subtype comparisons, DSJs involved 483 distinct genes. Transit-amplifying and stem cells had the most DSJs (321 and 260, respectively), with most showing lower usage in KO mice (figure 4E, online supplemental table S4). Subtype-specific analyses of DSJ-associated genes highlighted several of the same pathways identified in pooled IECs (online supplemental figure S8). Of the 483 genes, 18 were also identified as PTBP1 targets by cross-linking and immunoprecipitation in mouse C2C12 myoblasts [37, 53]. These candidate epithelial targets included genes involved in RNA processing, metabolism, proliferation, and cytoskeletal regulation (figure 4F, online supplemental table S5).

### Spatial transcriptomics confirms epithelial defense suppression and reveals disrupted domain organization

We profiled colons from eight WT and seven KO mice by Visium spatial transcriptomics (figure 5A). Histology and marker expression distinguished epithelium, muscularis, lamina propria, and lymphoid tissue (figure 5B–C, online supplemental figure S9A–D). Epithelial spots showed 250 DEGs and 77 DSJs between genotypes, with lower usage in KO for all 77 junctions (figure 5D, online supplemental figure S9E). The single-cell and spatial analyses shared 44 epithelial DEGs and nine genes with DSJs (figure 5E). Shared DEGs included genes involved in antimicrobial defense, interferon responses, stress, and epithelial differentiation (figure 5F).

**Figure 5.**
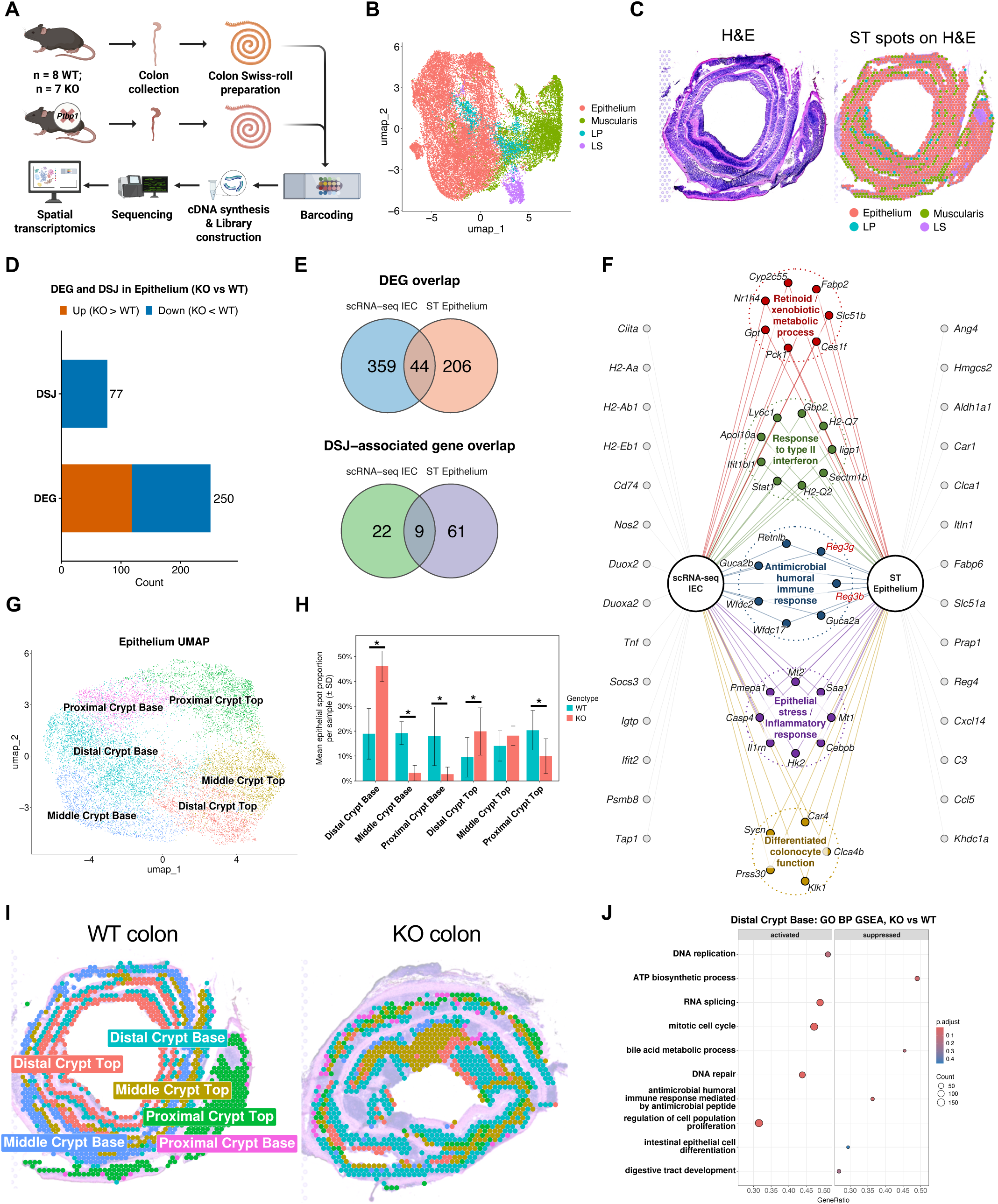
Spatial transcriptomics maps epithelial changes to colonic tissue domains. (A) Spatial transcriptomics (ST) workflow using Swiss-roll colon sections from eight WT and seven KO mice after exclusion of one KO library during quality control. (B) UMAP of ST spots annotated as epithelium, muscularis, lamina propria (LP), or lymphoid structures (LS). (C) Representative H&E section and corresponding compartment annotations. (D) Epithelial DEG and DSJ counts, separated by direction of change in KO versus WT. (E) Cross-platform overlap of epithelial DEGs and DSJ-associated genes. (F) Network showing platform-specific and shared epithelial DEGs, with shared genes grouped by biological function. (G) Epithelial-spot UMAP resolving crypt-base and crypt-top domains in proximal, middle, and distal colon. (H) Epithelial-domain proportions per sample, shown as mean ± SD. Differential abundance was assessed using speckle. *FDR-adjusted p<0.05. (I) Domain annotations projected onto representative WT and KO sections. (J) Selected GO biological process GSEA terms in distal crypt-base spots, comparing KO with WT. The “activated” and “suppressed” facets indicate positive and negative enrichment in KO, respectively; both include nonsignificant terms. GeneRatio indicates the proportion of genes in each tested gene set belonging to its core-enrichment (leading-edge) subset. Dot size indicates the number of core-enrichment genes, and color indicates Benjamini–Hochberg-adjusted p-value across tested gene sets within this domain.

Epithelial tissue subclustering resolved six domains corresponding to crypt-base and crypt-top regions of proximal, middle, and distal colon (figure 5G). KO colons showed disrupted spatial organization of epithelial domains, with higher spot proportions in both distal domains and lower proportions in both proximal domains and the middle crypt-base domain (figure 5H–I). The distal crypt-top domain had the most DEGs (889) among the six epithelial domains (online supplemental figure S10A and online supplemental table S6). In the distal crypt-base domain, RNA splicing and mitotic cell cycle gene sets were positively enriched in KO mice (figure 5J).

### Spatial unrolling reveals altered epithelial gradients and expanded proliferation

Manually annotated transects were used to map epithelial Visium spots onto proximal–distal (*s*) and serosa–luminal (*t*) coordinates (figure 6A). Unrolled maps showed clearer separation of epithelial domains along both axes in WT than in KO sections, a pattern consistent across mice in each group (figure 6B). When scRNA-seq-derived cell-state scores were projected onto the same maps, KO sections showed weaker proximal–distal colonocyte gradients and transit-amplifying cell signals that extended farther toward the lumen than in WT sections (figure 6C–D, online supplemental figure S11A). This was consistent with a higher fraction of Ki-67-positive epithelial nuclei per crypt in KO mice, providing independent evidence of an expanded proliferative compartment (figure 6E). Reduced prediction scores for goblet cells and secretory progenitors were concordant with histological goblet cell depletion (online supplemental figure S11A–D).

**Figure 6.**
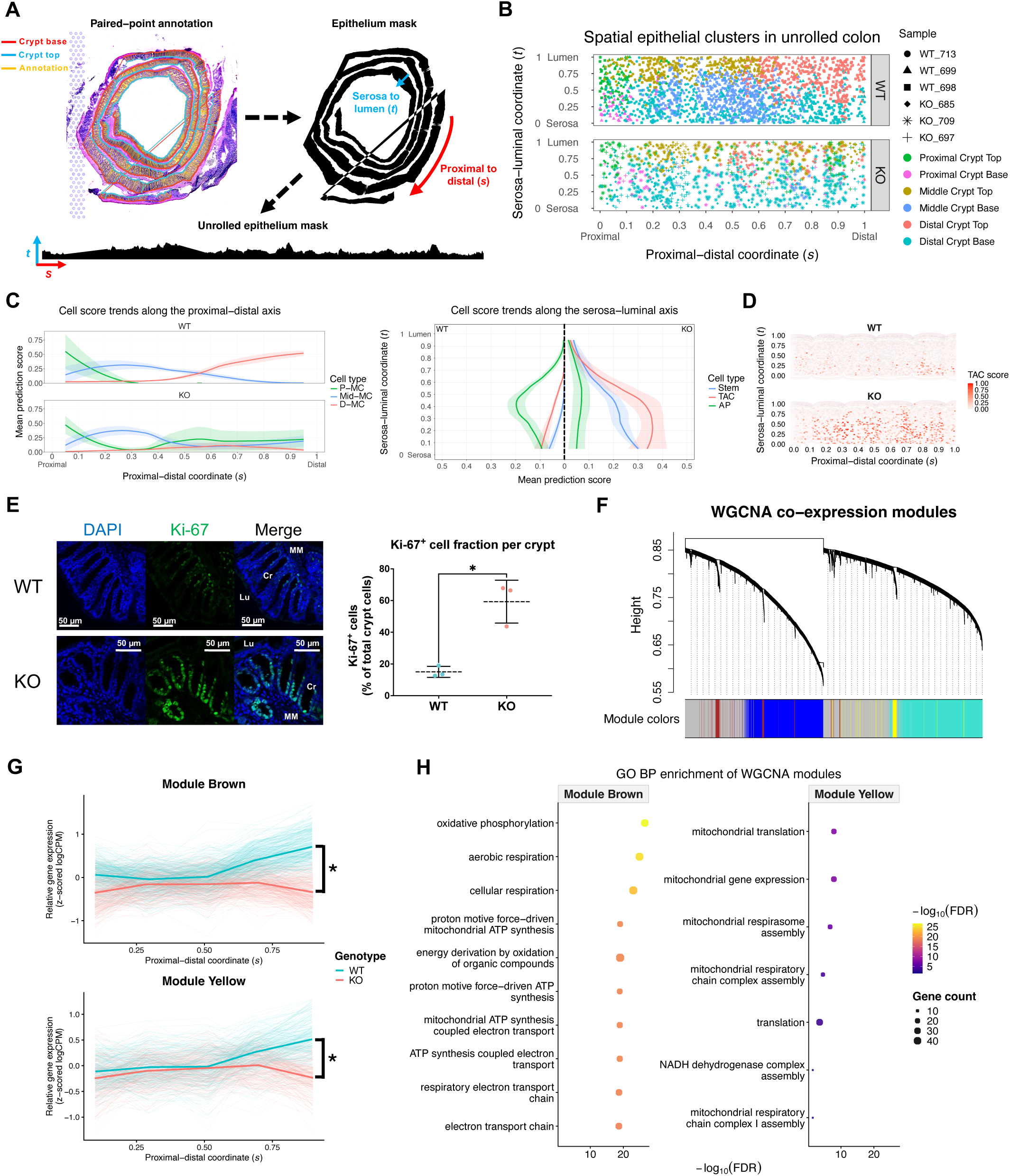
Spatial unrolling reveals altered epithelial gradients and increased crypt proliferation. (A) Epithelial unrolling workflow. Paired annotations on the serosal and luminal sides of the epithelial compartment define an epithelial mask and map spots onto proximal–distal (*s*) and serosa–luminal (*t*) coordinates. Three mice per genotype with preserved Swiss-roll architecture were analyzed. (B) Epithelial domains projected onto unrolled coordinates; colors denote domains and symbols identify mice. (C) Cell-state prediction scores along the proximal–distal axis (P-MC, Mid-MC, and D-MC; left) and serosa–luminal axis (Stem, TAC, and AP; right). Lines show smoothed mean profiles across mice, and ribbons show smoothed mean ± SEM bounds (n=3 mice per genotype). Prediction scores describe transcriptomic similarity to reference states. (D) TAC prediction scores in unrolled epithelium. (E) Ki-67 immunofluorescence and the percentage of Ki-67-positive cells among total crypt epithelial cells. Each point represents a mouse (n=3 per genotype); bars show mean ± SD. Groups were compared using a two-sided Welch’s t-test. *p<0.05. DAPI labels nuclei. Lu, lumen; Cr, crypt; MM, muscularis mucosae. Scale bars are shown in the images. (F) Weighted gene co-expression network analysis (WGCNA) dendrogram and module assignments derived from mouse-specific spatial pseudobulk bins. (G) Relative expression of brown- and yellow-module genes along the proximal–distal axis, expressed as z-scored logCPM. Thin lines show individual genes averaged within genotype and proximal–distal bin; thick lines show the corresponding means across module genes. Asterisks indicate significant genotype-by-proximal–distal position interactions in module eigengenes, assessed using likelihood-ratio tests of weighted linear mixed-effects models. *BH-adjusted p<0.05, with correction across non-gray modules separately for each spatial axis. (H) GO biological process enrichment of the two modules. Dot size indicates gene count, and color indicates −log_10_(FDR). CPM, counts per million.

To identify gene programs associated with the disrupted proximal–distal organization in KO colons, spatial weighted gene co-expression network analysis was performed (figure 6F). We identified two modules with altered proximal–distal expression patterns in KO colons, enriched for oxidative phosphorylation and mitochondrial translation (figure 6G–H).

### KO colons show increased lymphoid foci frequency and altered spatial patterns of immune-associated gene expression

We next asked whether the epithelial changes were accompanied by altered lymphoid tissue organization. Connected spots with a lymphoid gene signature defined individual foci. Using reference profiles and B-cell and follicular dendritic cell markers in neighboring spots [13, 54], we distinguished immature isolated lymphoid follicles (ILFs) from mature lymphoid follicles, including mature ILFs and colonic patches (figure 7A–B, online supplemental figure S13A–B). Lymphoid foci were more frequent in KO than in WT colons (figure 7C) and were smaller on average (online supplemental figure S13C).

**Figure 7.**
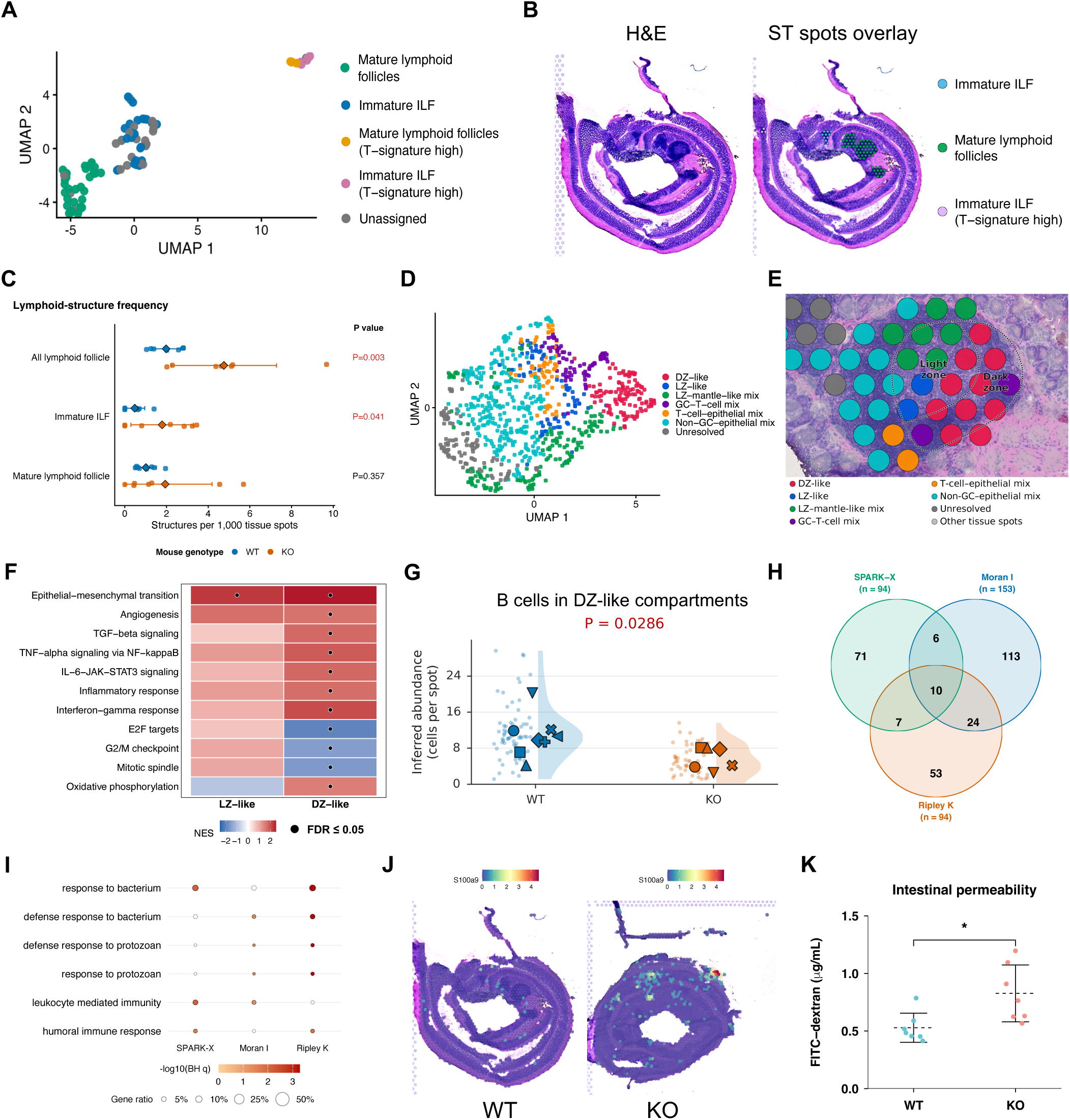
Epithelial PTBP1 deletion is associated with altered colonic lymphoid organization and spatial gene-expression patterns in surrounding tissue. (A) UMAP of lymphoid foci based on standardized marker-expression and spatial-organization features. Each point represents one focus, colored by annotation. Mature lymphoid follicles comprise mature isolated lymphoid follicles (ILFs) and colonic patches. (B) Representative H&E section and corresponding lymphoid-focus annotations. (C) Lymphoid-structure frequencies per 1,000 tissue spots. Points represent mice (WT, n=8; KO, n=7); diamonds and bars indicate mean ± SD. Genotypes were compared using exhaustive two-sided permutation tests. T-signature-high variants were pooled with their parent categories. (D) UMAP of lymphoid spots based on four lymphoid program scores, colored by annotated compartment. (E) Representative compartment annotations overlaid on H&E, with dark-zone (DZ) and light-zone (LZ) boundaries indicated. (F) Selected Hallmark GSEA results for KO versus WT within LZ-like (5 WT/7 KO) and DZ-like (8 WT/6 KO) compartments, following mouse-level pseudobulk Wilcoxon comparisons and exclusion of classifier genes. Color indicates normalized enrichment score (NES); positive and negative values indicate enrichment in KO and WT, respectively. Black dots denote FDR≤0.05. (G) Cell2location-inferred B-cell abundance within DZ-like compartments, expressed as cells per spot. Small dots and half-violins show individual spots and pooled spot distributions; large symbols represent mice (WT, n=8; KO, n=6), with spots averaged within each focus and foci weighted equally within each mouse. Exhaustive two-sided mouse-label permutation test, p=0.0286. (H) Overlap of genes showing genotype differences in spatial-pattern detection frequency within the first three layers of adjacent spots outside lymphoid structures. Spatial patterns were detected per mouse using SPARK-X, Moran’s I, or mark-weighted Ripley’s K (BH q<0.05); method-specific gene lists used two-sided Fisher’s exact p<0.05. (I) GO biological-process overrepresentation of the gene lists in H. Dot size indicates the proportion of mapped selected genes associated with each term; color indicates −log₁₀(BH q), and hollow dots indicate q≥0.05. (J) Representative *S100a9* expression maps overlaid on WT and KO H&E sections. (K) Intestinal permeability assessed by plasma concentrations of fluorescein isothiocyanate–conjugated dextran (FITC–dextran; 4 kDa) 4 h after oral gavage in WT and KO mice. Each dot represents one mouse (n=7 per genotype); dashed lines indicate means and whiskers indicate SD. Genotypes were compared using a two-sided unpaired Welch’s *t*-test. *p<0.05.

Subclustering lymphoid spots identified tissue subregions consistent with previous characterizations [55] (figures 7D–E, online supplemental figure S13D). Differential expression analysis followed by GSEA revealed negative enrichment of cell-cycle programs and positive enrichment of inflammatory programs in KO dark-zone-like compartments (figure 7F; online supplemental figure S15). Cell2location analysis inferred lower B-cell abundance within KO dark-zone-like compartments (figure 7G). Given the role of the dark zone in germinal-center B-cell proliferation [56, 57], these findings suggest a weaker proliferative B-cell response in KO follicles, perhaps reflecting altered antigen presentation.

In the tissue surrounding lymphoid structures, three complementary spatially resolved statistics—SPARK-X, Moran’s *I*, and Ripley’s *K*—identified 47 genes for which at least two methods showed genotype differences in spatial expression (figure 7H; online supplemental figure S16). GO analysis of the method-specific gene lists highlighted antimicrobial and immune-defense processes (figure 7I). Spatial patterns of *S100a9* expression around lymphoid foci were consistently detected in KO mice but not in WT mice (figure 7J). Plasma FITC–dextran concentrations 4 h after oral administration were higher in KO than in WT mice, indicating increased intestinal permeability (figure 7K).

## DISCUSSION

Earlier work showed that mice with constitutive epithelial PTBP1 deletion develop spontaneous colitis with crypt elongation and goblet-cell depletion [24]. Both features are seen in regenerating crypts during recovery from DSS-induced colitis [58] and in chronic T-cell transfer colitis [59].

However, goblet cell loss is not a consistent feature of experimental colitis, as elongated crypts in *Il10*-deficient mice with chronic colitis can retain numerous small goblet cells [60]. In this study, we extended our earlier qualitative observations by quantifying the histological changes in the colonic mucosa of *Ptbp1* knockout mice. We found that crypts were also wider, as in Winnie mice with spontaneous colitis [61], and less densely packed, as in colonic biopsies from patients with active ulcerative colitis [62, 63]. The morphological consistencies examined in this study help us consider the contributions of inflammation and the genetic model to these phenotypes, furthering our understanding of PTBP1 in a disease context.

PTBP1 is highly expressed in the normal human colonic epithelium [64, 65]. In patients with colorectal cancer, PTBP1 expression was associated with shorter disease-free survival after curative surgery [21]. Mechanistically, PTBP1 interacts with long non-coding RNA (lncRNA) and regulates mRNA splicing involved in cell proliferation, Wnt/β-catenin signaling, and energy metabolism [66–69]. In our study, genes with altered splice-junction usage in KO IECs were likewise enriched for cell-cycle regulation and energy metabolism. Spatial profiling showed increased expression of mitotic cell-cycle genes in the distal crypt base.

In colorectal cancer cells, PTBP1 regulates N-cadherin and other cell adhesion molecules through ATG10 [70]. In glioma-associated endothelial cells, PTBP1 bound occludin mRNA and promoted expression of this tight-junction protein [71]. Our earlier work implicates PTBP1 in regulating colonic tight-junction integrity [24]. This role is consistent with changes in transcription factor regulation associated with epithelial-mesenchymal transition observed from our analysis. The increased intestinal permeability we observed may also help to explain the bacterial infiltration in this model [24] and the higher frequency of ILFs in KO colons.

Alongside the barrier impairment, we observed reduced expression of interferon (IFN)-responsive and antimicrobial programs in KO IECs. Previous work has linked PTBP1 to IFN induction in an epithelial-like cell line [72] and shown that PTBP1 can directly regulate antimicrobial gene expression by binding and stabilizing *NOS2* mRNA in human colon carcinoma cells [73]. While microbial-response pathways displayed changes in expression and regulatory enrichment in the KO IECs, we detected no significant change in splice-junction usage among genes in these pathways. This reveals a limitation of our approach in identifying the full range of post-transcriptional regulatory consequences of PTBP1 KO, including changes in mRNA stability.

In the KO colon, functional defects were accompanied by changes in epithelial organization. Within crypts, the progenitor cell signature extended farther toward the luminal surface in KO mice. WNT signaling was altered in KO crypts, as suggested by increased inferred activity of the TCF7L1 and SOX9 transcription factors [74, 75]. We observed weaker segregation of mature colonocyte states along the proximal–distal axis in KO mice. HOX factors, which establish regional identity in the developing gut [76, 77], were dysregulated in KO IECs, consistent with altered regional patterning. Distal enrichment of oxidative phosphorylation and mitochondrial translation genes—consistent with higher basal oxygen consumption in isolated distal versus proximal mouse colonic crypts [78]—was weaker in KO than in WT mice. PTBP1 is known to influence these processes by directly binding the mRNA encoding the mitochondrial enzyme serine hydroxymethyltransferase 2 (SHMT2) in human glioma and colorectal cancer cells [79, 80].

## ACKNOWLEDGEMENTS

We thank the Division of Nutritional Sciences and members of the Yuan-Xiang Pan and Hong Chen laboratories at the University of Illinois Urbana-Champaign for providing research resources and support. At the Roy J. Carver Biotechnology Center, we thank the Cytometry and Microscopy to Omics (CMtO) Facility for processing the Visium samples and the DNA Services Laboratory for library preparation and sequencing. We also thank Dr. Wenyan Mei for providing the floxed *Ptbp1* and Villin-Cre mouse lines used to generate the epithelial knockout model. Figure 1A, portions of figures 2B and 2H, figures 4A and 5A, and online supplemental figures S1 and S7B were created using BioRender.

## CONTRIBUTORS

RZ and MR designed the study. RZ performed experiments and computational analyses, interpreted the data, prepared the figures, and drafted the manuscript. SL, GBX, LJ, and AL contributed experimental data. TW performed quantitative histological analyses. SL, GBX, and AACP contributed to mouse care. GBX and HC contributed to spatial transcriptomics sample preparation, and RZ, GBX, and HC coordinated with the core facility. HC and YXP provided data and research resources, obtained funding, and advised on the study. WM provided expertise on the mouse model, contributed to the intellectual development and writing of the manuscript, and supervised manuscript preparation. MR supervised the study and provided scientific guidance. All authors except YXP (deceased) critically reviewed and approved the final manuscript. MR is the guarantor. ChatGPT (OpenAI) was used to generate the schematic illustration in figure 2E to explain the construction of the proximal–distal and crypt-depth indices. The authors take responsibility for the scientific accuracy of the illustration.

## DATA AVAILABILITY STATEMENT

The spatial transcriptomics data generated in this study have been deposited in the NCBI Gene Expression Omnibus (GEO) under accession number GSE352550 (BioProject PRJNA1552152). The previously published single-cell RNA-sequencing data reanalyzed in this study are available through NCBI BioProject PRJNA1027348. Custom analysis scripts will be made publicly available on GitHub (https://github.com/Jackzzzzzzzzzzzz/PTBP1-colon-analysis) upon acceptance of the manuscript. Code will be provided to editors and reviewers on request during peer review.

