## Supplementary Figures S1-S16 for "Loss of the RNA-binding protein PTBP1 in intestinal epithelial cells disrupts spatial organization of the mouse colonic mucosa"

### Supplementary Figure S1

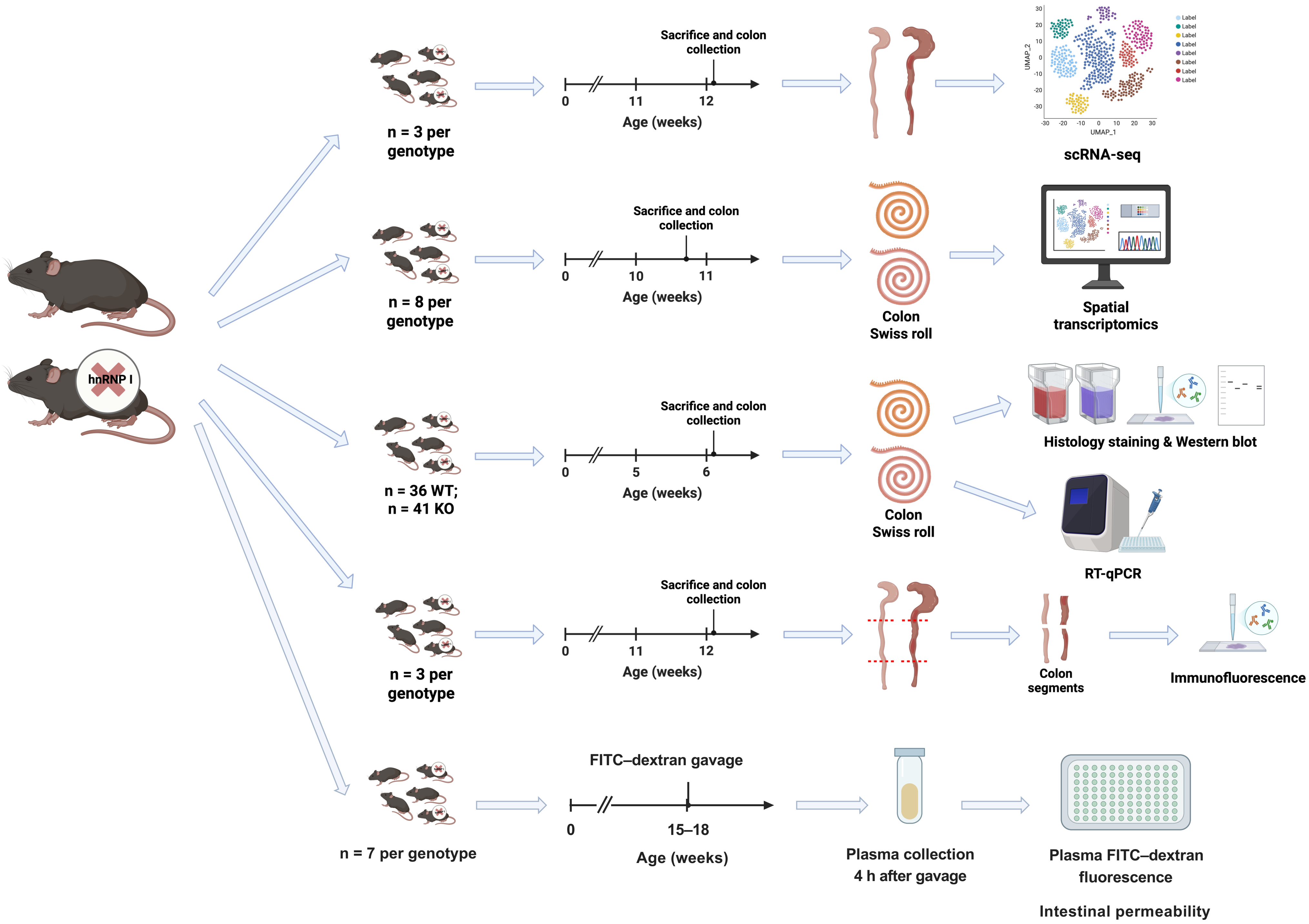


**Supplementary Figure S1. Experimental cohorts and study workflow.**
Overview of the experimental cohorts comparing wild-type (WT) mice with mice lacking hnRNP I in intestinal epithelial cells (KO). Separate cohorts contributed to single-cell RNA sequencing (scRNA-seq), spatial transcriptomics of colonic Swiss rolls, histological and biochemical measurements, immunofluorescence of colonic segments, and intestinal permeability measurements. The schematic indicates sampling ages, cohort allocations, tissue preparation, and downstream assays. scRNA-seq included three mice per genotype. Spatial profiling initially included eight mice per genotype, with eight WT and seven KO libraries retained after quality control. The six-week cohort for histological and biochemical analyses comprised 36 WT and 41 KO mice. Colonic-segment immunofluorescence included three mice per genotype. The permeability cohort comprised seven WT and seven KO mice aged 15–18 weeks. Assay-specific sample sizes are reported for the corresponding experiments. FITC, fluorescein isothiocyanate; RT-qPCR, reverse-transcription quantitative PCR.

### Supplementary Figure S2

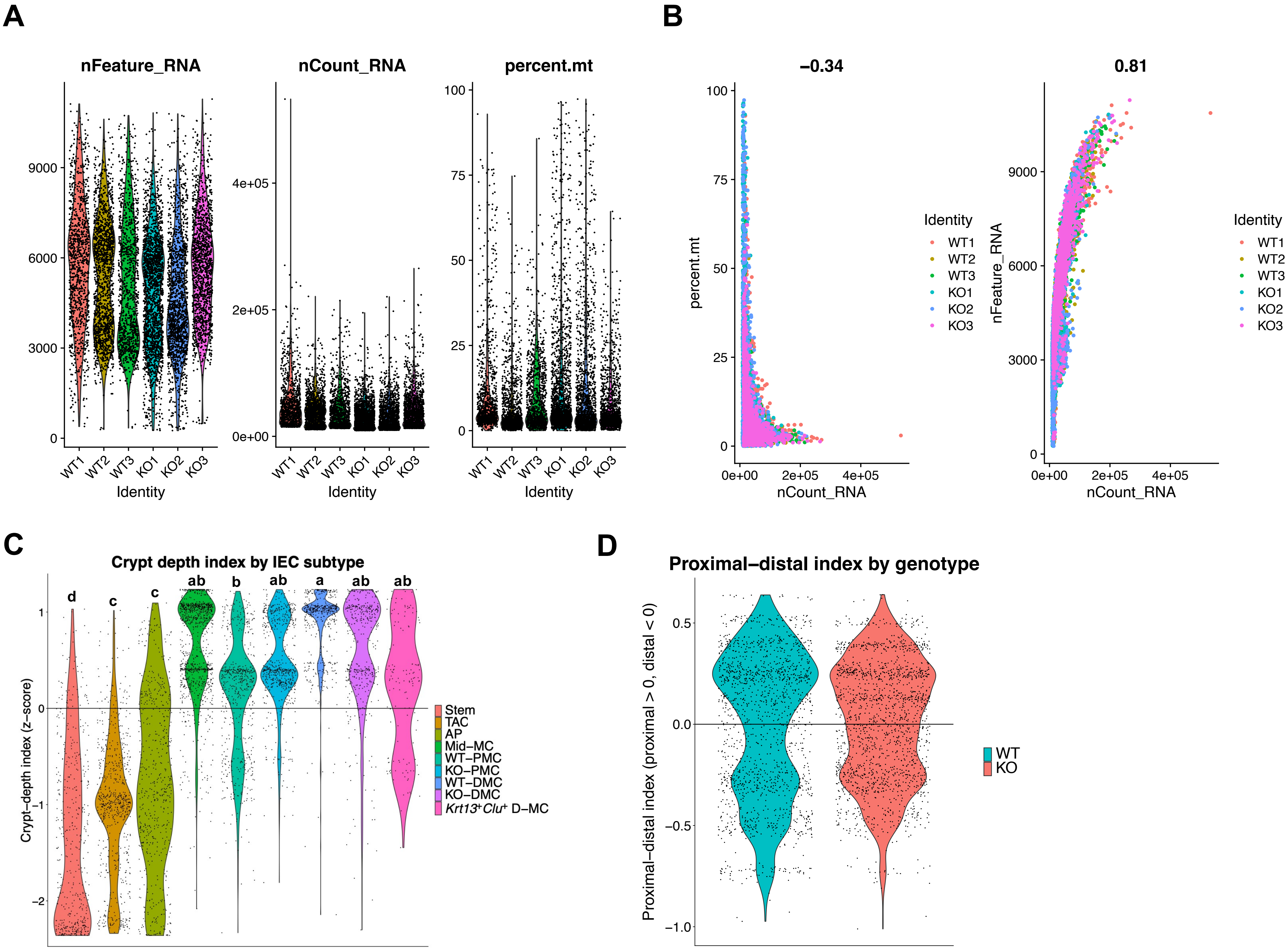



**Supplementary Figure S2. Single-cell quality control and epithelial identity indices.**

(A) Distributions of detected genes (nFeature_RNA), transcript counts (nCount_RNA), and mitochondrial transcript percentage (percent.mt) for the six scRNA-seq samples before quality-control filtering. (B) Relationships between transcript counts and mitochondrial percentage or detected genes, with cells colored by sample and correlation coefficients shown above. (C) Cell-level crypt-depth index distributions across absorptive-lineage epithelial subtypes. The centered, softmax-weighted index was z-standardized across pooled cells of the nine displayed subtypes for visualization. Zero denotes the pooled-cell mean; higher values indicate greater crypt-top-associated expression. Axis limits correspond to the 2nd and 98th percentiles. Letters summarize Tukey-adjusted pairwise comparisons from a linear mixed-effects model of sample–cell-type medians before final standardization (≥10 cells per bin; cell type as a fixed effect, sample as a random intercept; Satterthwaite degrees of freedom). Groups sharing a letter do not differ significantly. (D) Cell-level proximal–distal index distributions by genotype. Positive values indicate proximal identity and negative values distal identity. Dots represent cells. Data derive from three mice per genotype. Stem, stem cell; TAC, transit-amplifying cell; AP, absorptive progenitor; MC, mature colonocyte; WT, WT dominant; KO, KO dominant; P, proximal; D, distal.

### Supplementary Figure S3

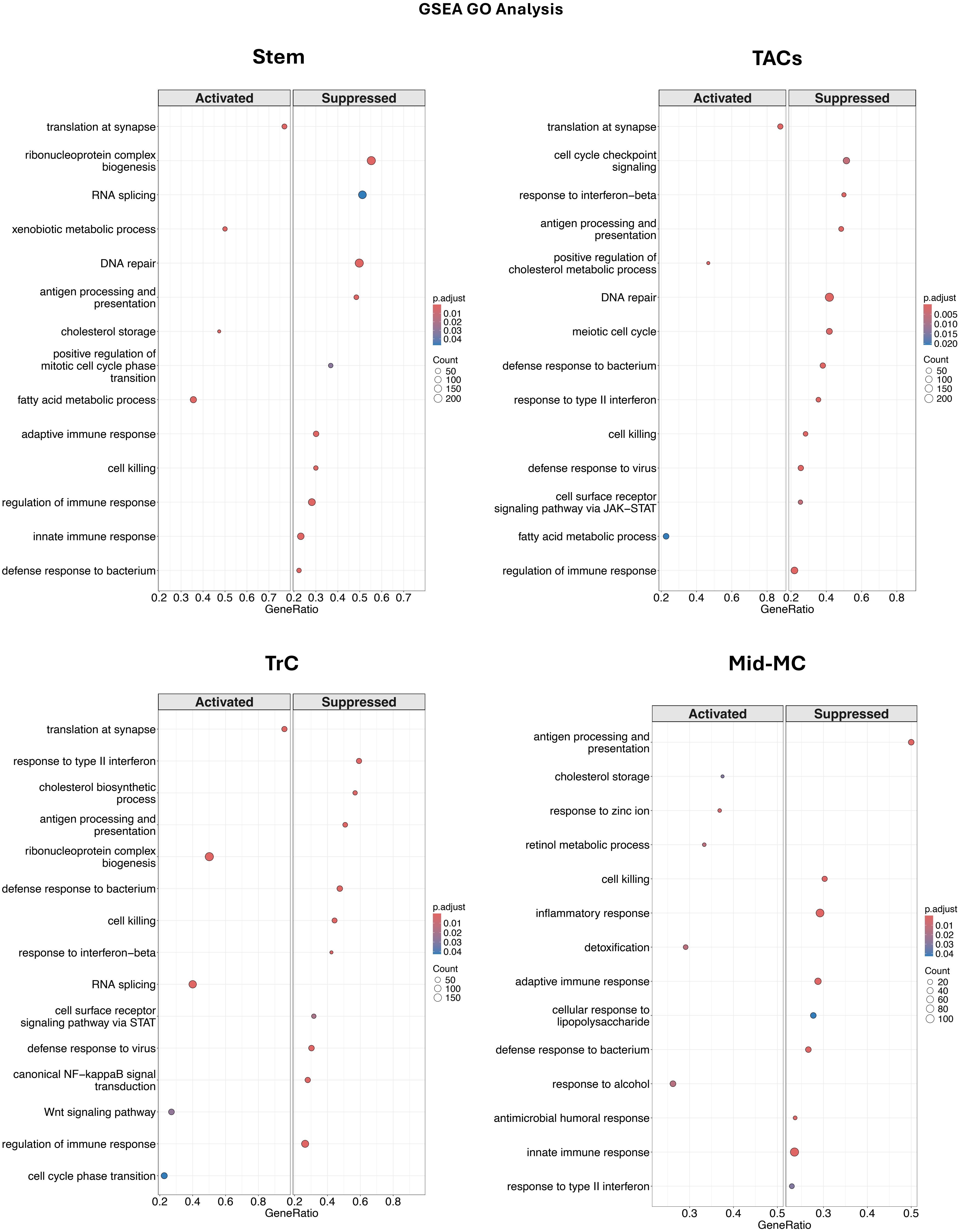



**Supplementary Figure S3. Gene ontology enrichment across epithelial states.**
Gene set enrichment analysis (GSEA) of Gene Ontology (GO) biological processes in stem cells, transit-amplifying cells (TACs), transitional colonocytes (TrC), and middle mature colonocytes (Mid-MC). Comparisons are KO versus WT within each population, with genes ranked by average $\log_2$ fold change. Activated and suppressed indicate positive and negative enrichment in KO, respectively. Horizontal position shows the gene ratio, dot size indicates gene count, and color indicates the adjusted p-value. Data derive from three mice per genotype.

### Supplementary Figure S3 (continued)

## P MC

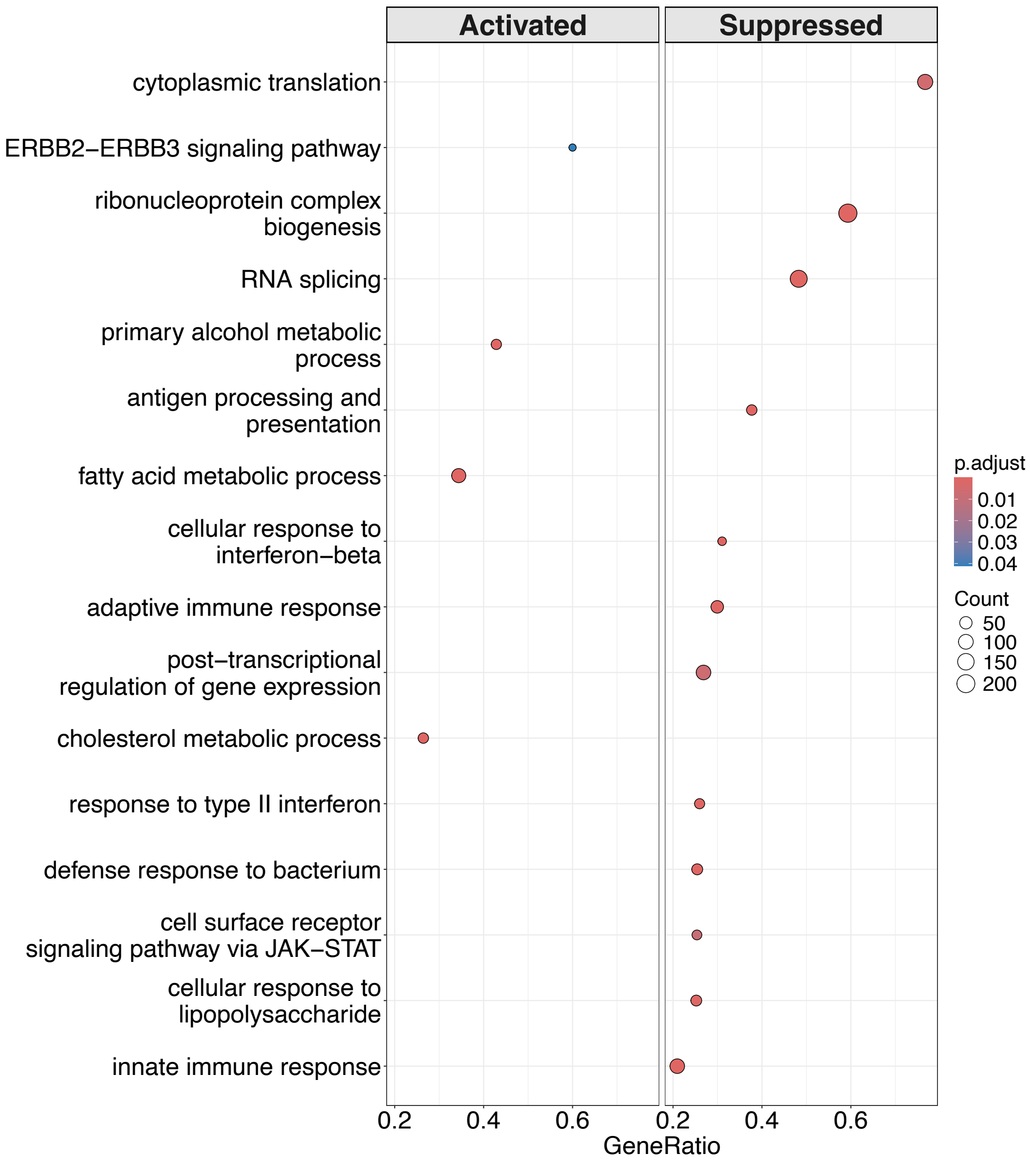


## D MC

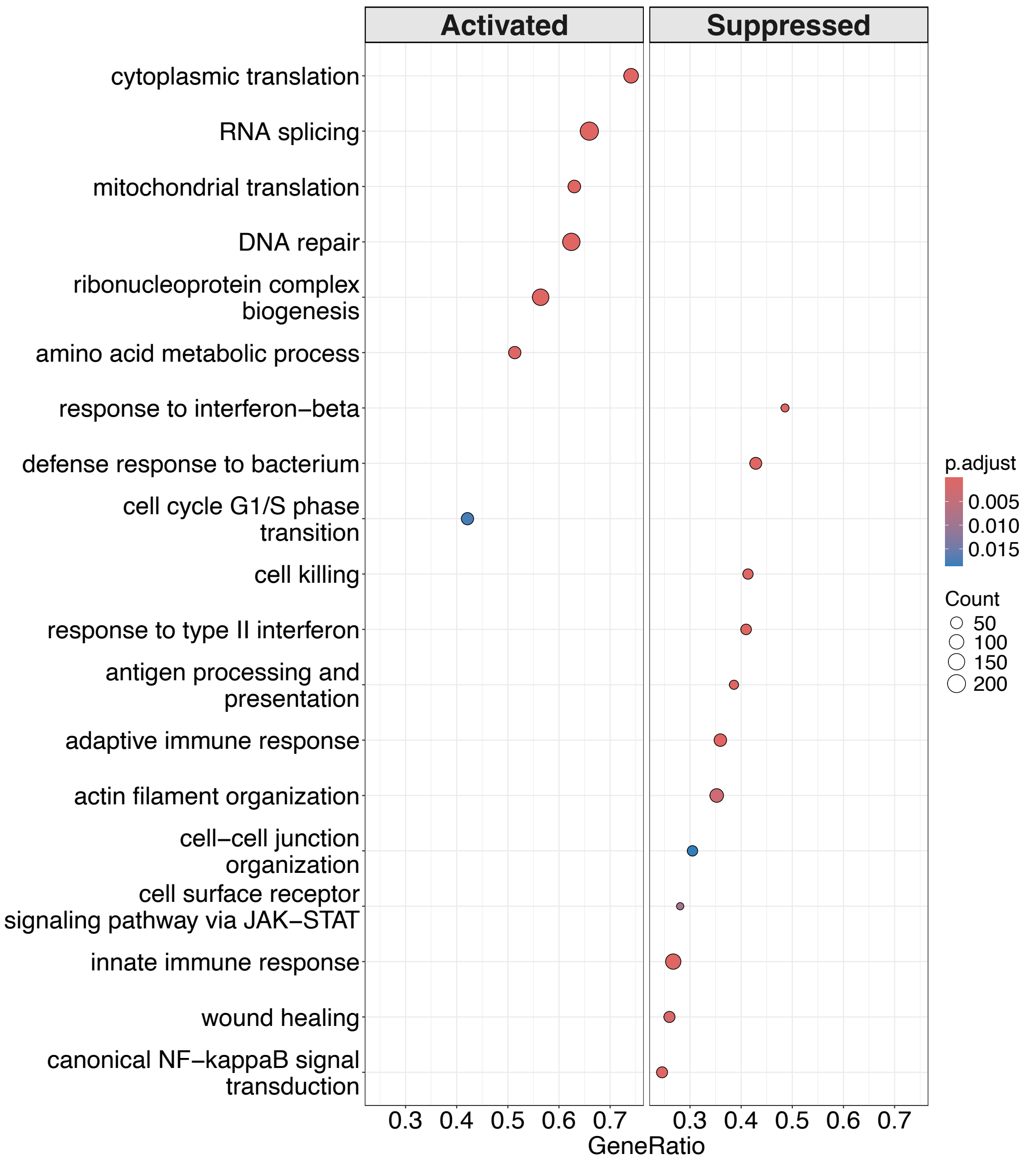


#### *Krt13*$^+$/*Clu*$^+$ D-MC vs. D-MC

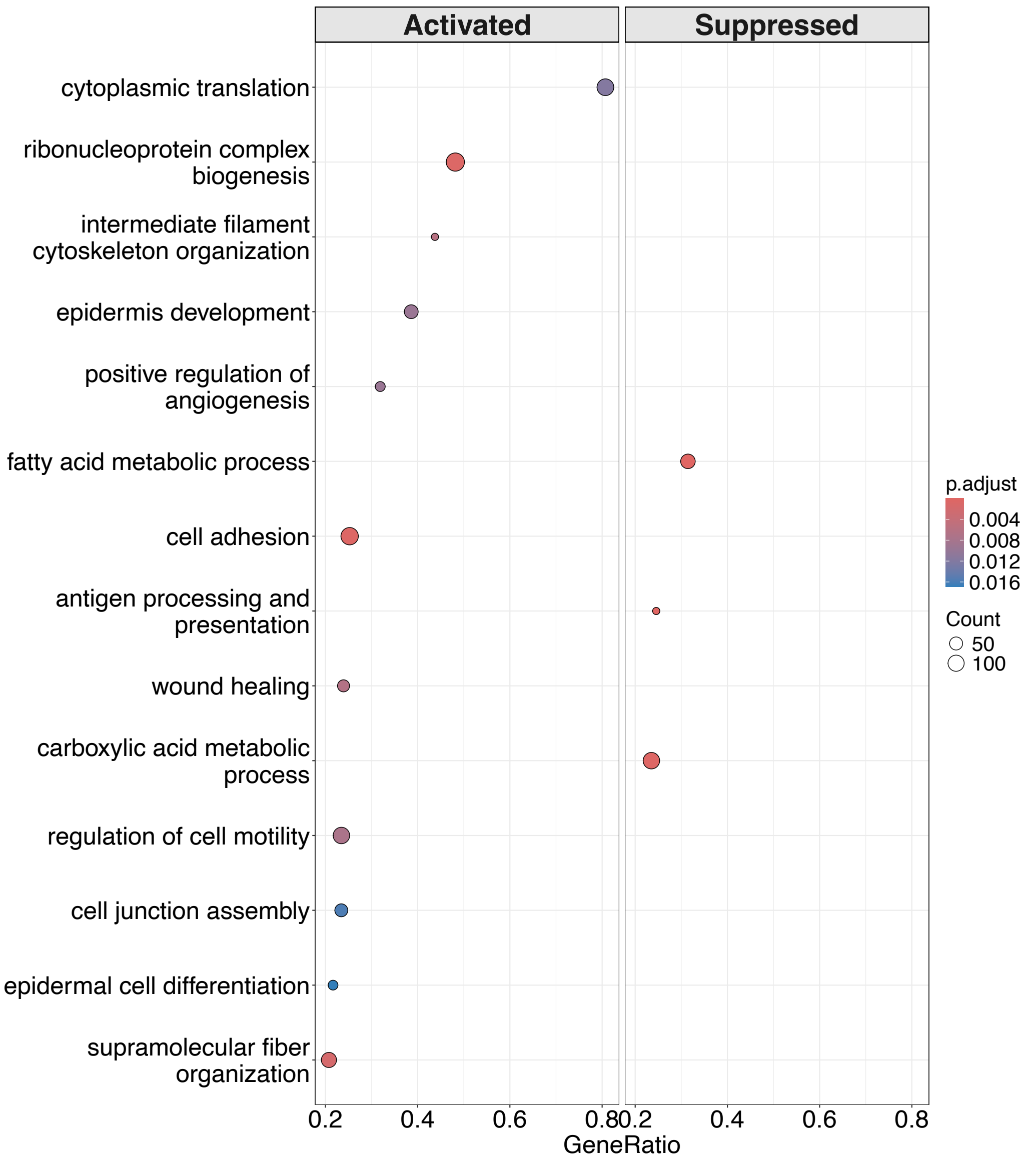


**Supplementary Figure S3 (continued). Gene ontology enrichment across epithelial states.**
Gene set enrichment analysis (GSEA) of Gene Ontology biological processes in proximal and distal mature colonocytes (P-MC and D-MC), comparing KO with WT. P-MC and D-MC combine their corresponding immune-competent and immune-quiescent states. The final comparison contrasts KO *Krt13*$^+$*Clu*$^+$ D-MC with WT D-MC. Genes were ranked by average $\log_2$ fold change. Activated and suppressed indicate positive and negative enrichment in KO, respectively. Horizontal position shows the gene ratio, dot size indicates gene count, and color indicates the adjusted p-value. Data derive from three mice per genotype.

### Supplementary Figure S4

**A**

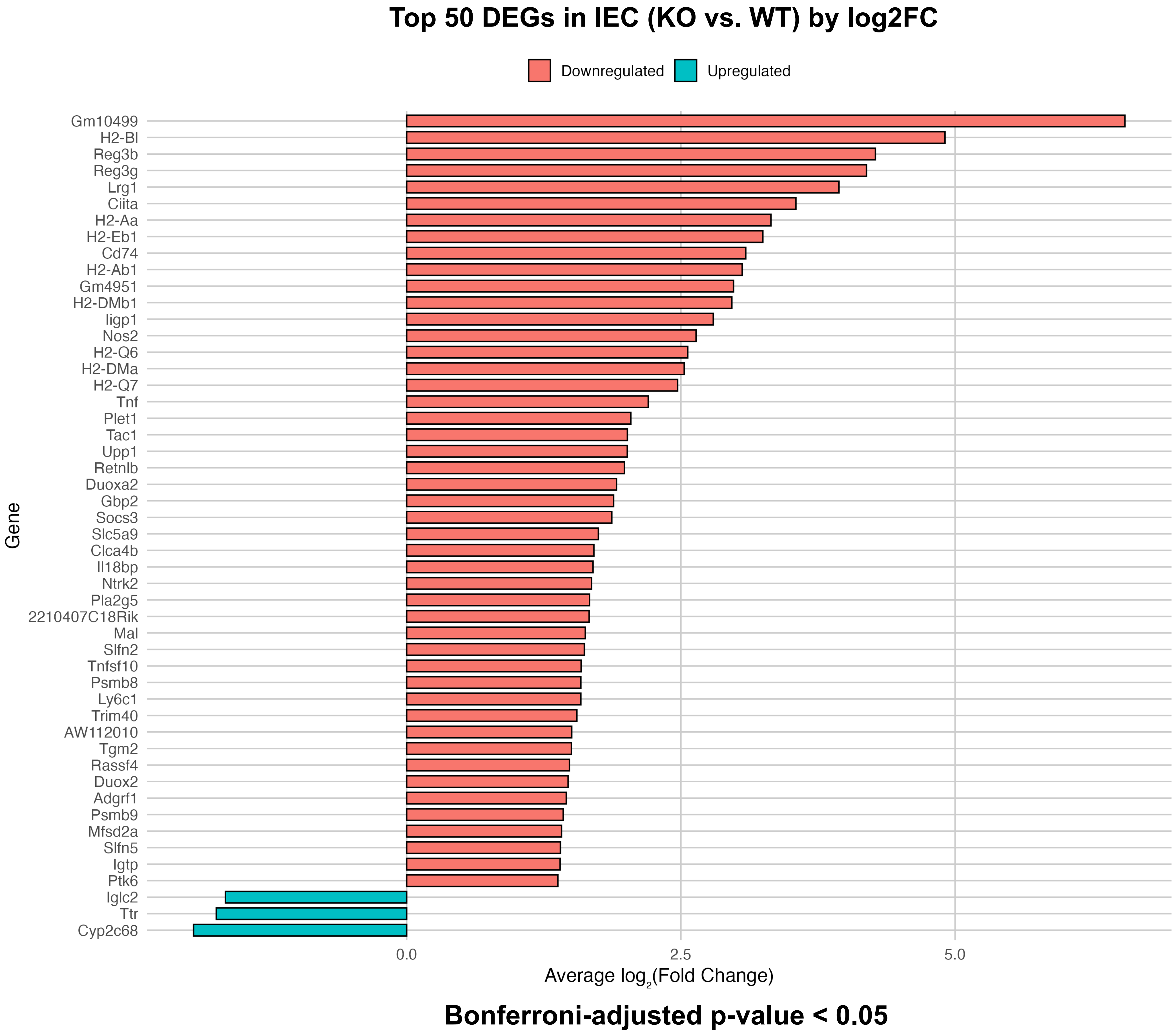


**Supplementary Figure S4. Epithelial differential expression and validation of REG3G depletion.**
(A) The 50 differentially expressed genes in pooled intestinal epithelial cells with the largest absolute $log_2$ fold changes, restricted to Bonferroni-adjusted $p<0.05$. Data derive from three mice per genotype. Fold-change signs are intentionally reversed relative to $log_2$(KO/WT) for display, with downregulated genes placed at the top. Positive bars (salmon) indicate lower expression in KO, and negative bars (turquoise) indicate higher expression in KO.

**B**

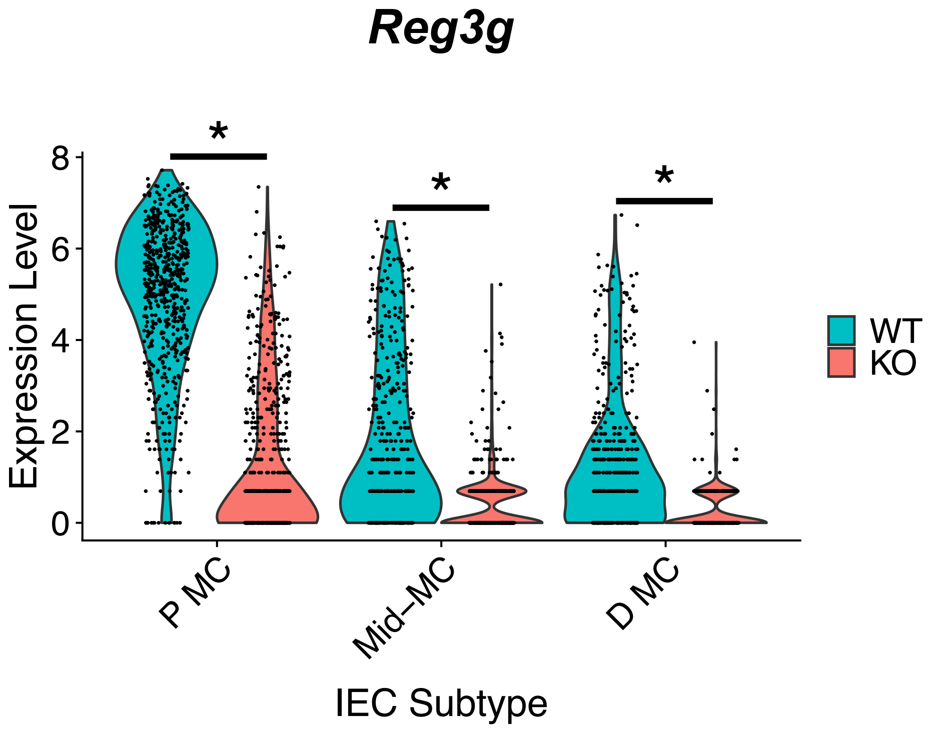


**C**

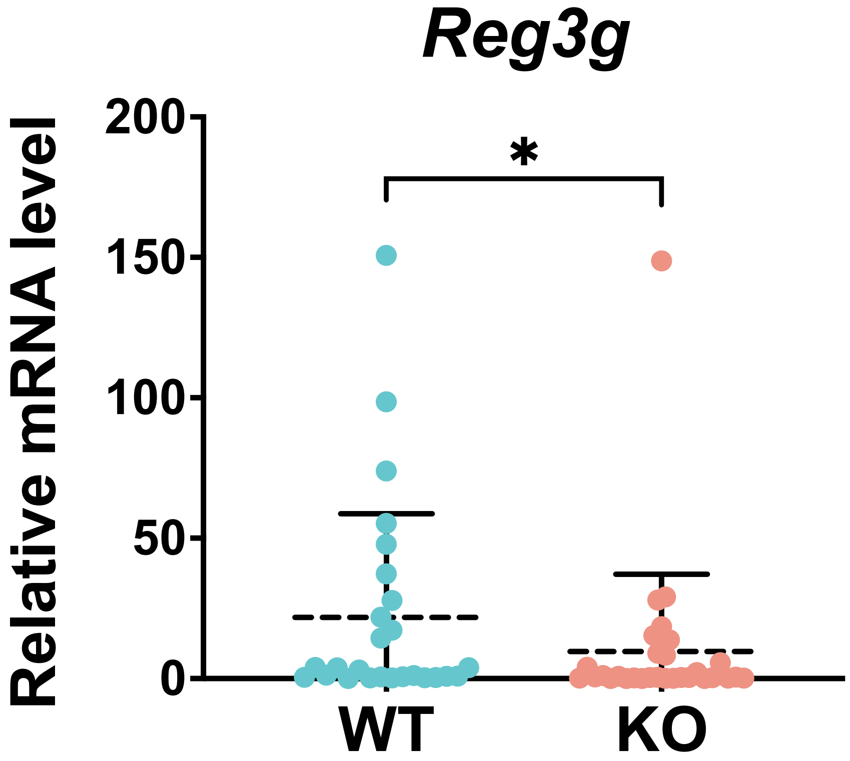


**D**

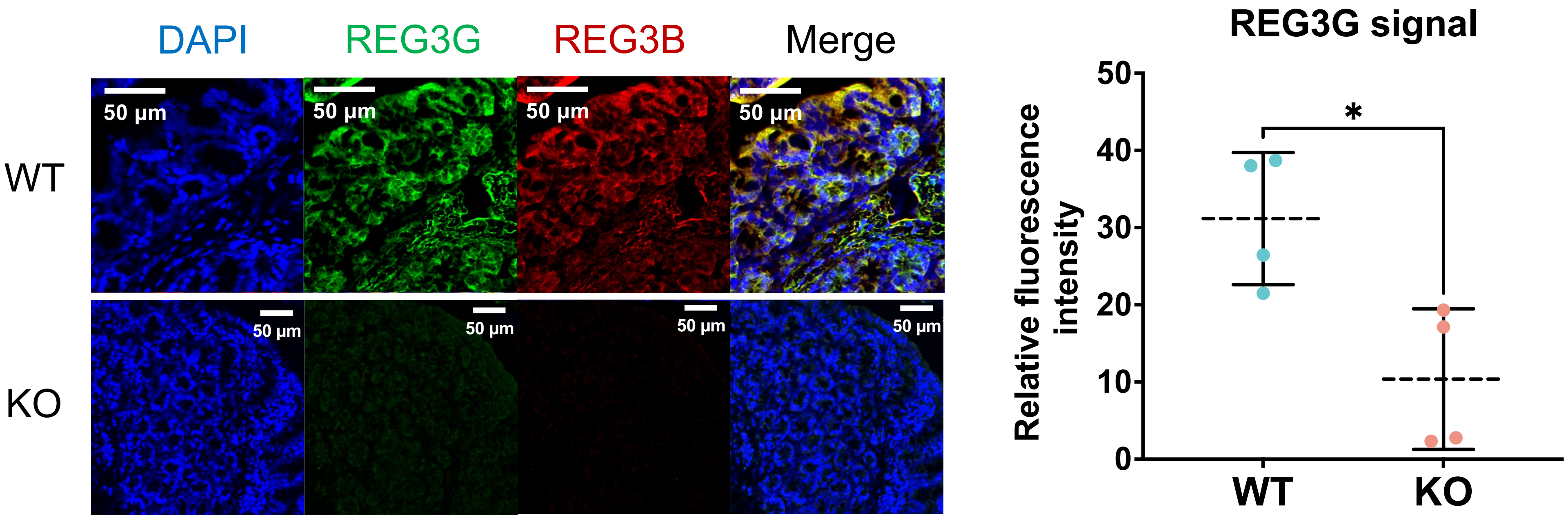


**Supplementary Figure S4 (continued). Epithelial differential expression and validation of REG3G depletion.**
(B) Cell-level *Reg3g* expression in proximal, middle, and distal mature colonocytes from three mice per genotype. Asterisks indicate Bonferroni-adjusted $p<0.05$. (C) Colonic *Reg3g* mRNA quantified by RT-qPCR and normalized to the geometric mean of *Rpl7a*, *Actb,* and *Tbp* (WT, n=26; KO, n=30). (D) Representative REG3G (green) and REG3B (red) immunofluorescence with DAPI-labeled nuclei (blue), and REG3G fluorescence normalized to DAPI-positive nuclear area (four mice per genotype). Points in C and D represent mice, dashed lines indicate means, and error bars show SD. Two-sided Mann–Whitney U tests were used in C and D. *$p<0.05$ in C and D. Scale bars, 50 µm.

### Supplementary Figure S5

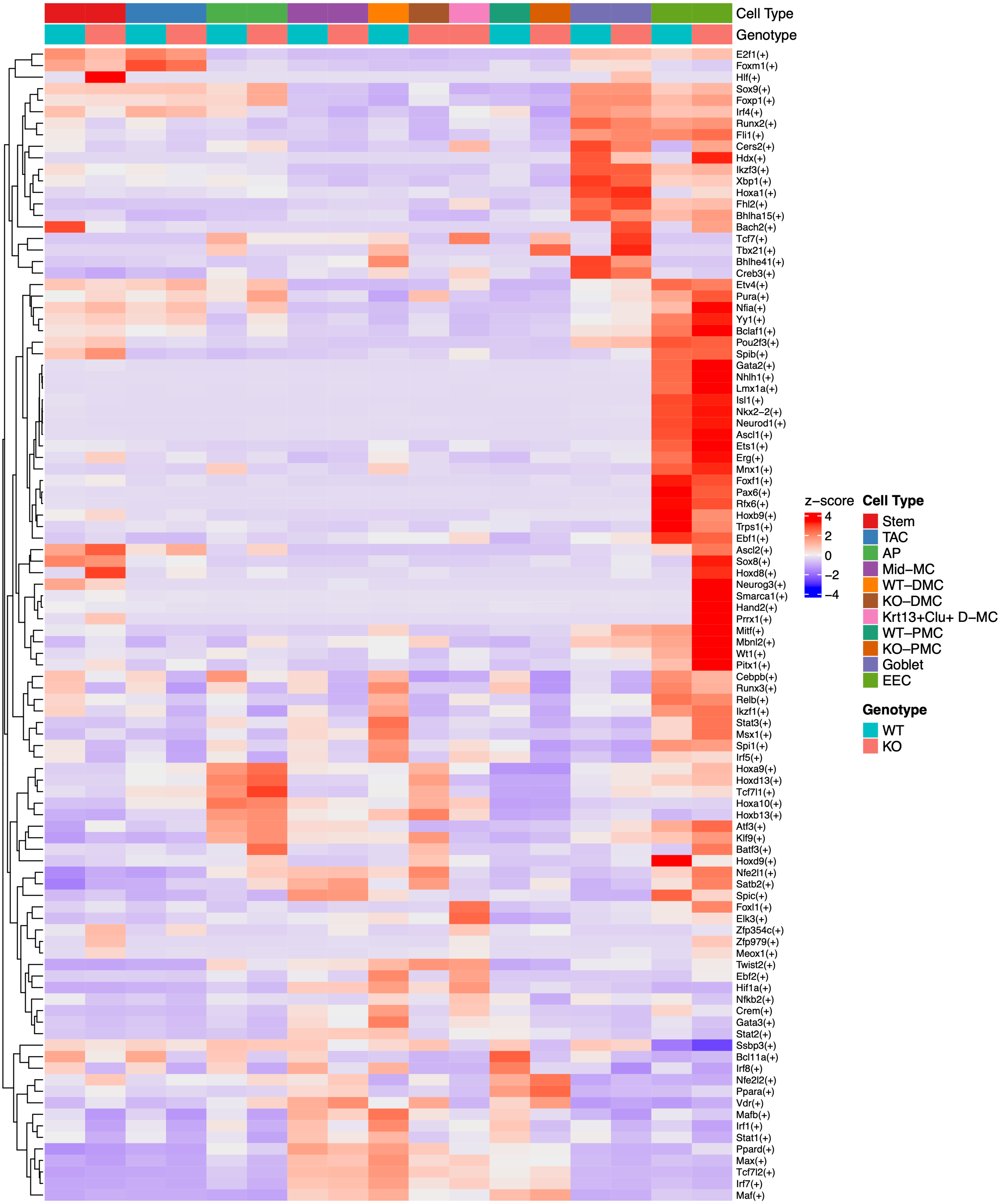


**Supplementary Figure S5. Regulon activity across epithelial subtypes and genotypes.**
Heatmap of pySCENIC-inferred transcription-factor regulon activity in intestinal epithelial cells. Regulon area-under-the-curve (AUC) scores were averaged within each displayed epithelial subtype–genotype group and standardized across groups for each regulon. Rows represent regulons and columns represent subtype–genotype groups. Red and blue indicate higher and lower relative activity, respectively. The dendrogram groups regulons by similarity of their activity patterns. Annotation bars identify epithelial subtype and genotype. Data derive from scRNA-seq profiles of three WT and three KO mice. Stem, stem cell; TAC, transit-amplifying cell; AP, absorptive progenitor; MC, mature colonocyte; WT, WT dominant; KO, KO dominant; P, proximal; D, distal.

### Supplementary Figure S6

**pSTAT3**

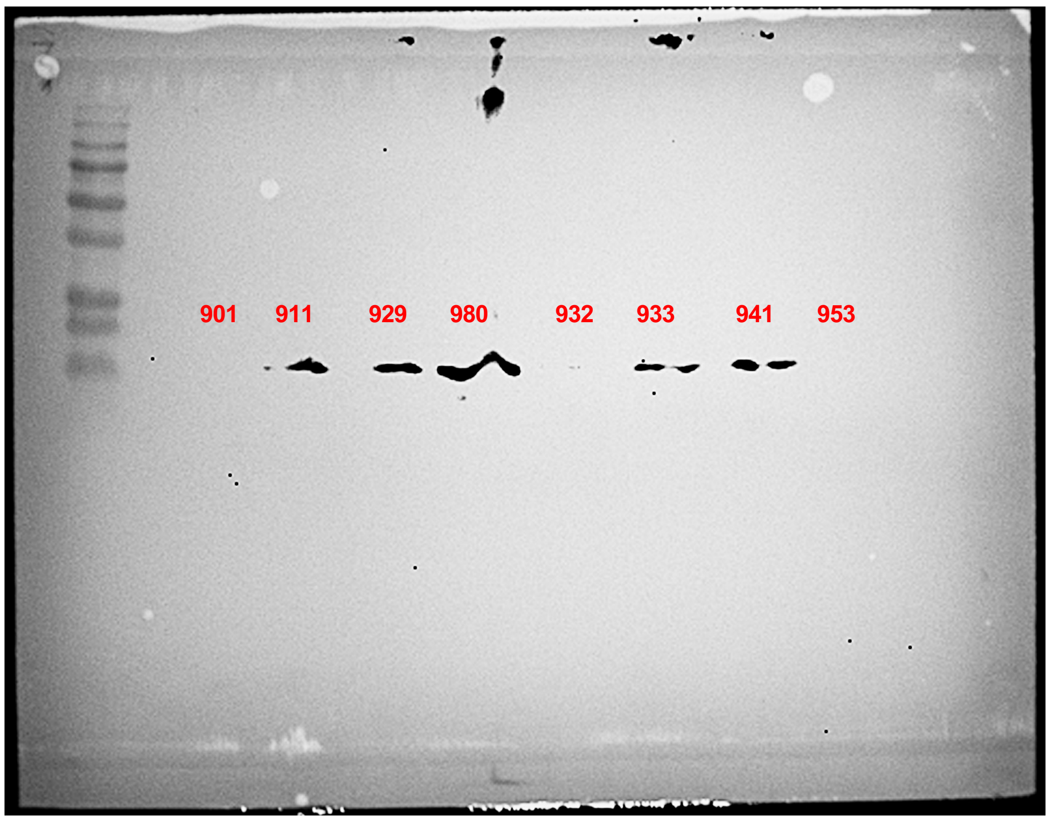


**β-Actin (Loading control for pSTAT3)**

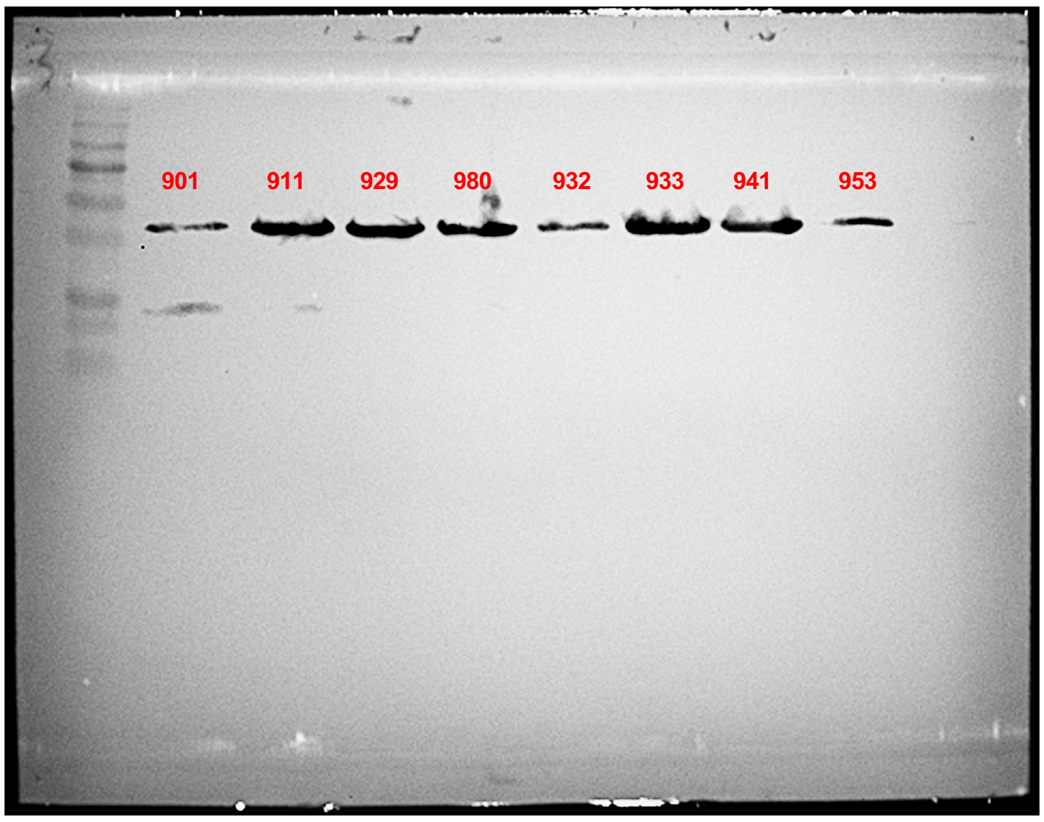


**Total STAT3**

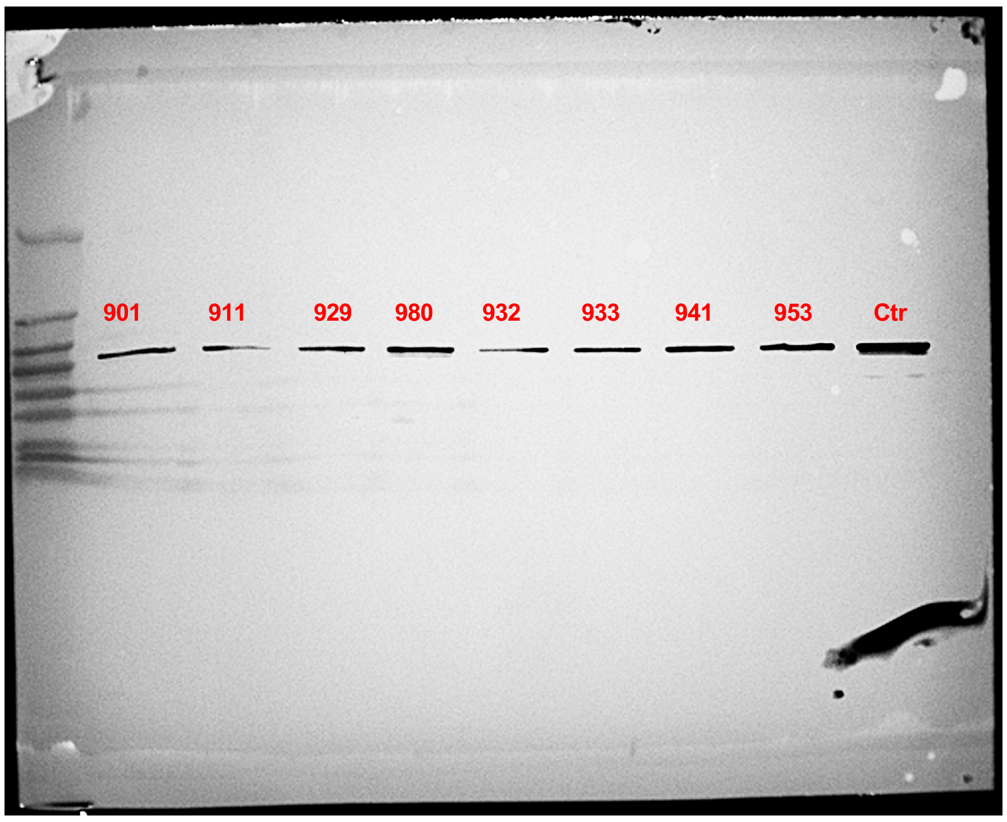


**β-Actin (Loading control for Total STAT3)**

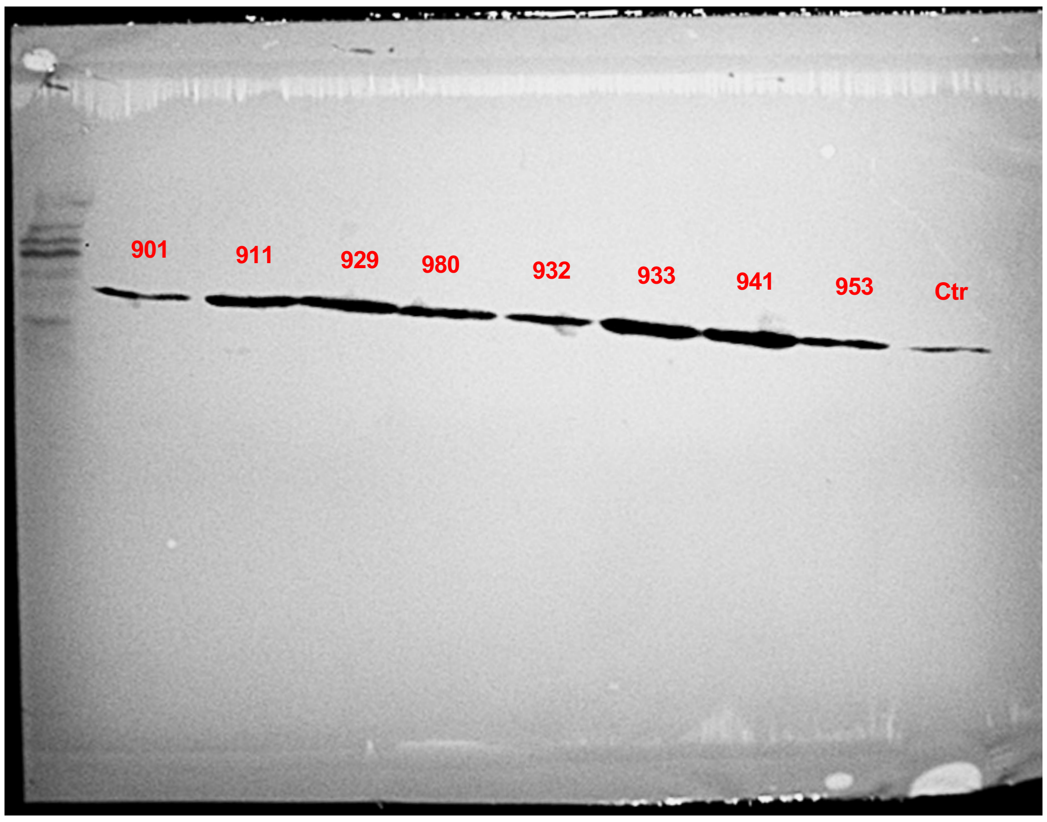


**Supplementary Figure S6. Source immunoblots for STAT3 phosphorylation analysis.**
Immunoblot images for phosphorylated STAT3 (pSTAT3 Tyr705), total STAT3, and their respective β-actin loading controls in whole-colon lysates. The experiment included four WT and four KO mice. Sample identifiers are shown alongside the lanes. WT samples were 901, 911, 929, and 980; KO samples were 932, 933, 941, and 953. pSTAT3 and total STAT3 signals were each normalized to the corresponding β-actin signal before calculation of the pSTAT3/STAT3 ratio shown in figure 3. The loading controls shown on the right correspond to the target blots shown on the left. Ctr denotes the positive control.

### Supplementary Figure S7

**A**

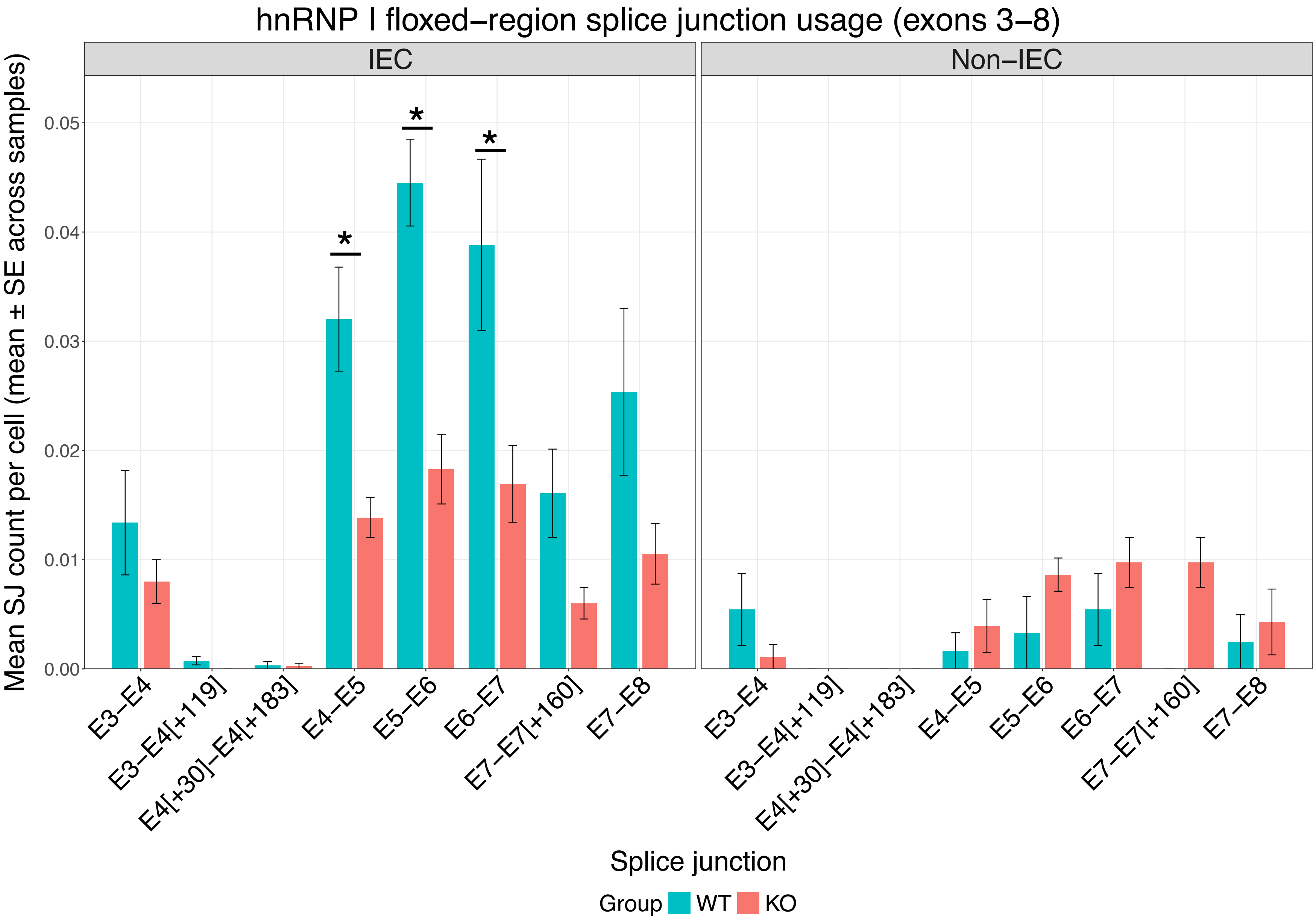


**B**

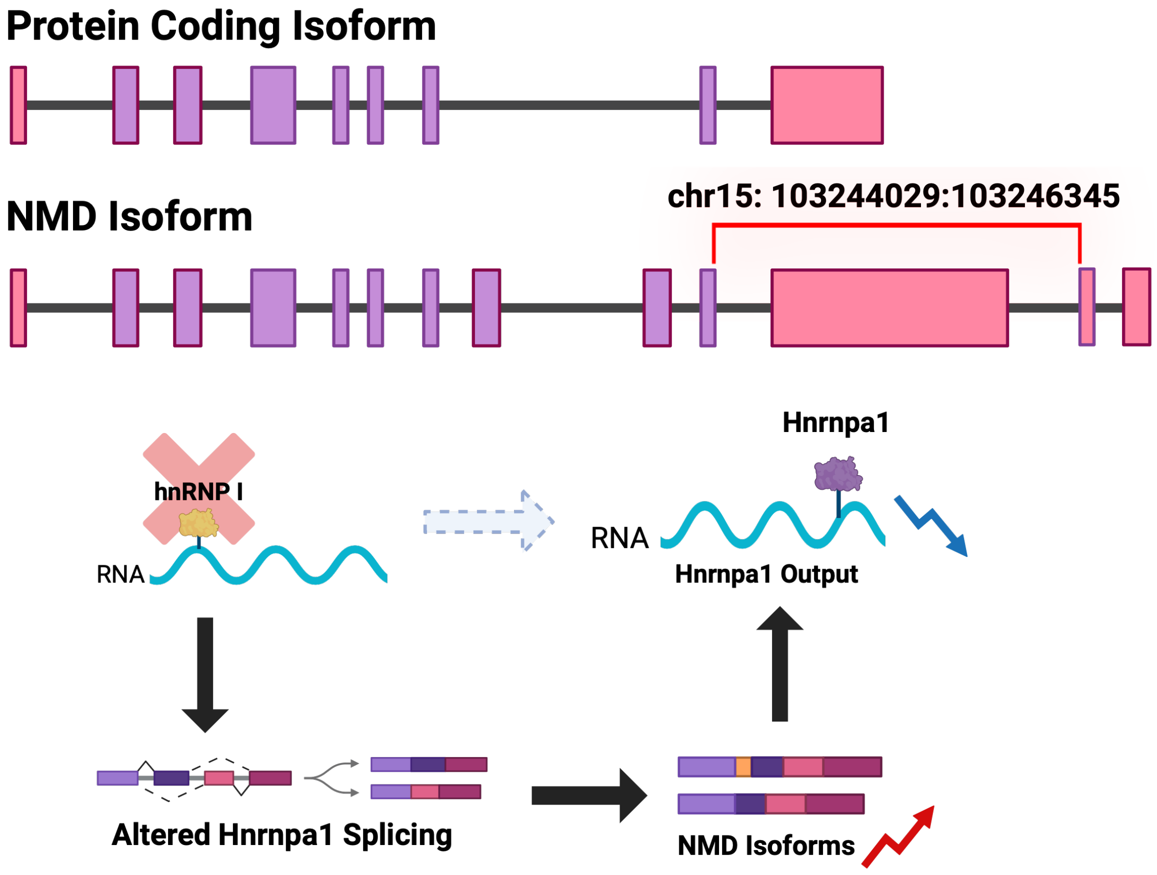


**Supplementary Figure S7. *Ptbp1* floxed-region junction usage and *Hnrnpa1* splicing.**
(A) Mean counts per cell for individual *Ptbp1* splice junctions overlapping the floxed exon 3–8 interval (mm10, chr10:79,858,752–79,860,194), shown separately for intestinal epithelial cells (IECs) and non-IECs. Bars show mean ± SEM across three mice per genotype. One-sided Welch’s t-tests assessed lower junction counts in KO than in WT. *$p<0.05$. (B) Protein-coding and nonsense-mediated decay (NMD)-associated Hnrnpa1 transcript models, with the junction chr15:103244029–103246345 indicated, and a schematic of the proposed relationship between hnRNP I loss, altered Hnrnpa1 splicing, and NMD-associated transcript production. The depicted reduction in hnRNP A1 output is hypothetical; the junction data do not establish increased RNA decay or reduced protein abundance. WT, turquoise; KO, salmon.

### Supplementary Figure S7 (continued)

## C

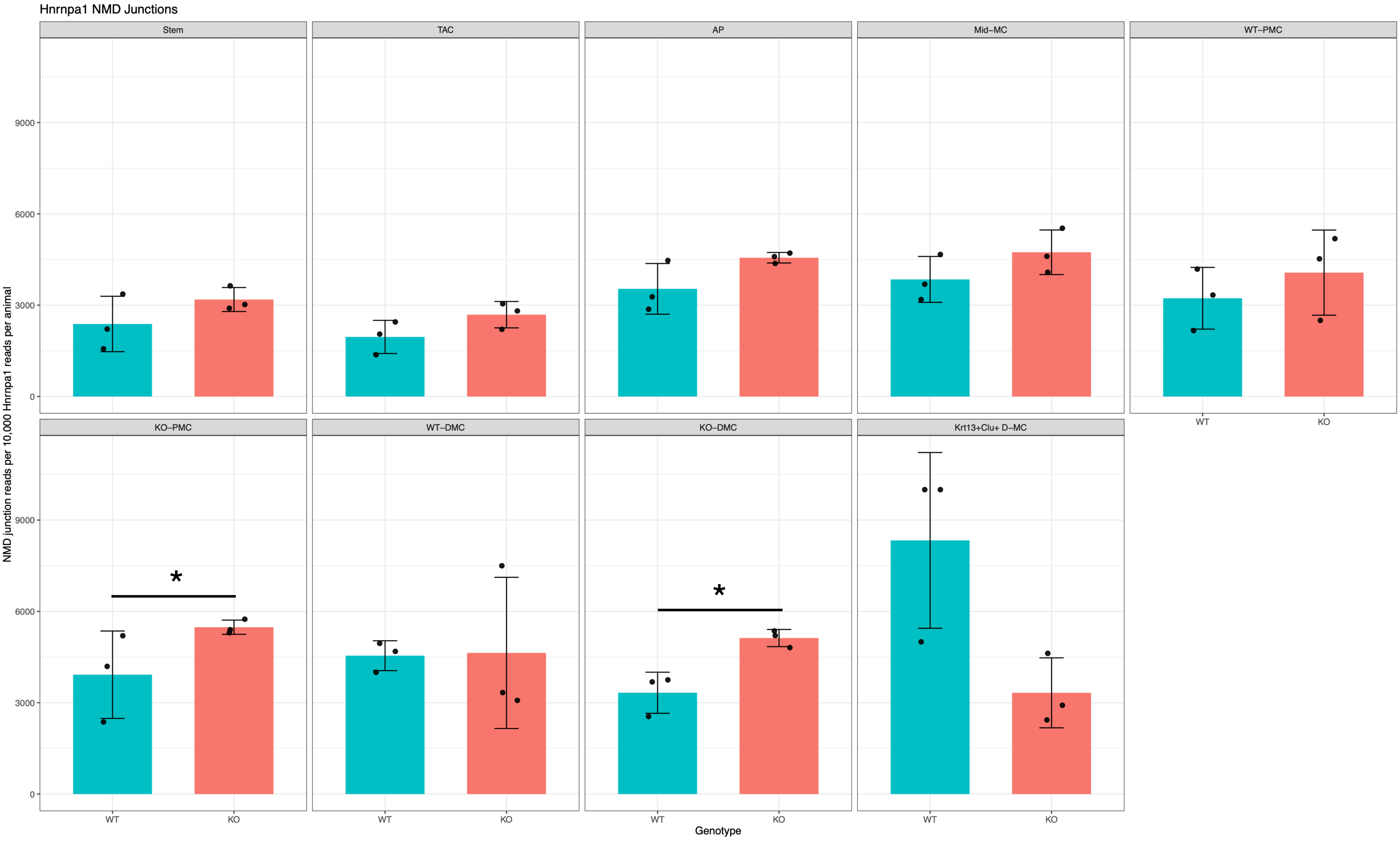


**Supplementary Figure S7 (continued). *Ptbp1* floxed-region junction usage and *Hnrnpa1* splicing.**
(C) Mouse-level *Hnrnpa1*-normalized counts of two nonsense-mediated decay (NMD)-associated junctions, scaled by 10,000 with +1 pseudocounts (online supplemental methods). WT and KO were compared within each epithelial state, including $Krt13^{+}Clu^{+}$ D-MC. Points represent individual mice (n=3 per genotype), and bars show mean ± SD. WT, turquoise; KO, salmon. One-sided Wilcoxon rank-sum tests assessed whether values were higher in KO than in WT. *$p<0.05$.

### Supplementary Figure S8

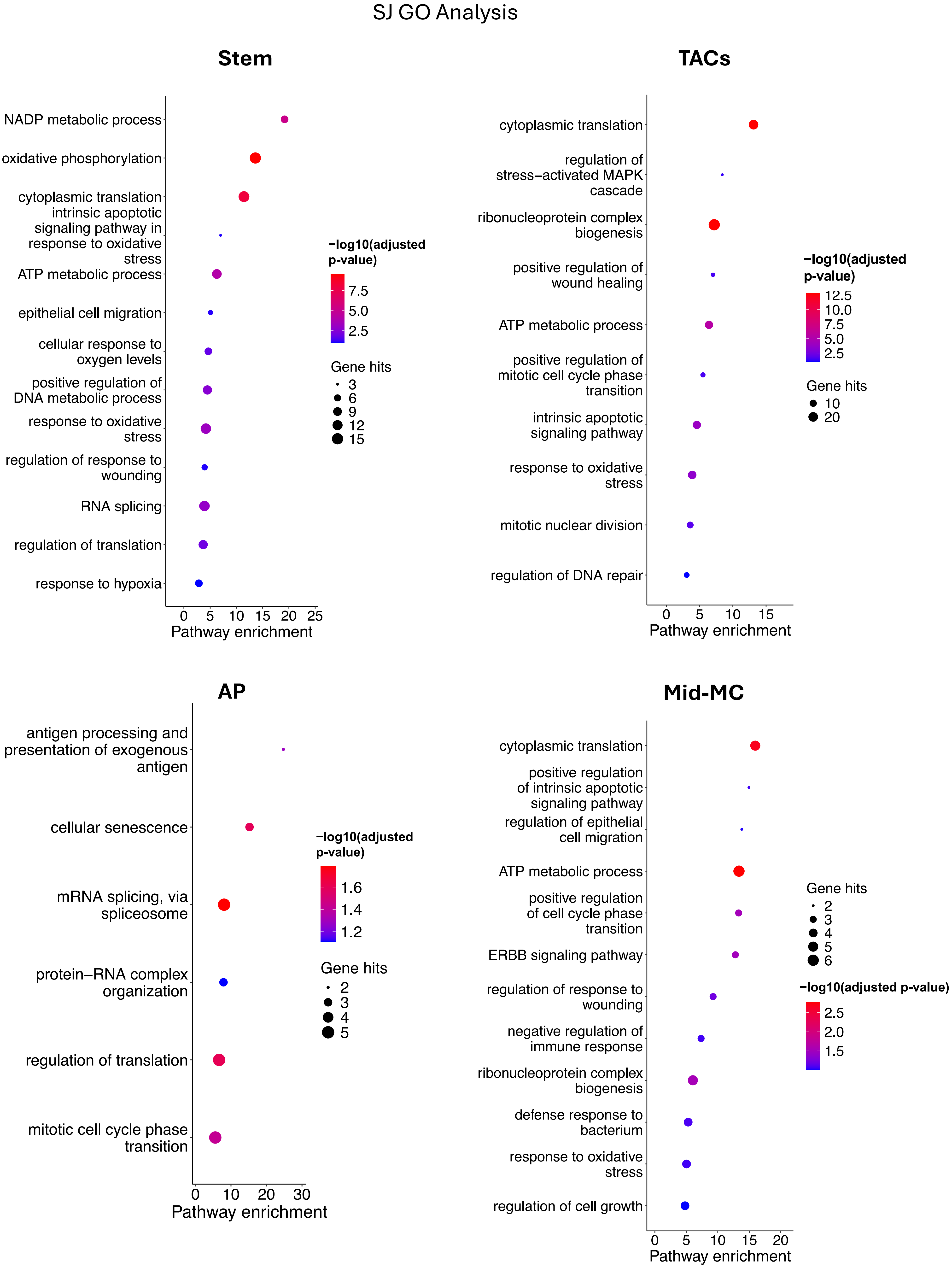



**Supplementary Figure S8. Gene Ontology enrichment of genes with differential splice junctions.**
Selected Gene Ontology biological-process terms overrepresented among genes containing differential splice junctions (DSJs) in stem cells, transit-amplifying cells (TACs), transitional colonocytes (TrC), and middle mature colonocytes (Mid-MC). Comparisons are KO versus WT within each population. DSJs met $p<0.05$ and an absolute difference in junction usage of at least 5 percentage points. Horizontal position shows pathway enrichment, dot size indicates the number of overlapping genes, and color indicates $-\log_{10}$(adjusted p-value). The scRNA-seq dataset comprises three mice per genotype.

### Supplementary Figure S8 (continued)

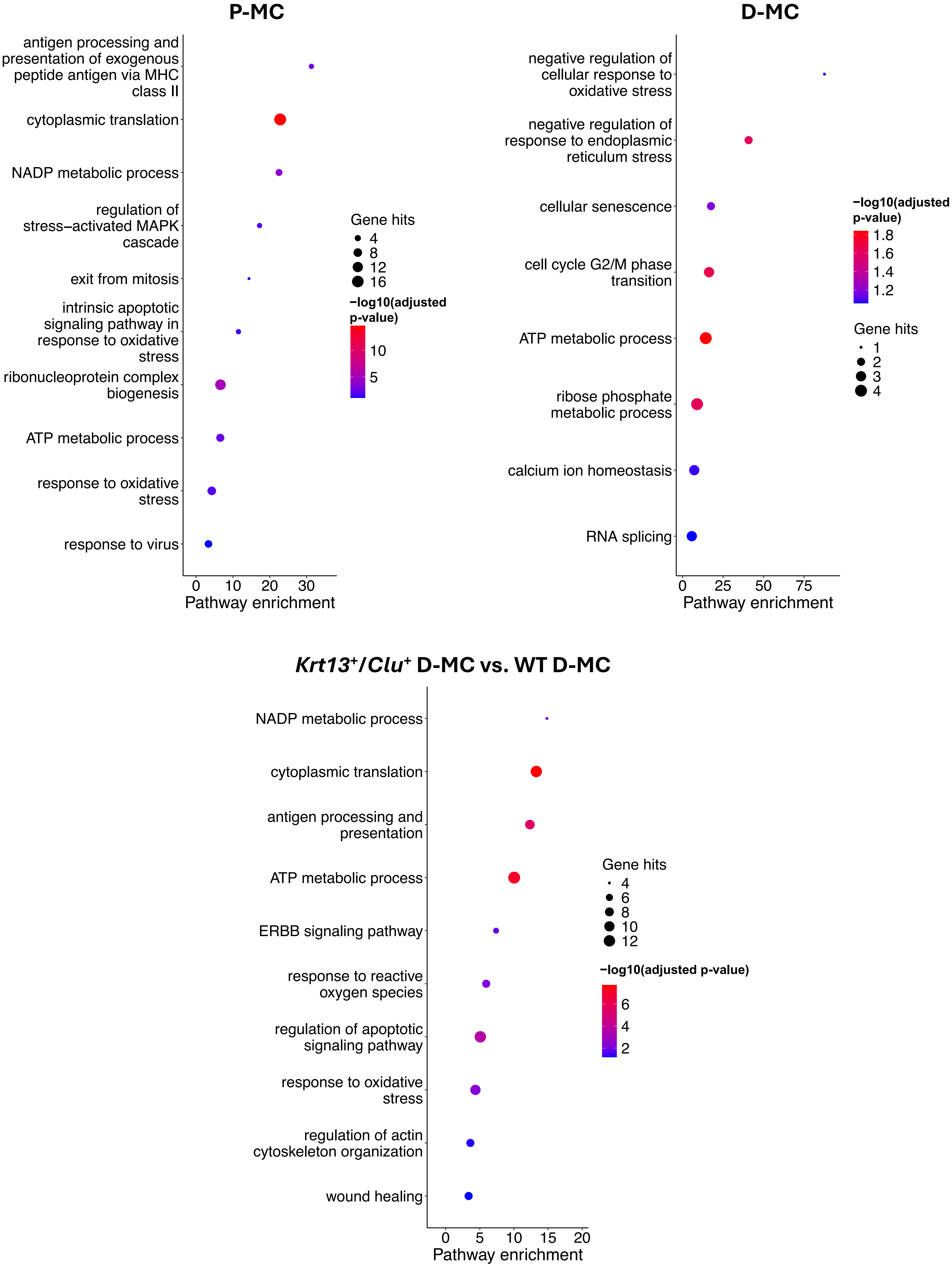


**Supplementary Figure S8 (continued). Gene Ontology enrichment of genes with differential splice junctions.**
Selected Gene Ontology biological-process terms overrepresented among genes containing differential splice junctions (DSJs) in proximal and distal mature colonocytes (P-MC and D-MC), comparing KO with WT. The final plot compares KO *Krt13*$^+$*Clu*$^+$ D-MC with WT D-MC. DSJs met $p<0.05$ and an absolute difference in junction usage of at least 5 percentage points. Horizontal position shows pathway enrichment, dot size indicates the number of overlapping genes, and color indicates $-\log_{10}$(adjusted p-value). The scRNA-seq dataset comprises three mice per genotype.

### Supplementary Figure S9

**A**

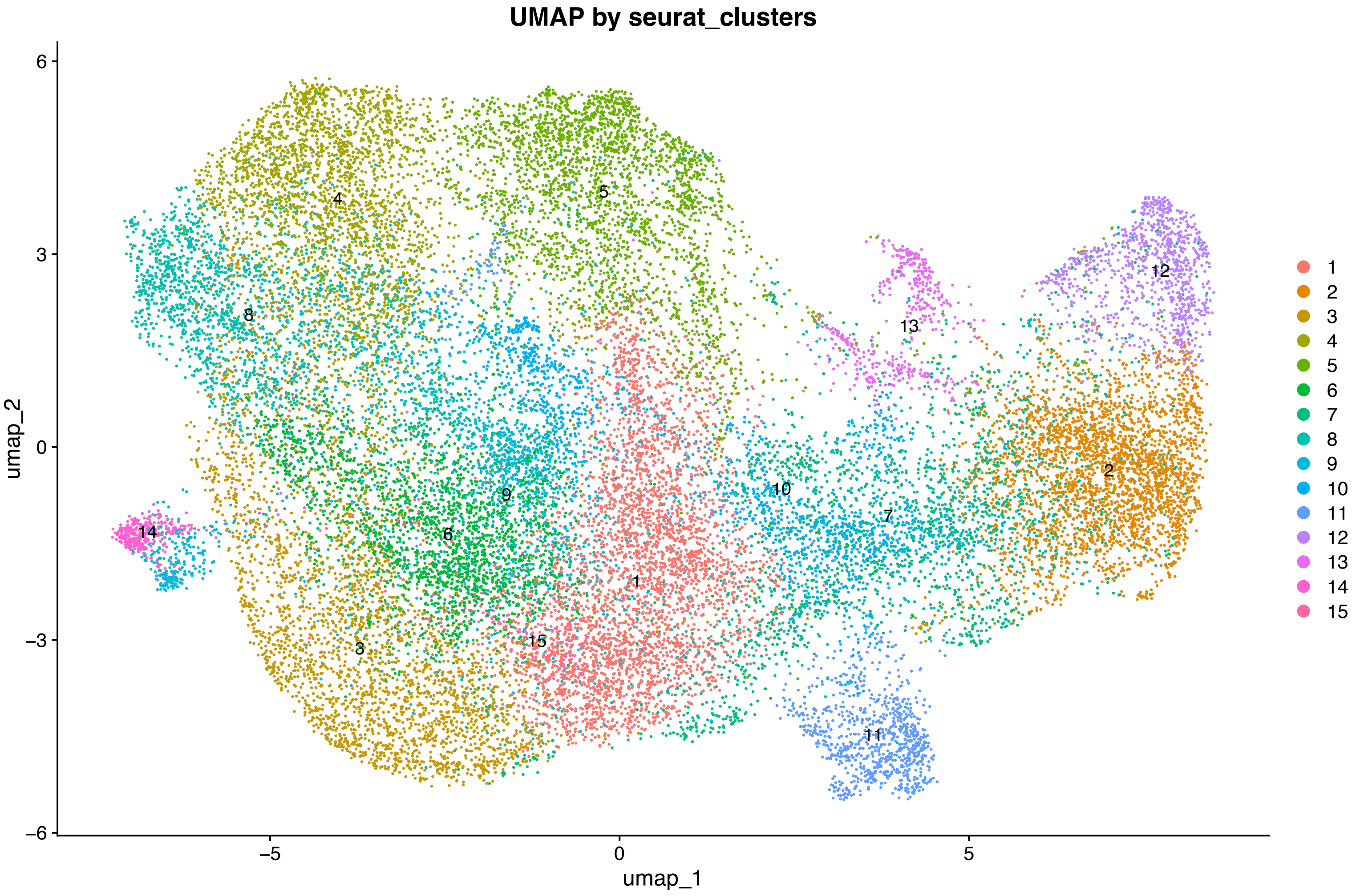


**B**

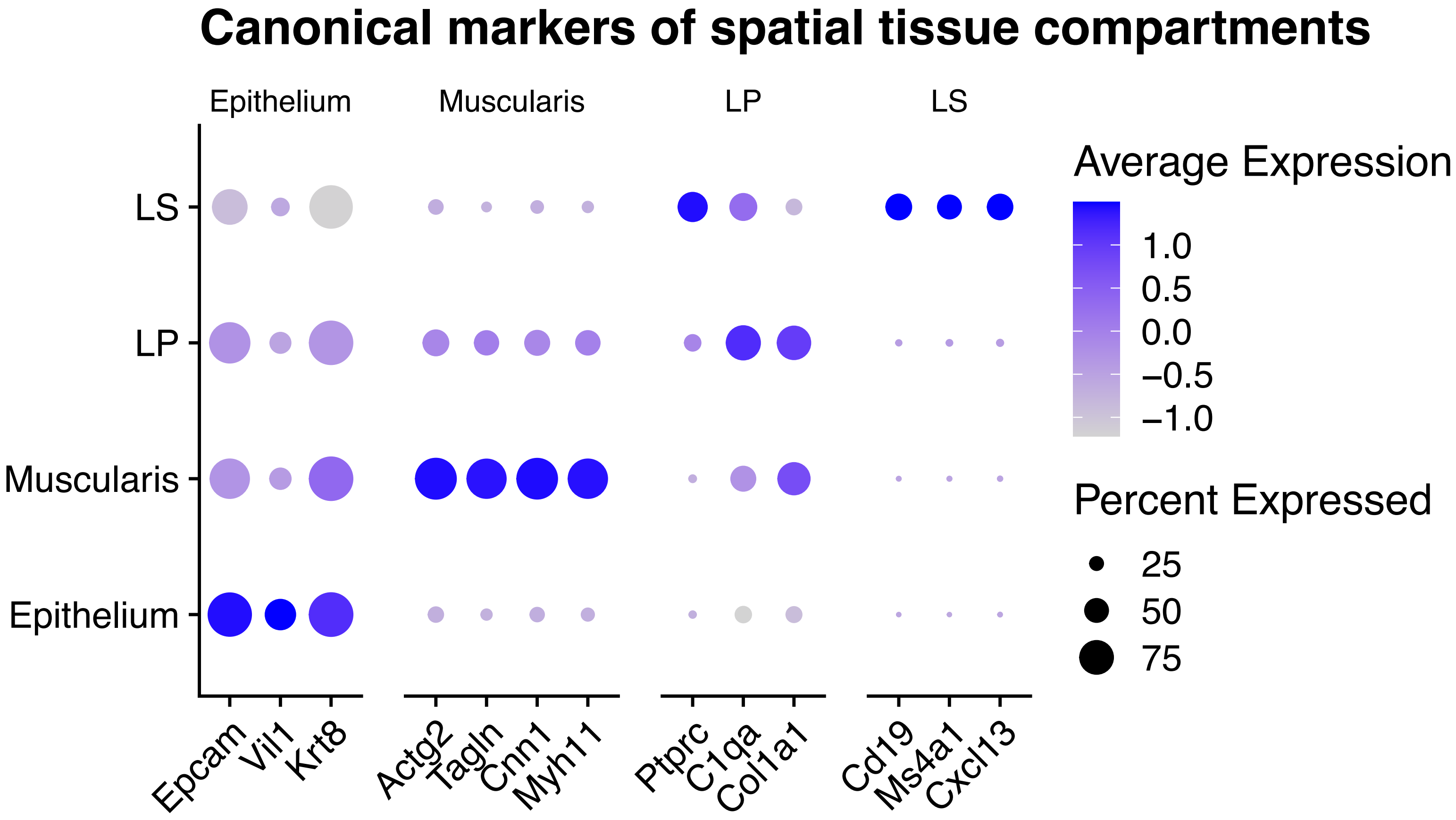


**Supplementary Figure S9. Spatial tissue annotation and epithelial molecular changes.**
(A) UMAP of Visium spots colored by Seurat clusters. (B) Canonical markers supporting annotation of epithelium, muscularis, lamina propria (LP), and lymphoid structures (LS). Dot size indicates the percentage of spots expressing each marker, and color indicates scaled average expression. Spatial data comprise eight WT and seven KO mice.

**C**

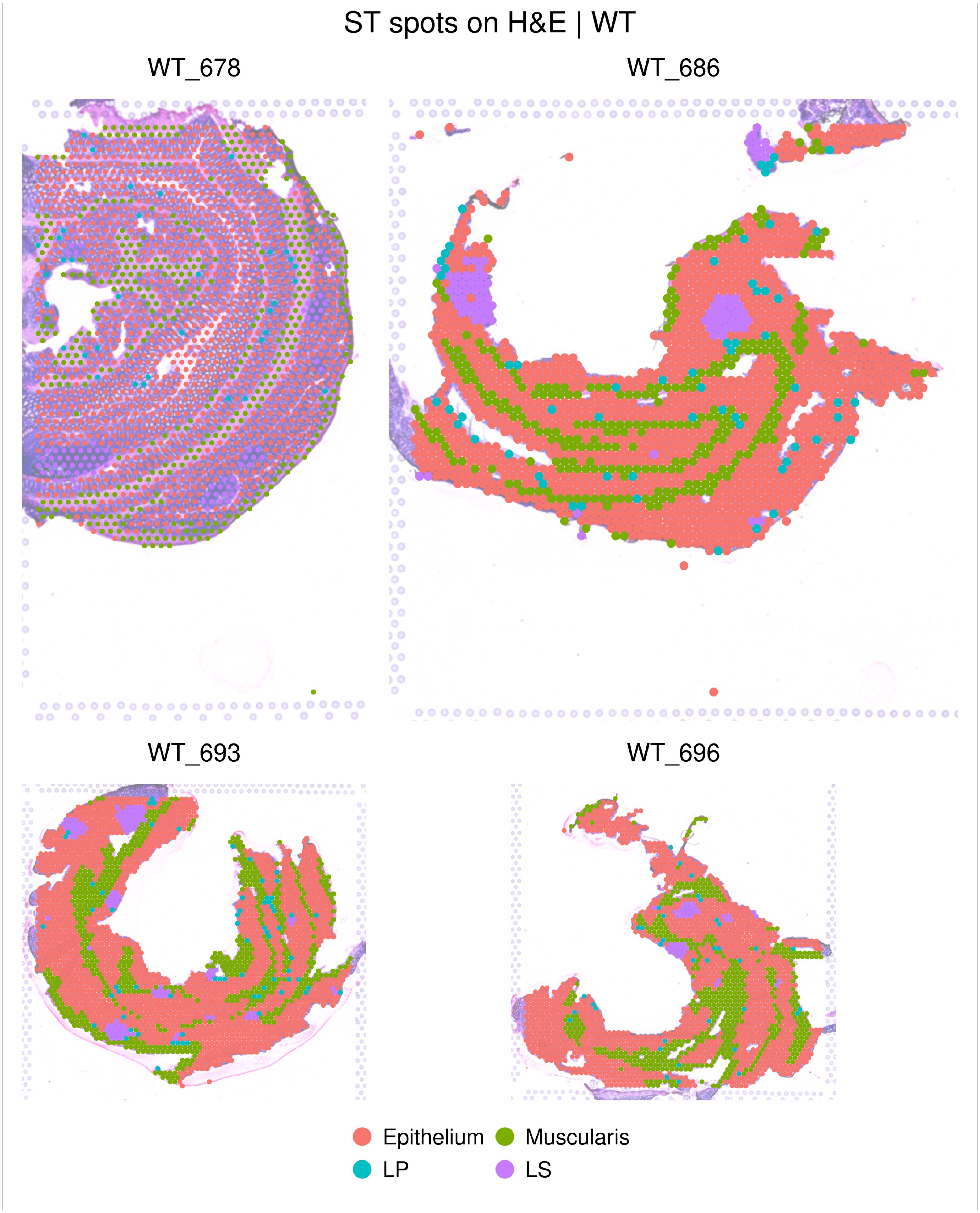


**Supplementary Figure S9 (continued). Spatial tissue annotation and epithelial molecular changes.**
(C) Visium tissue-compartment annotations overlaid on corresponding hematoxylin and eosin (H&E)-stained colon sections. Colors identify epithelium, muscularis, lamina propria (LP), and lymphoid structures (LS), as shown in the key. The continued pages include all eight WT and seven KO mice. Shown here are WT mice 678, 686, 693, and 696.

### Supplementary Figure S9 (continued)

**C**

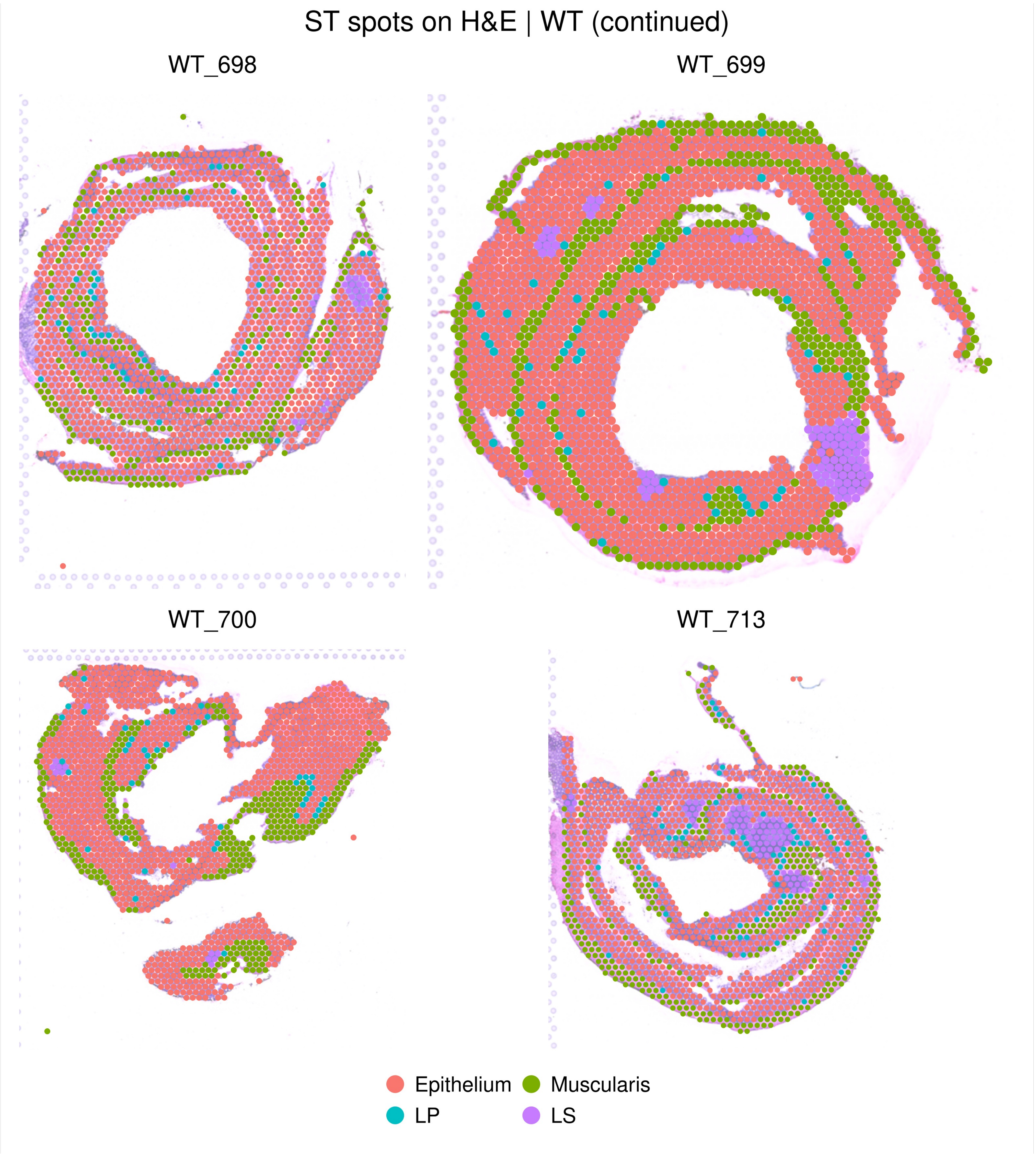



**Supplementary Figure S9 (continued). Spatial tissue annotation and epithelial molecular changes.**
(C, continued) Visium tissue-compartment annotations overlaid on corresponding hematoxylin and eosin (H&E)-stained colon sections. Colors identify epithelium, muscularis, lamina propria (LP), and lymphoid structures (LS), as shown in the key. The continued pages include all eight WT and seven KO mice. Shown here are WT mice 698, 699, 700, and 713.

### Supplementary Figure S9 (continued)

**C**

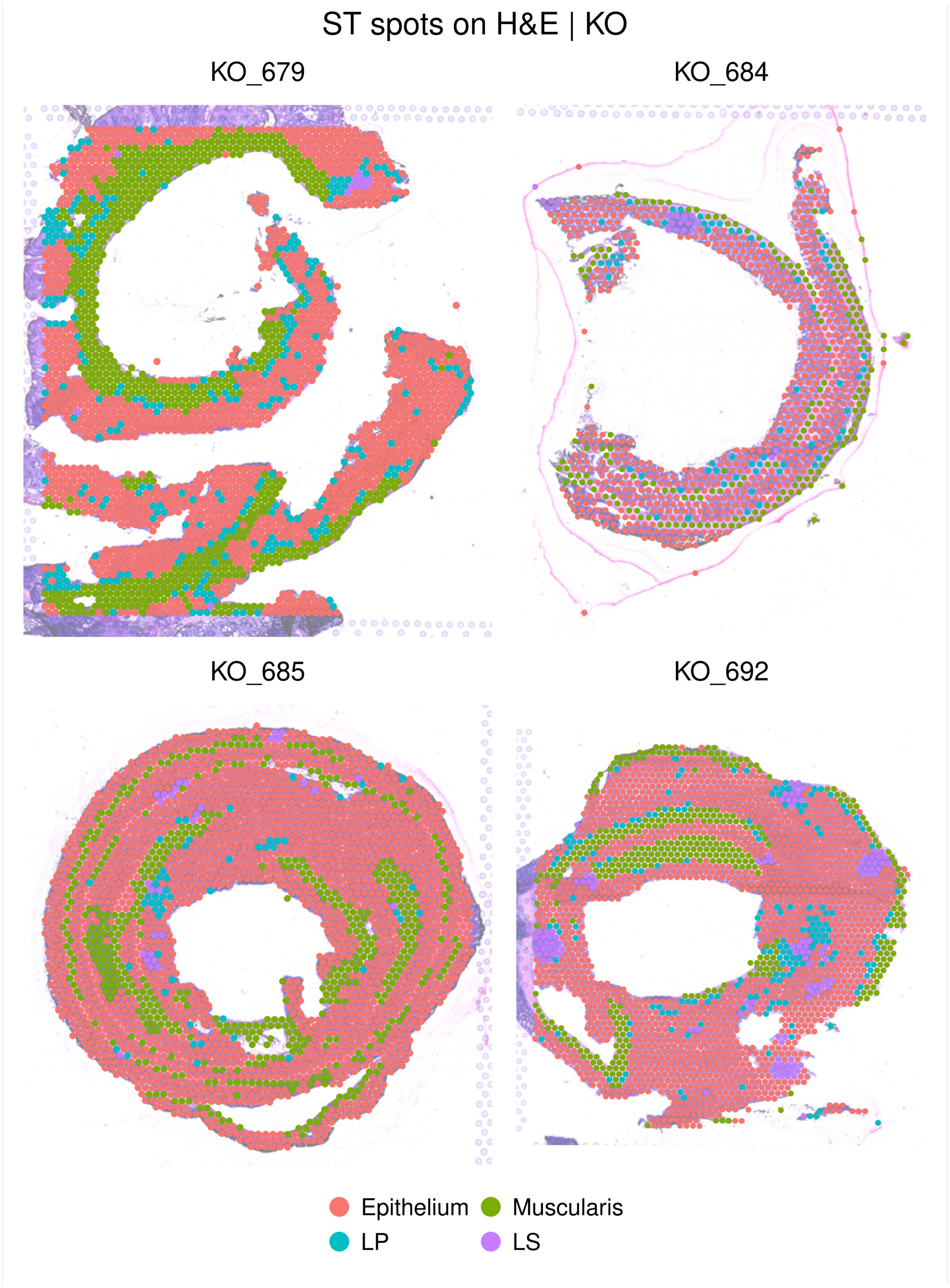


**Supplementary Figure S9 (continued). Spatial tissue annotation and epithelial molecular changes.**
(C, continued) Visium tissue-compartment annotations overlaid on corresponding hematoxylin and eosin (H&E)-stained colon sections. Colors identify epithelium, muscularis, lamina propria (LP), and lymphoid structures (LS), as shown in the key. The continued pages include all eight WT and seven KO mice. Shown here are KO mice 679, 684, 685, and 692.

**C**

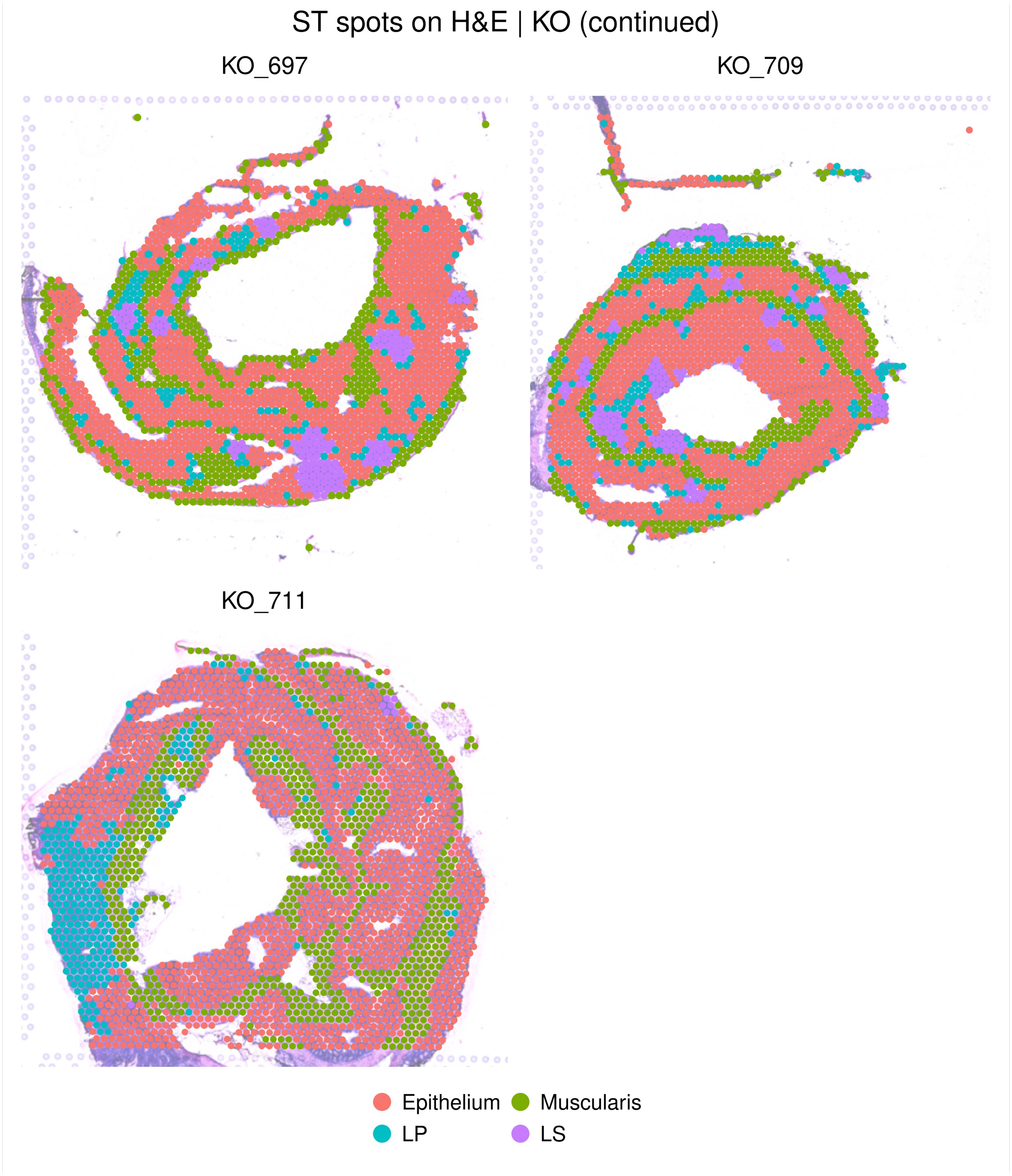


**Supplementary Figure S9 (continued). Spatial tissue annotation and epithelial molecular changes.**
(C, continued) Visium tissue-compartment annotations overlaid on corresponding hematoxylin and eosin (H&E)-stained colon sections. Colors identify epithelium, muscularis, lamina propria (LP), and lymphoid structures (LS), as shown in the key. The continued pages include all eight WT and seven KO mice. Shown here are KO mice 697, 709, and 711.

### Supplementary Figure S9 (continued)

**D**

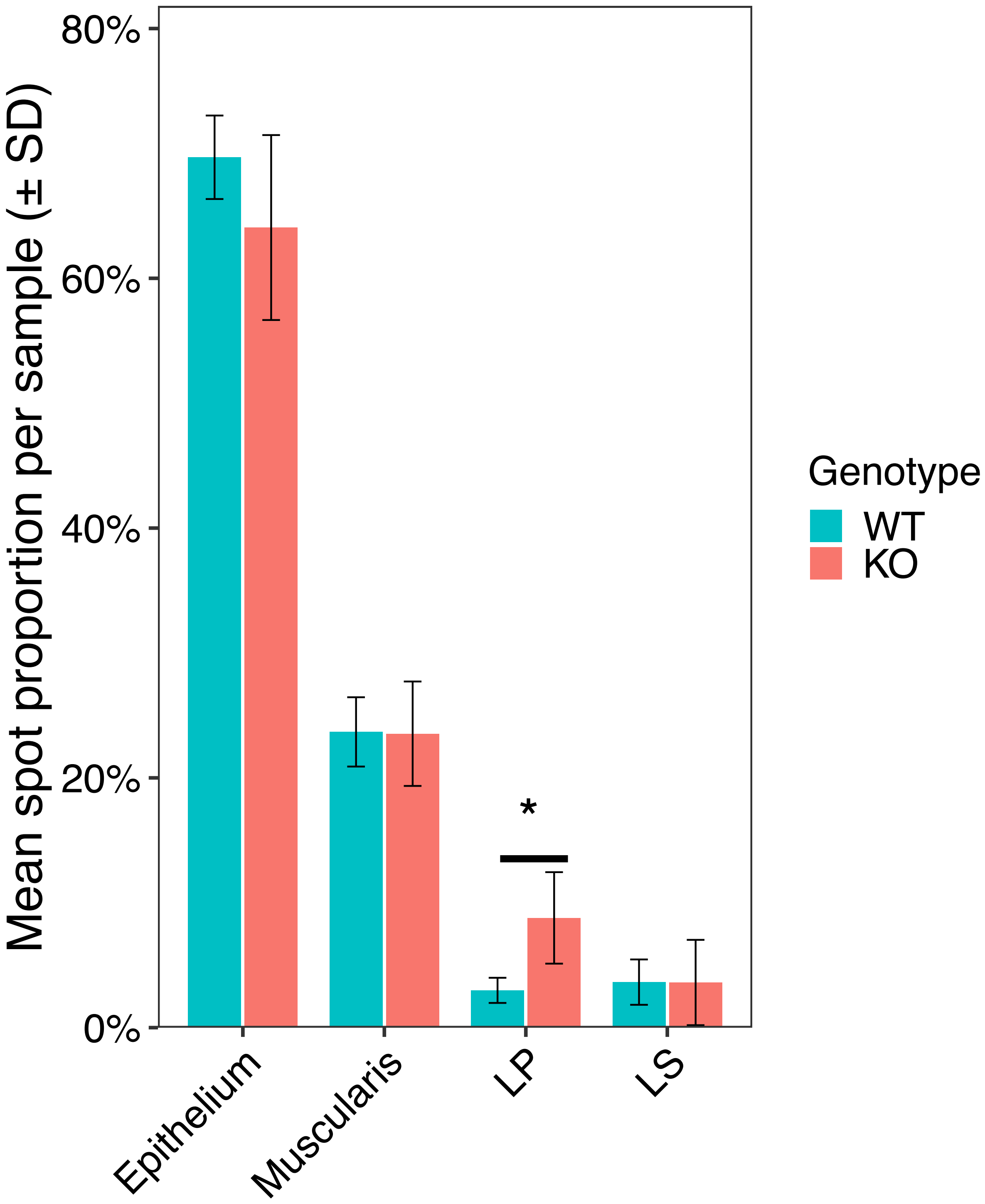


**Supplementary Figure S9 (continued). Spatial tissue annotation and epithelial molecular changes.**
(D) Compartment proportions among tissue spots, summarized per mouse as mean ± SD (8 WT and 7 KO mice after quality control). Differential abundance was assessed using Speckle. *FDR-adjusted $p<0.05$. WT, turquoise; KO, salmon in D. LP, lamina propria; LS, lymphoid structures.

**E**

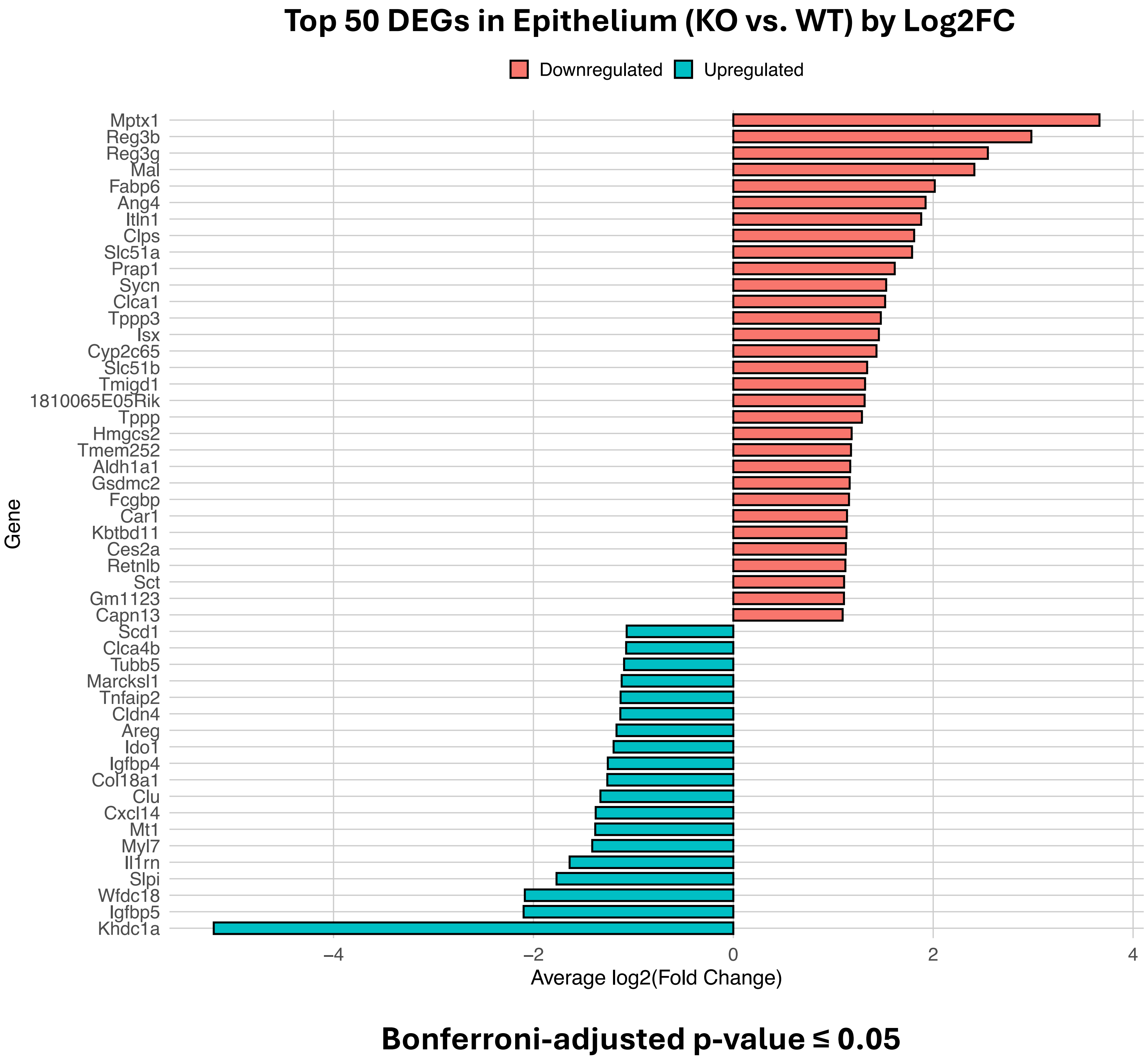


**Supplementary Figure S9 (continued). Spatial tissue annotation and epithelial molecular changes.**
(E) The 50 epithelial differentially expressed genes with the largest absolute $\log_2$ fold changes, restricted to Bonferroni-adjusted $p \leq 0.05$. Fold-change signs are intentionally reversed relative to $\log_2$(KO/WT) for display, with downregulated genes placed at the top. Positive bars (salmon) indicate lower expression in KO, and negative bars (turquoise) indicate higher expression in KO. Spatial data comprise eight WT and seven KO mice.

### Supplementary Figure S9 (continued)

**F**

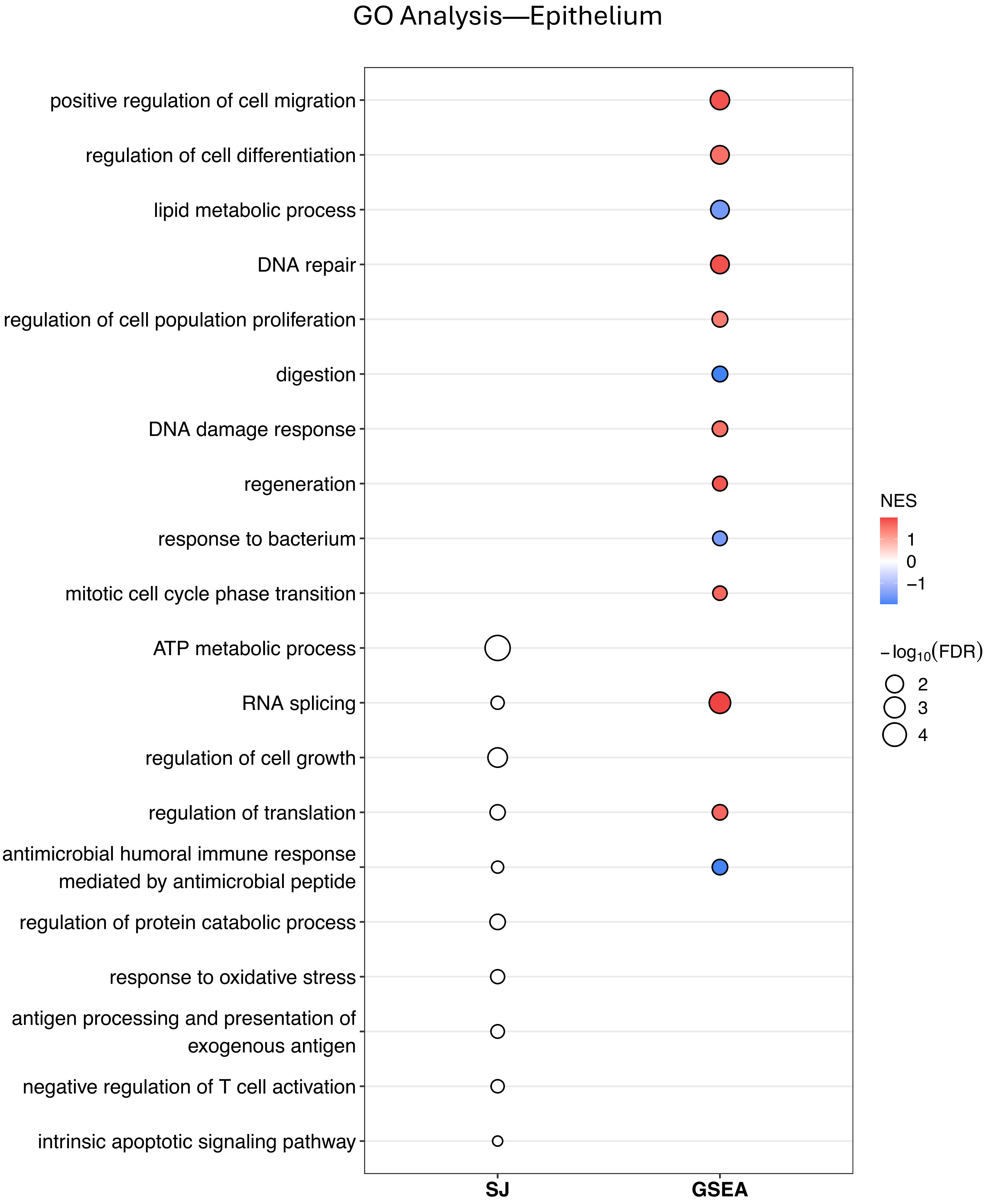


**Supplementary Figure S9 (continued). Spatial tissue annotation and epithelial molecular changes.**
(F) Selected Gene Ontology terms from overrepresentation analysis of genes containing differential splice junctions (SJ) and gene-set enrichment analysis of ranked expression changes (GSEA) in spatial epithelial spots. Dot size indicates $-\log_{10}(FDR)$. GSEA color indicates the normalized enrichment score (NES), with positive and negative values indicating enrichment toward KO and WT, respectively. SJ circles show enrichment without an expression-direction score. Spatial data comprise eight WT and seven KO mice. FDR, false discovery rate.

### Supplementary Figure S10

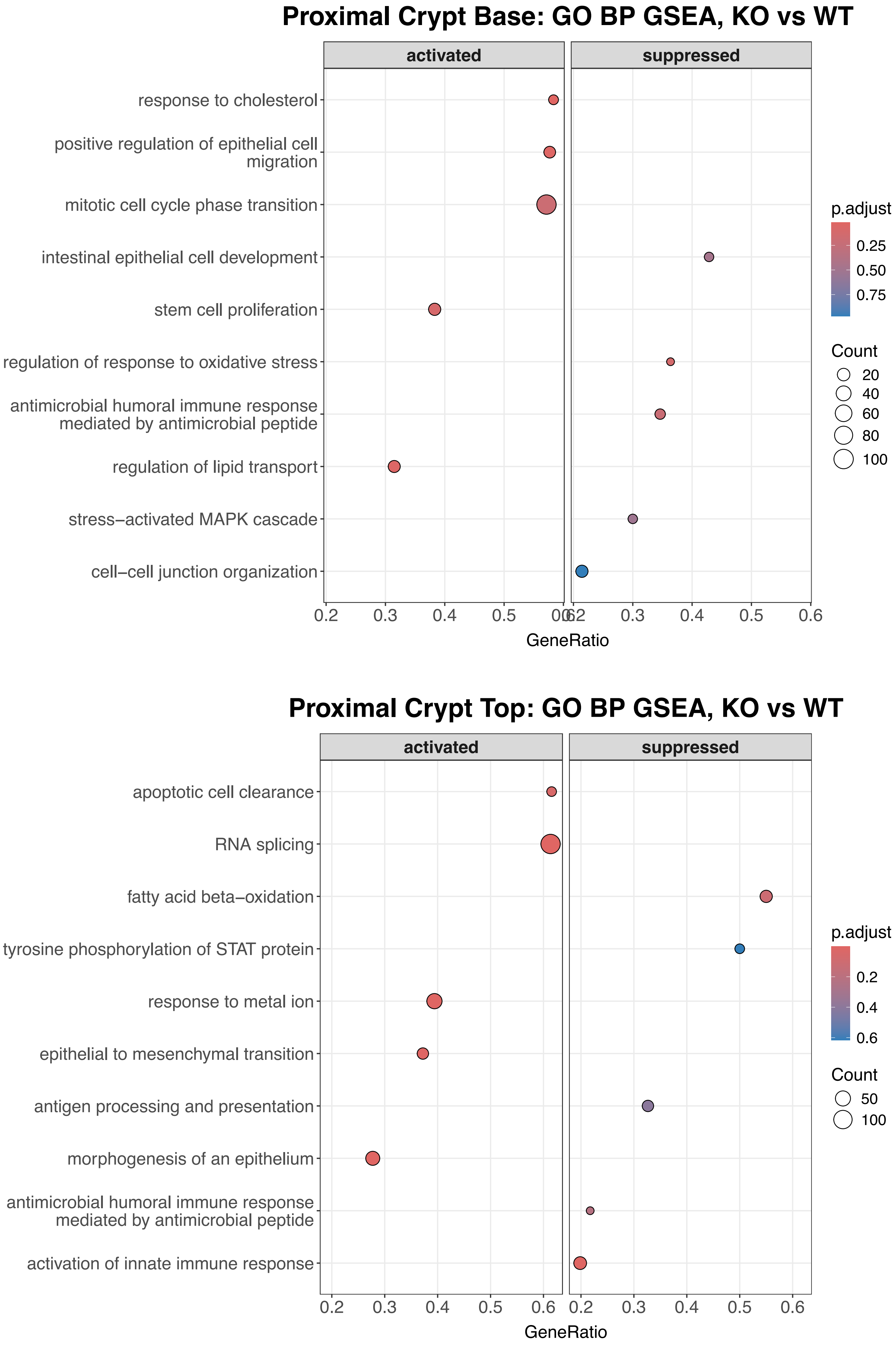


**Supplementary Figure S10. Gene-set enrichment across spatial epithelial domains.**
Selected Gene Ontology biological-process gene sets from GSEA of KO-versus-WT expression rankings in proximal crypt-base and proximal crypt-top domains. Activated and suppressed indicate positive and negative enrichment in KO, respectively. Horizontal position shows GeneRatio, dot size indicates gene count, and color indicates the Benjamini–Hochberg-adjusted p-value across tested gene sets within each domain. The plots include nonsignificant terms and therefore display enrichment direction without implying that every term meets $FDR<0.05$. Spatial data comprise eight WT and seven KO mice.

### Supplementary Figure S10 (continued)

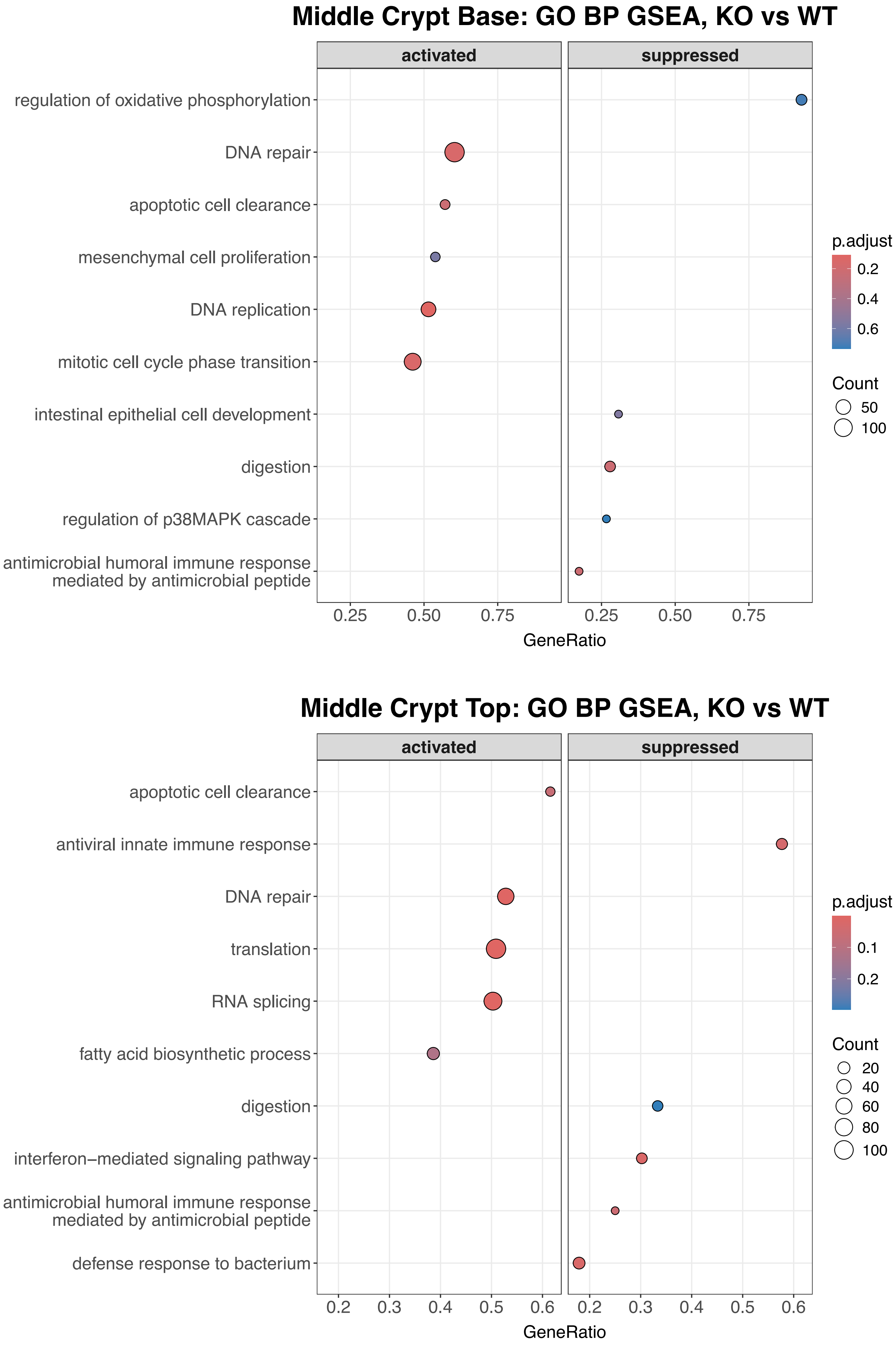


**Supplementary Figure S10 (continued). Gene-set enrichment across spatial epithelial domains.**
Selected Gene Ontology biological-process gene sets from GSEA of KO-versus-WT expression rankings in middle crypt-base and middle crypt-top domains. Activated and suppressed indicate positive and negative enrichment in KO, respectively. Horizontal position shows GeneRatio, dot size indicates gene count, and color indicates the Benjamini–Hochberg-adjusted p-value across tested gene sets within each domain. The plots include nonsignificant terms and therefore display enrichment direction without implying that every term meets $FDR<0.05$. Spatial data comprise eight WT and seven KO mice.

### Supplementary Figure S10 (continued)

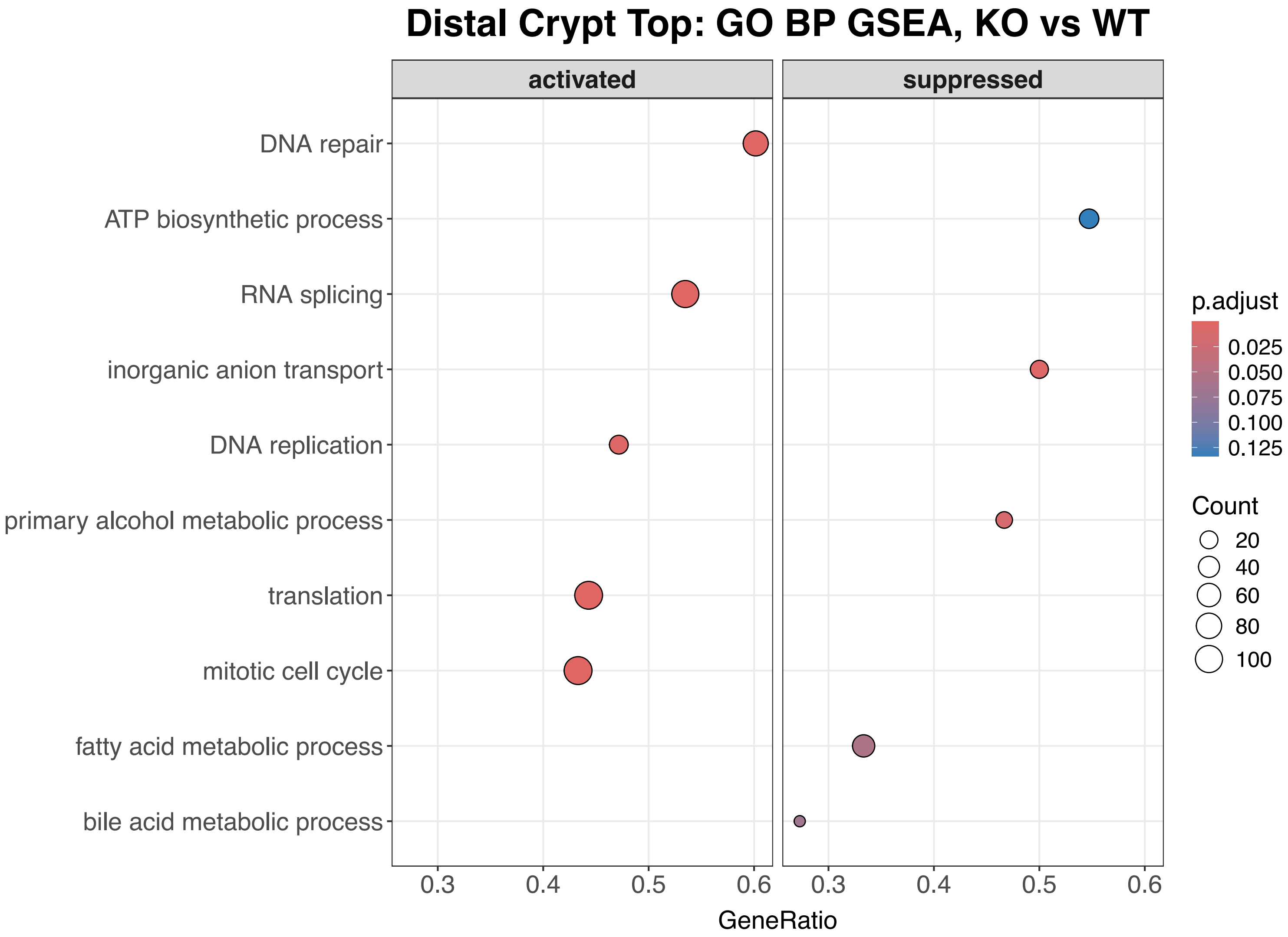


**Supplementary Figure S10 (continued). Gene-set enrichment across spatial epithelial domains.**
Selected Gene Ontology biological-process gene sets from GSEA of KO-versus-WT expression rankings in the distal crypt-top domain. The distal crypt-base analysis is shown in figure 5J. Activated and suppressed indicate positive and negative enrichment in KO, respectively. Horizontal position shows GeneRatio, dot size indicates gene count, and color indicates the Benjamini–Hochberg-adjusted p-value across tested gene sets within this domain. The plot includes nonsignificant terms and therefore displays enrichment direction without implying that every term meets FDR<0.05. Spatial data comprise eight WT and seven KO mice.

### Supplementary Figure S11

**A**

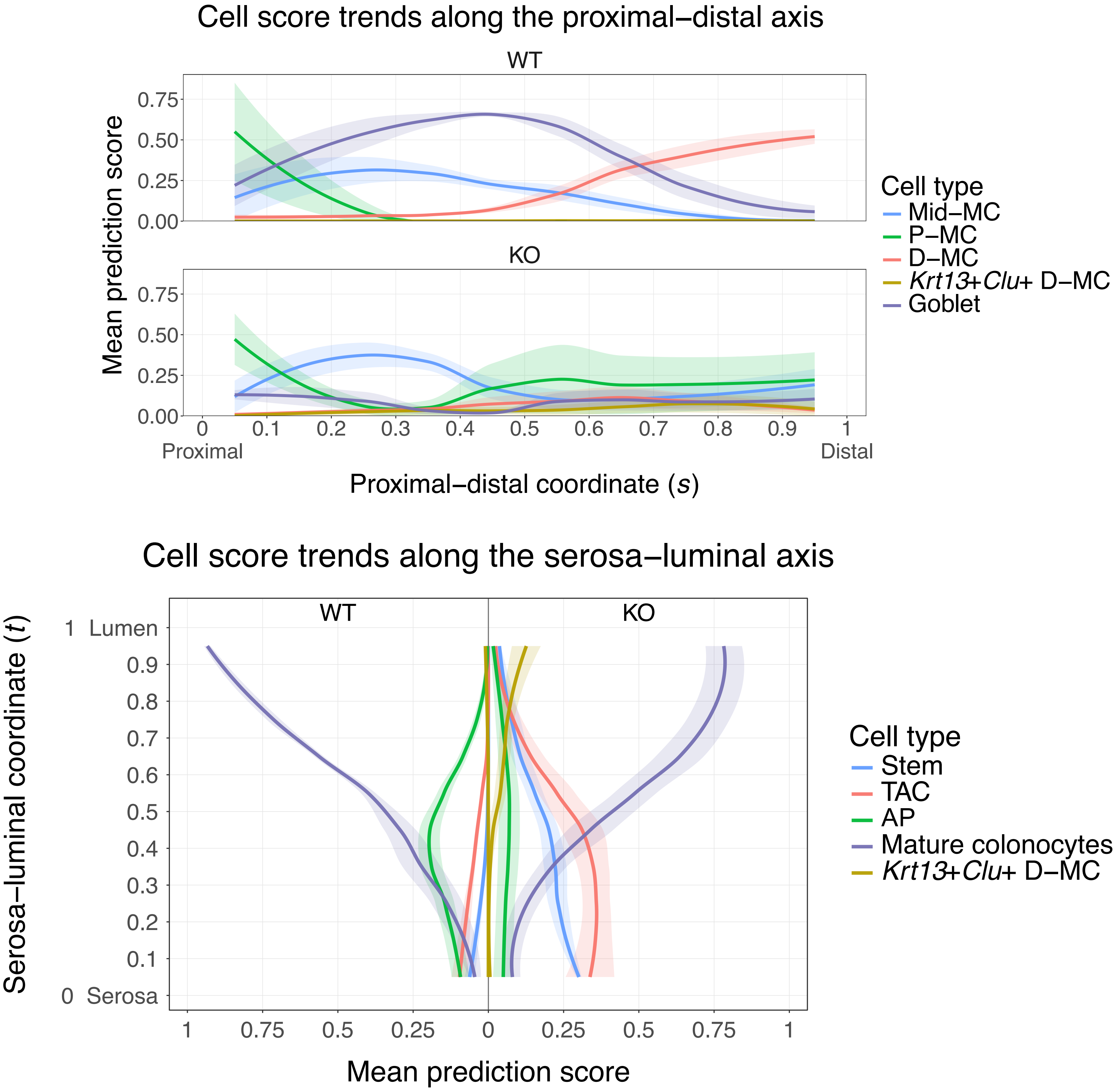


**Supplementary Figure S11. Spatial epithelial-state profiles and goblet-cell prediction scores.**

(A) scRNA-seq-derived cell-state prediction scores along the proximal–distal coordinate $s$ (top) and serosa–luminal coordinate $t$ (bottom). Curves show LOESS-smoothed means of mouse-level spatial-bin averages, and ribbons show smoothed mean ± SEM bounds (n=3 mice per genotype). $s=0$ and $s=1$ denote proximal and distal positions, and $t=0$ and $t=1$ denote serosal and luminal positions. Scores quantify transcriptomic similarity to the scRNA-seq reference and should not be interpreted as directly measured cell fractions.

### Supplementary Figure S11 (continued)

**B**

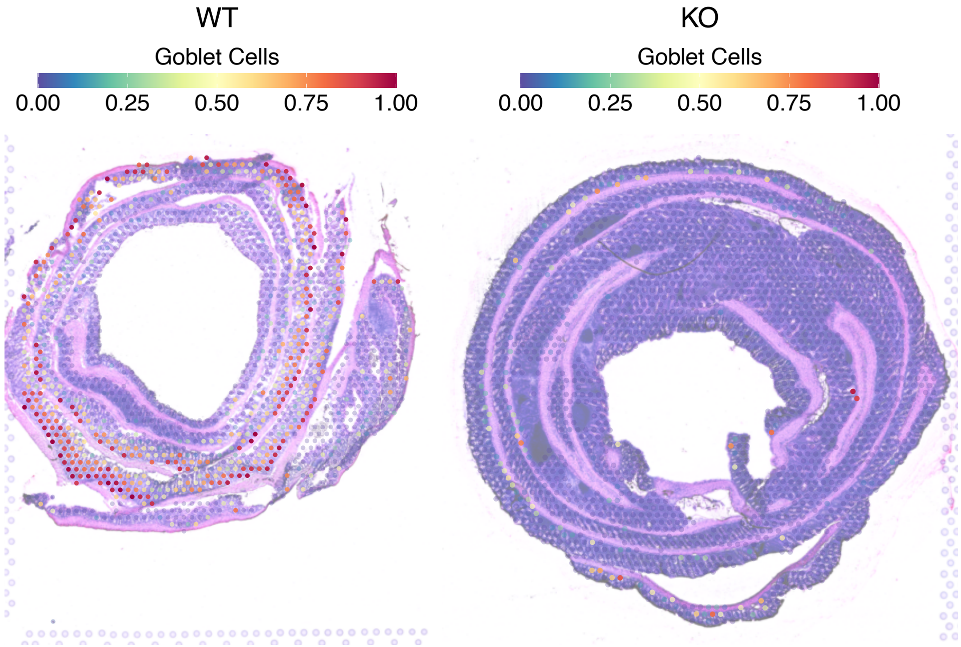


**C**

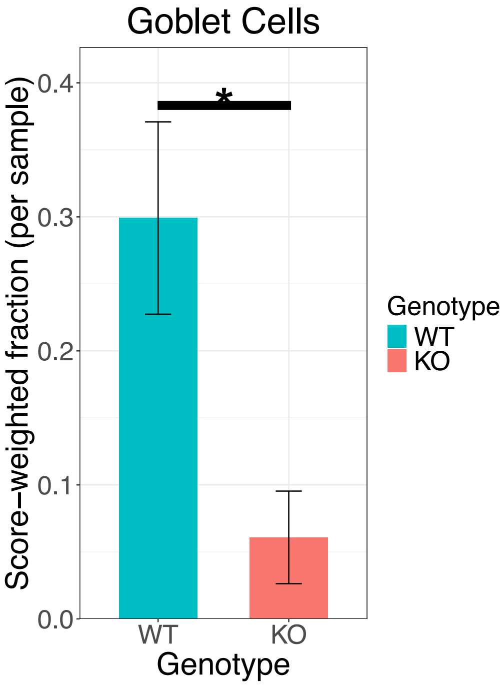


**D**

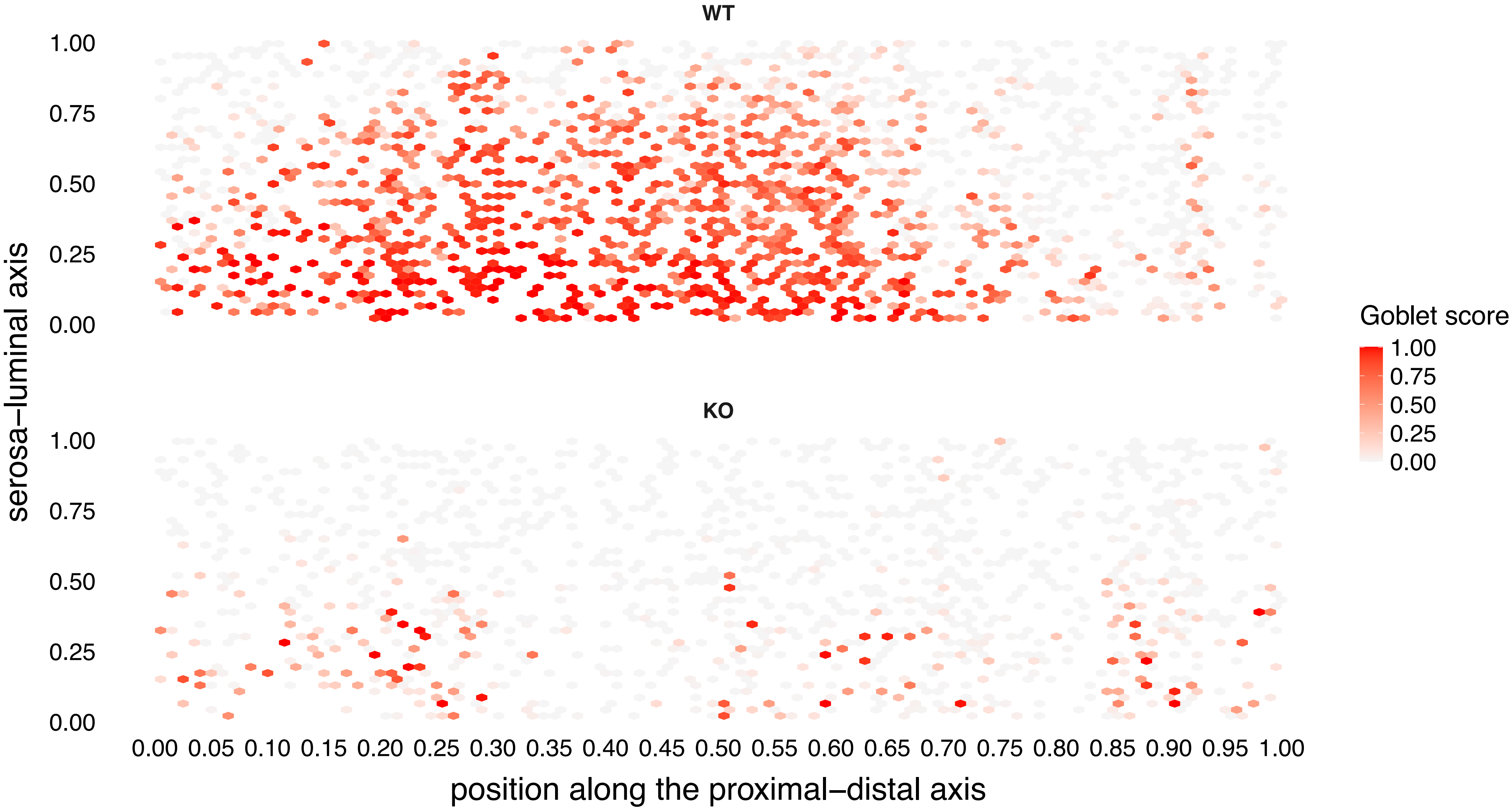


**Supplementary Figure S11 (continued). Spatial epithelial-state profiles and goblet-cell prediction scores.**
(B) Goblet-cell prediction scores projected onto representative WT and KO hematoxylin and eosin (H&E) sections. (C) Prediction-score-weighted goblet-cell fraction summarized per mouse (8 WT and 7 KO). The spatial cohort initially comprised eight mice per genotype; one KO library (KO_691) was excluded during quality control. Bars show mean ± SD. Genotypes were compared using a two-sided Welch’s t-test. *$p<0.05$. WT, turquoise; KO, salmon. (D) Goblet-cell prediction scores in unrolled epithelial coordinates. Scores quantify transcriptomic similarity to the scRNA-seq reference and should not be interpreted as directly measured cell fractions.

### Supplementary Figure S12

**A**

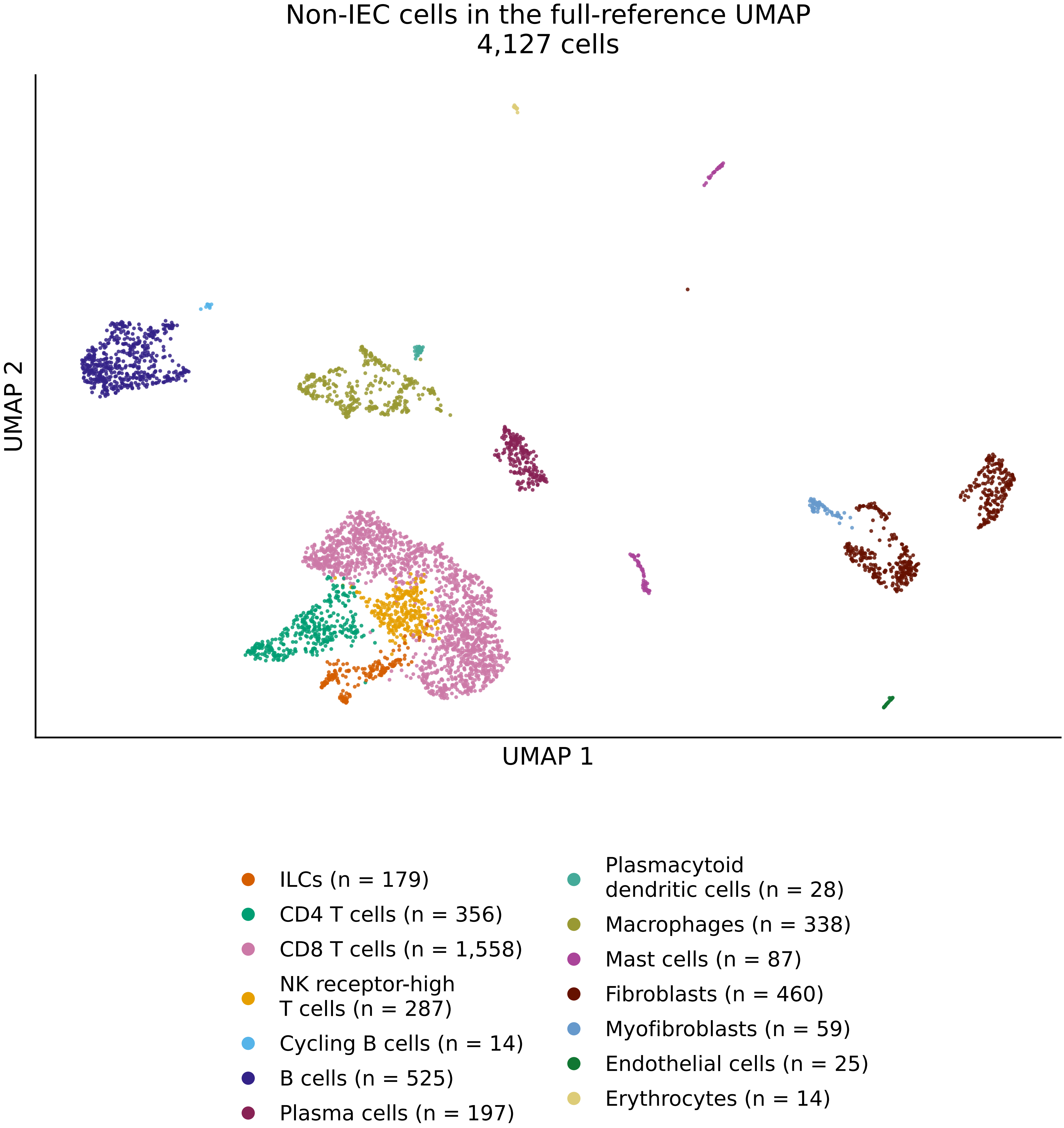


**Supplementary Figure S12. Single-cell reference annotation for spatial cell-abundance estimation.**
(A) UMAP of 4,127 non-intestinal epithelial cells (non-IECs), displayed using their coordinates in the full 7,711-cell colonic reference from three WT and three KO mice. Colors identify 14 non-IEC populations, with cell counts indicated in the key. These annotations defined the reference for cell2location analysis. ILCs, innate lymphoid cells; NK, natural killer.

**B**

#### Reference markers 1/3: Identity and T-cell programs

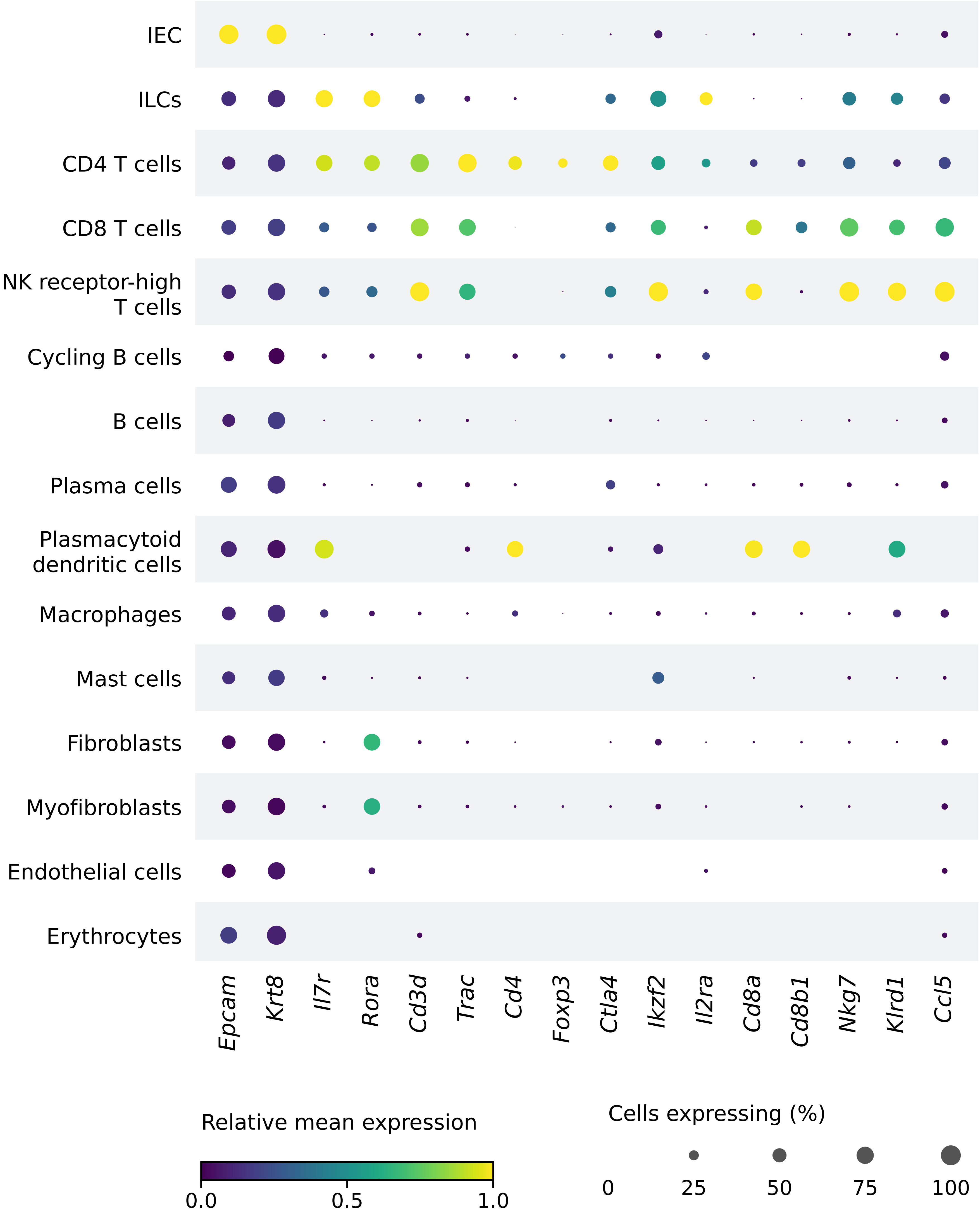



**Supplementary Figure S12 (continued). Single-cell reference annotation for spatial cell-abundance estimation.**
(B) Canonical marker expression for identity and T-cell programs across all 15 cell categories in the colonic reference from three WT and three KO mice, including intestinal epithelial cells (IECs). Dot color represents mean log-normalized expression scaled within each gene across cell categories. Dot size represents the percentage of cells expressing each gene. These annotations defined the reference for cell2location analysis. ILCs, innate lymphoid cells; NK, natural killer.

**C**

**Reference markers 2/3: B-cell and myeloid programs**

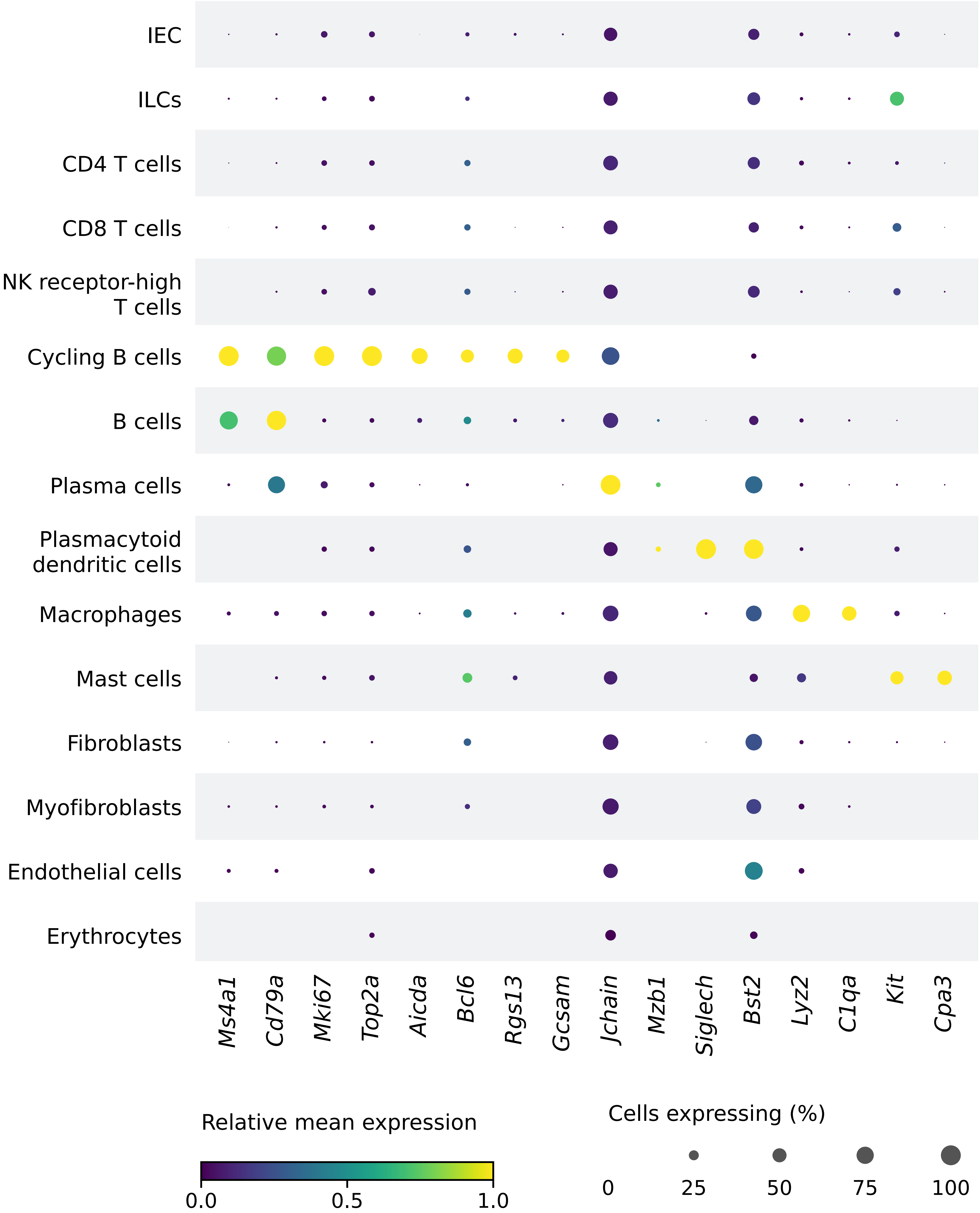


**Supplementary Figure S12 (continued). Single-cell reference annotation for spatial cell-abundance estimation.**
(C) Canonical marker expression for B-cell and myeloid programs across all 15 cell categories in the colonic reference from three WT and three KO mice, including intestinal epithelial cells (IECs). Dot color represents mean log-normalized expression scaled within each gene across cell categories. Dot size represents the percentage of cells expressing each gene. These annotations defined the reference for cell2location analysis. ILCs, innate lymphoid cells; NK, natural killer.

**D**

**Reference markers 3/3: Stromal and additional lineage markers**

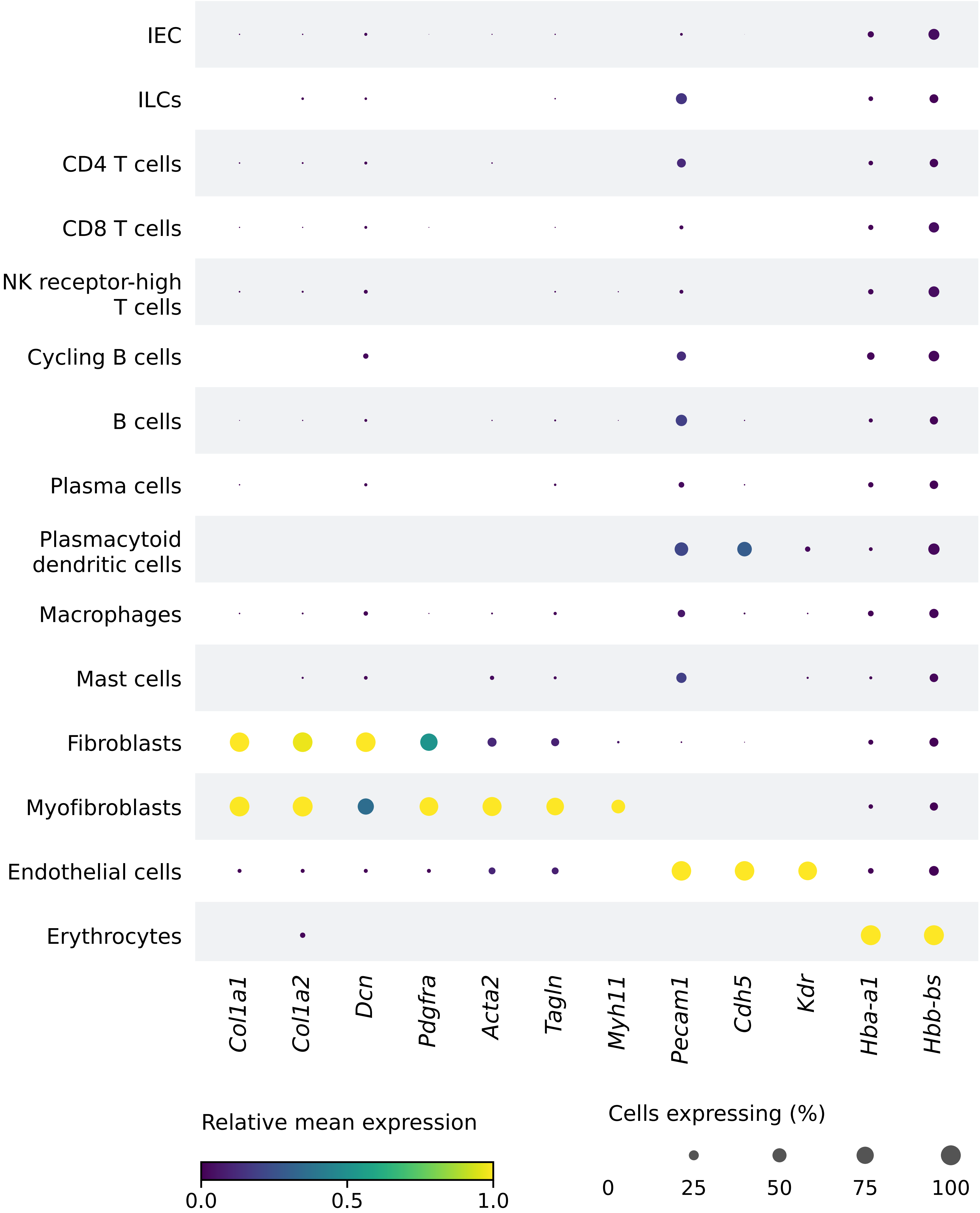



**Supplementary Figure S12 (continued). Single-cell reference annotation for spatial cell-abundance estimation.**
(D) Canonical marker expression for stromal and additional lineage markers across all 15 cell categories in the colonic reference from three WT and three KO mice, including intestinal epithelial cells (IECs). Dot color represents mean log-normalized expression scaled within each gene across cell categories. Dot size represents the percentage of cells expressing each gene. These annotations defined the reference for cell2location analysis. ILCs, innate lymphoid cells; NK, natural killer.

### Supplementary Figure S13

**A**

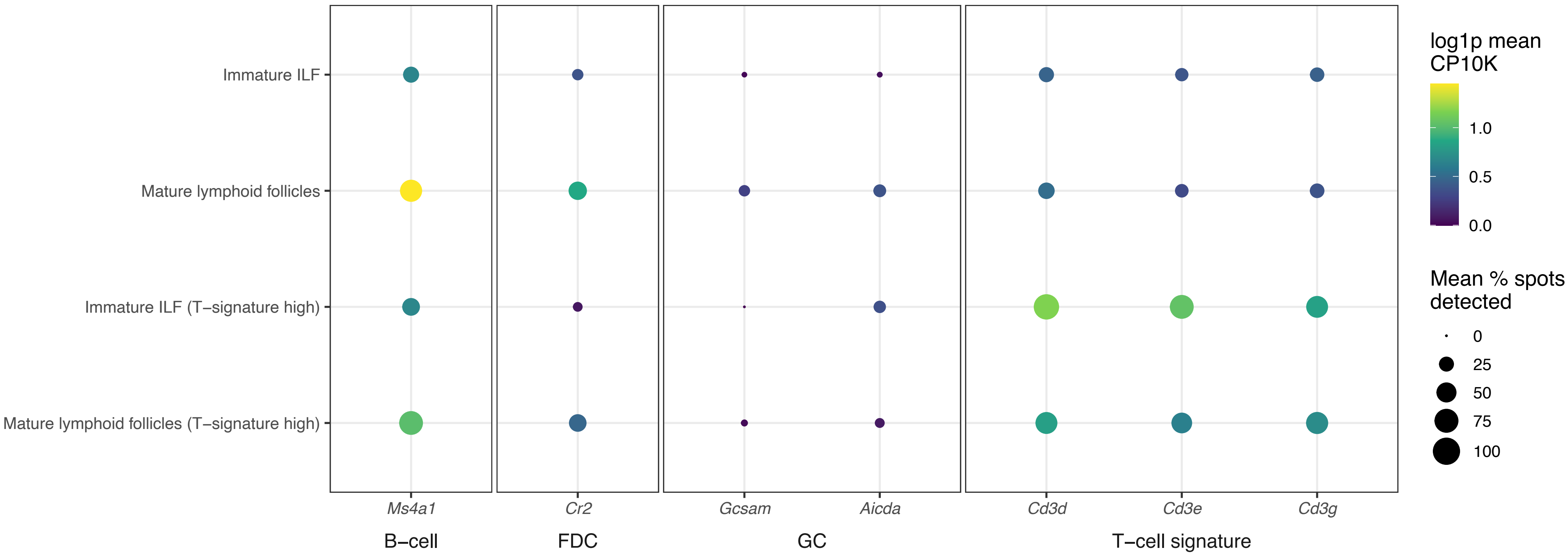


**Supplementary Figure S13. Spatial distribution, marker support, and size of colonic lymphoid structures.**
(A) Selected B-cell, follicular dendritic cell (FDC), germinal-center (GC), and T-cell markers in immature isolated lymphoid follicles (ILFs), mature lymphoid follicles, and their T-signature-high variants. Color represents log1p mean counts per 10,000 (CP10K), and dot size represents the mean percentage of expressing spots, with equal mouse weighting after averaging foci within each mouse.

**B**

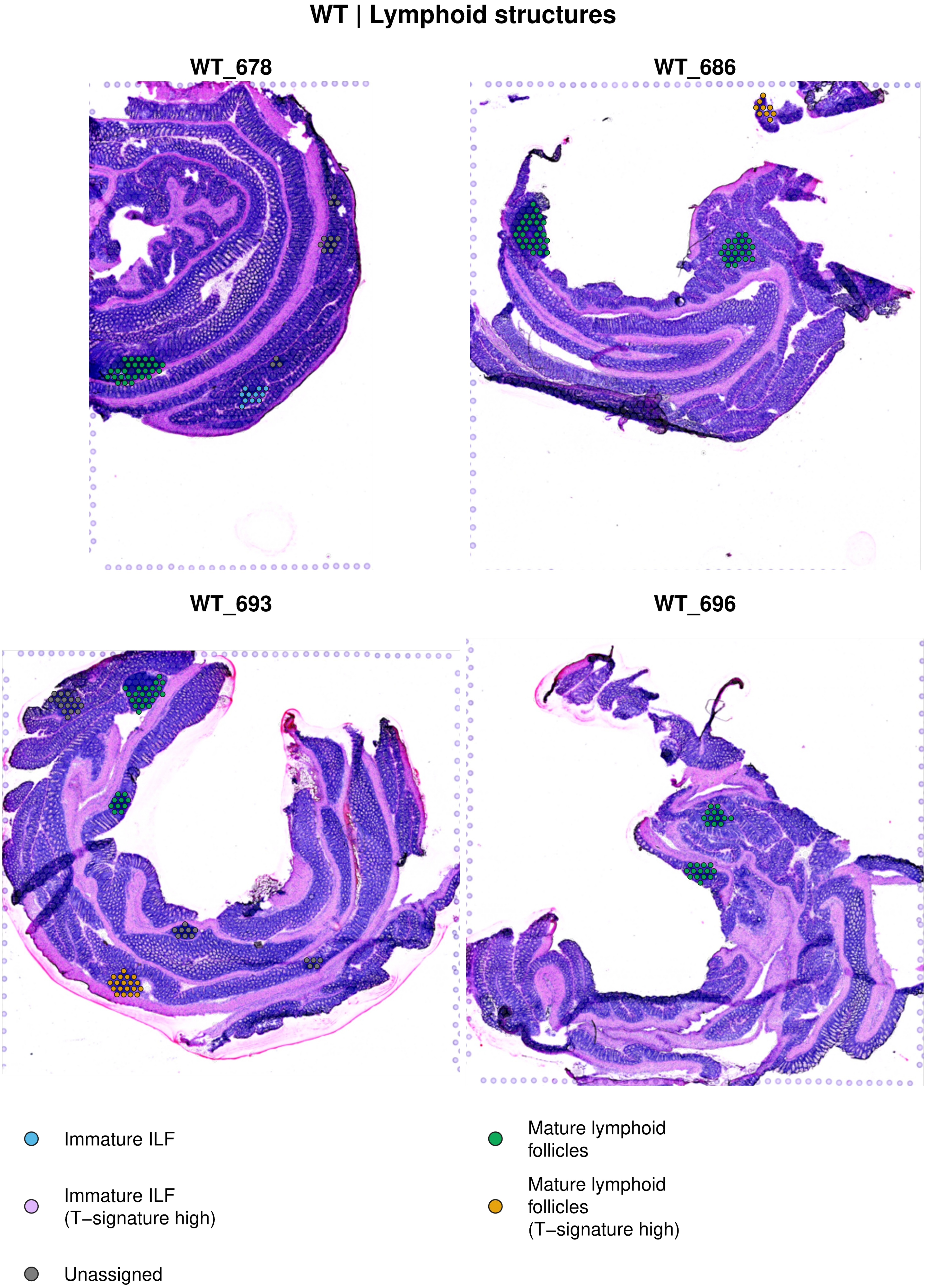


**Supplementary Figure S13 (continued). Spatial distribution, marker support, and size of colonic lymphoid structures.**
(B) Spatial locations and classifications of lymphoid structures overlaid on corresponding hematoxylin and eosin (H&E)-stained colon sections. Colors identify immature isolated lymphoid follicles (ILFs), mature lymphoid follicles, their T-signature-high variants, and unassigned structures, as shown in the key. The continued pages include all eight WT and seven KO mice. Shown here are WT mice 678, 686, 693, and 696.

**B**

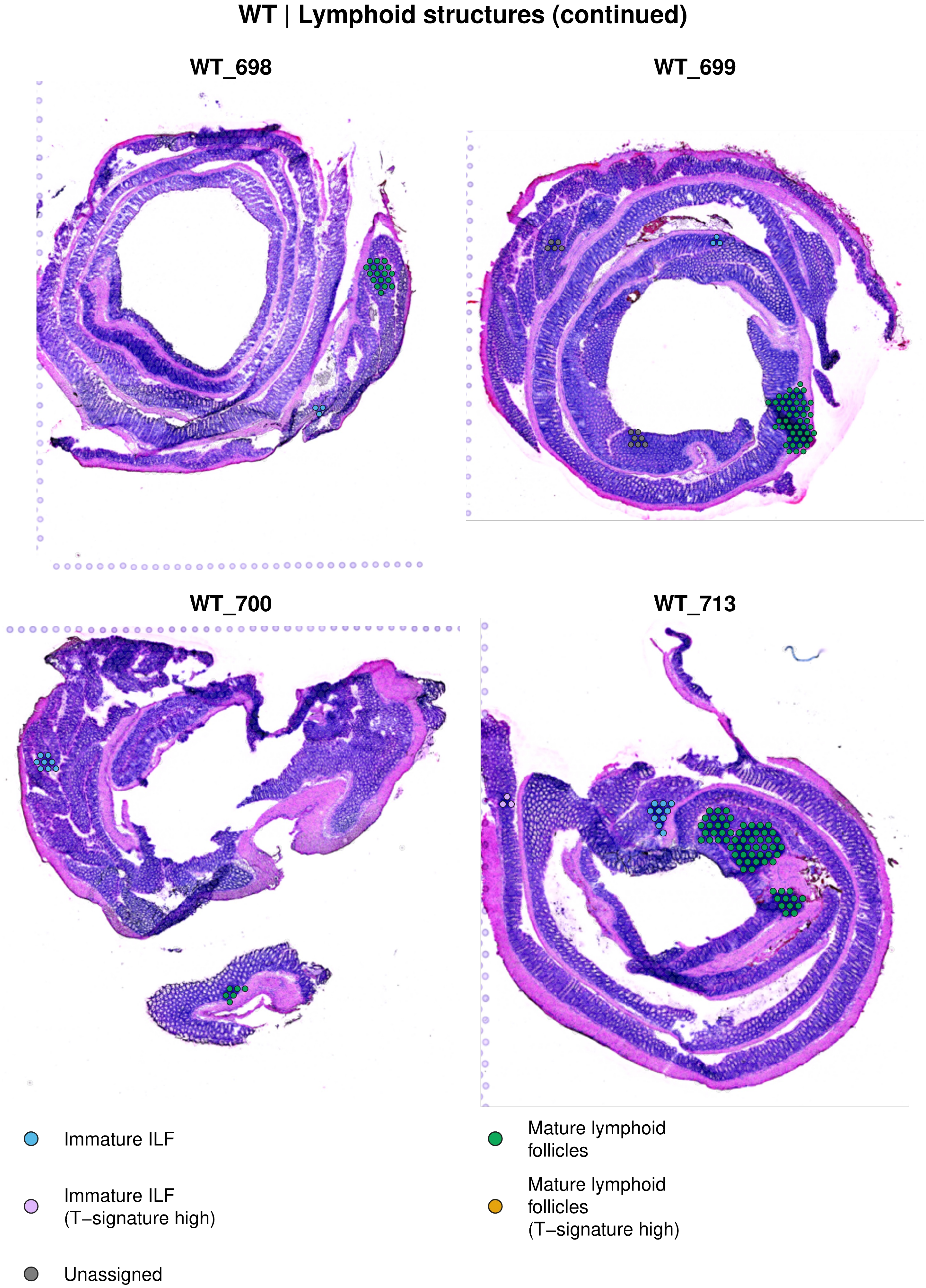


**Supplementary Figure S13 (continued). Spatial distribution, marker support, and size of colonic lymphoid structures.**
(B, continued) Spatial locations and classifications of lymphoid structures overlaid on corresponding hematoxylin and eosin (H&E)-stained colon sections. Colors identify immature isolated lymphoid follicles (ILFs), mature lymphoid follicles, their T-signature-high variants, and unassigned structures, as shown in the key. The continued pages include all eight WT and seven KO mice. Shown here are WT mice 698, 699, 700, and 713.

**B**

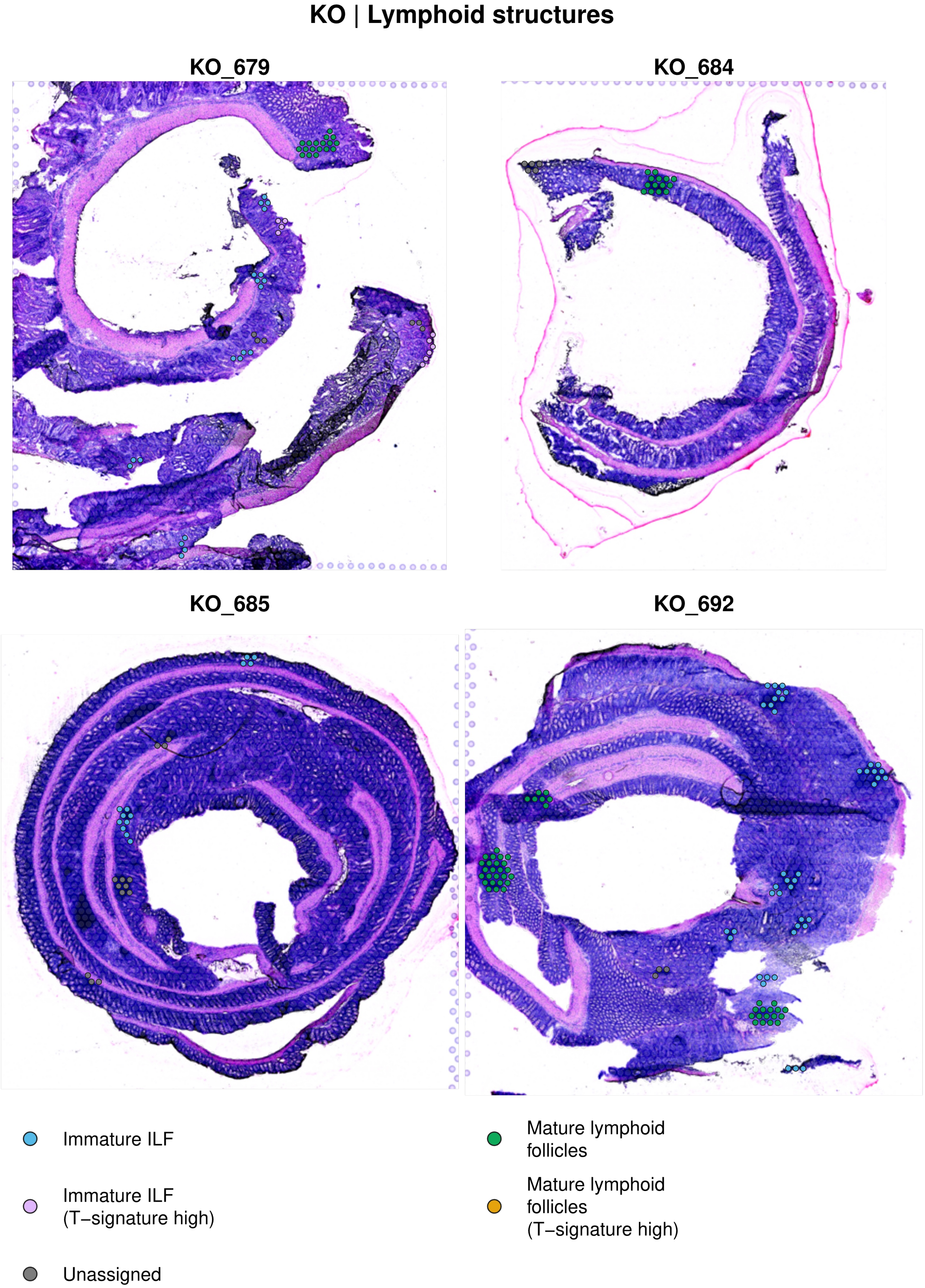


**Supplementary Figure S13 (continued). Spatial distribution, marker support, and size of colonic lymphoid structures.**
(B, continued) Spatial locations and classifications of lymphoid structures overlaid on corresponding hematoxylin and eosin (H&E)-stained colon sections. Colors identify immature isolated lymphoid follicles (ILFs), mature lymphoid follicles, their T-signature-high variants, and unassigned structures, as shown in the key. The continued pages include all eight WT and seven KO mice. Shown here are KO mice 679, 684, 685, and 692.

**B**

#### KO | Lymphoid structures (continued)

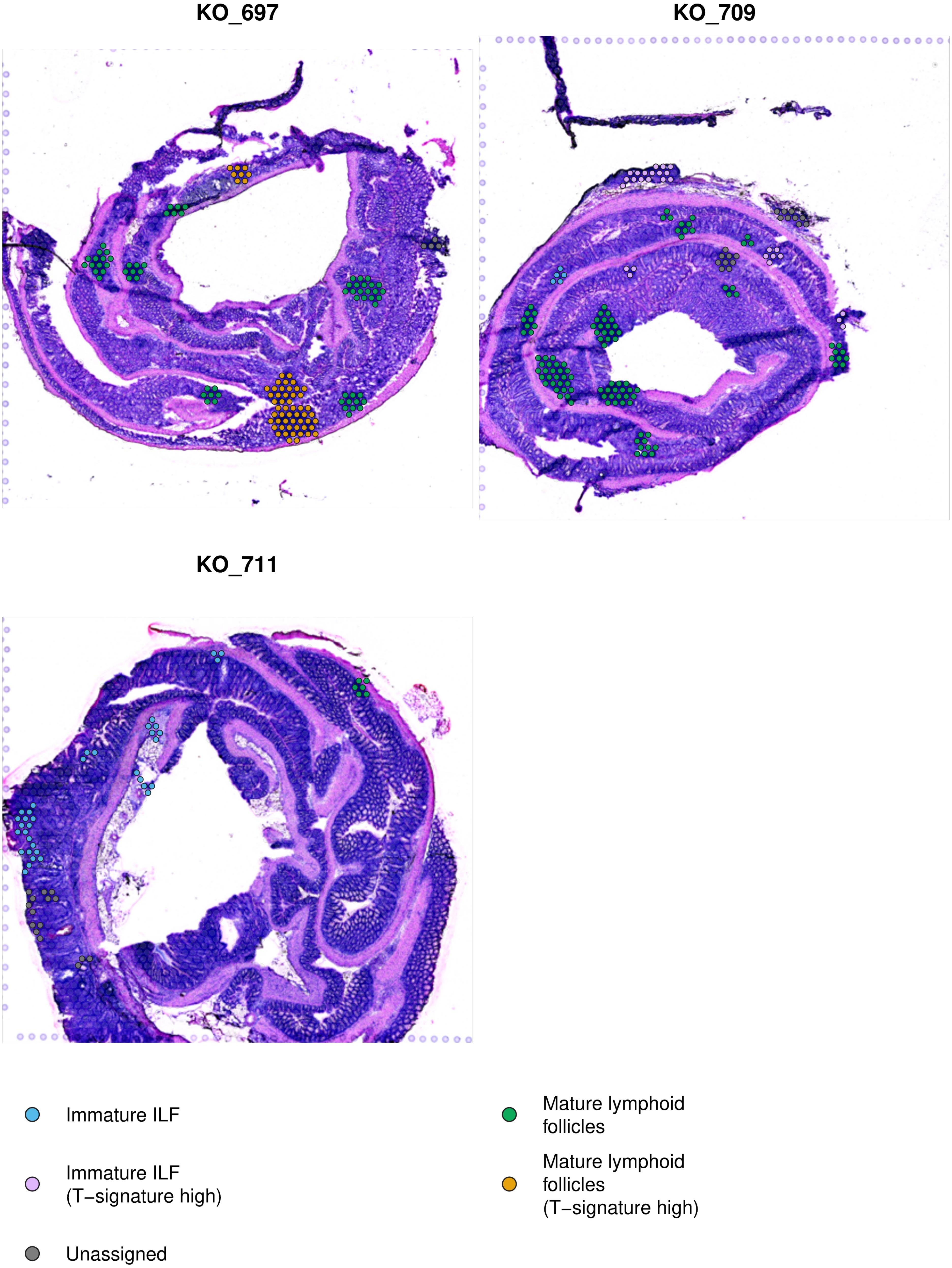


**Supplementary Figure S13 (continued). Spatial distribution, marker support, and size of colonic lymphoid structures.**
(B, continued) Spatial locations and classifications of lymphoid structures overlaid on corresponding hematoxylin and eosin (H&E)-stained colon sections. Colors identify immature isolated lymphoid follicles (ILFs), mature lymphoid follicles, their T-signature-high variants, and unassigned structures, as shown in the key. The continued pages include all eight WT and seven KO mice. Shown here are KO mice 697, 709, and 711.

### Supplementary Figure S13 (continued)

**C**

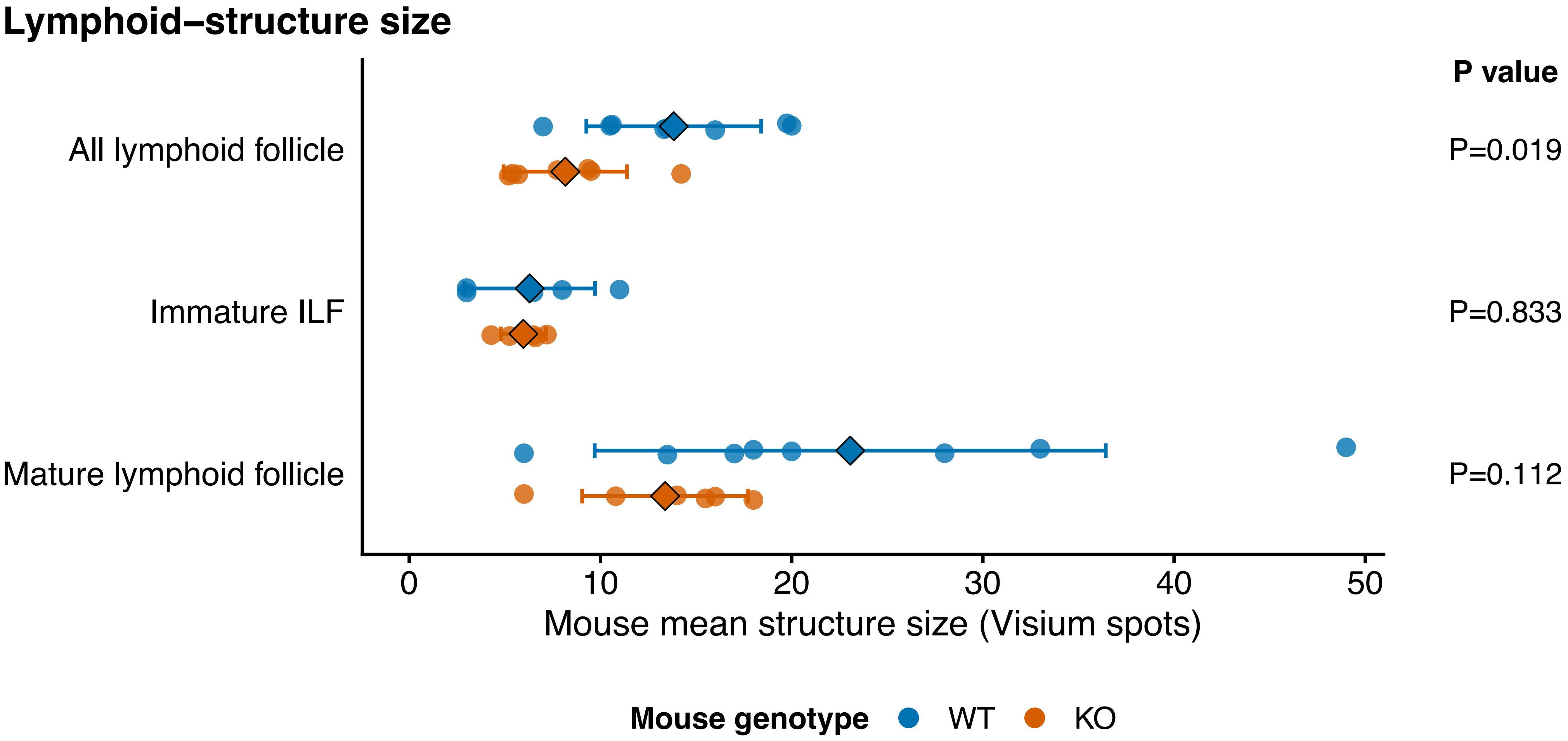


**D**

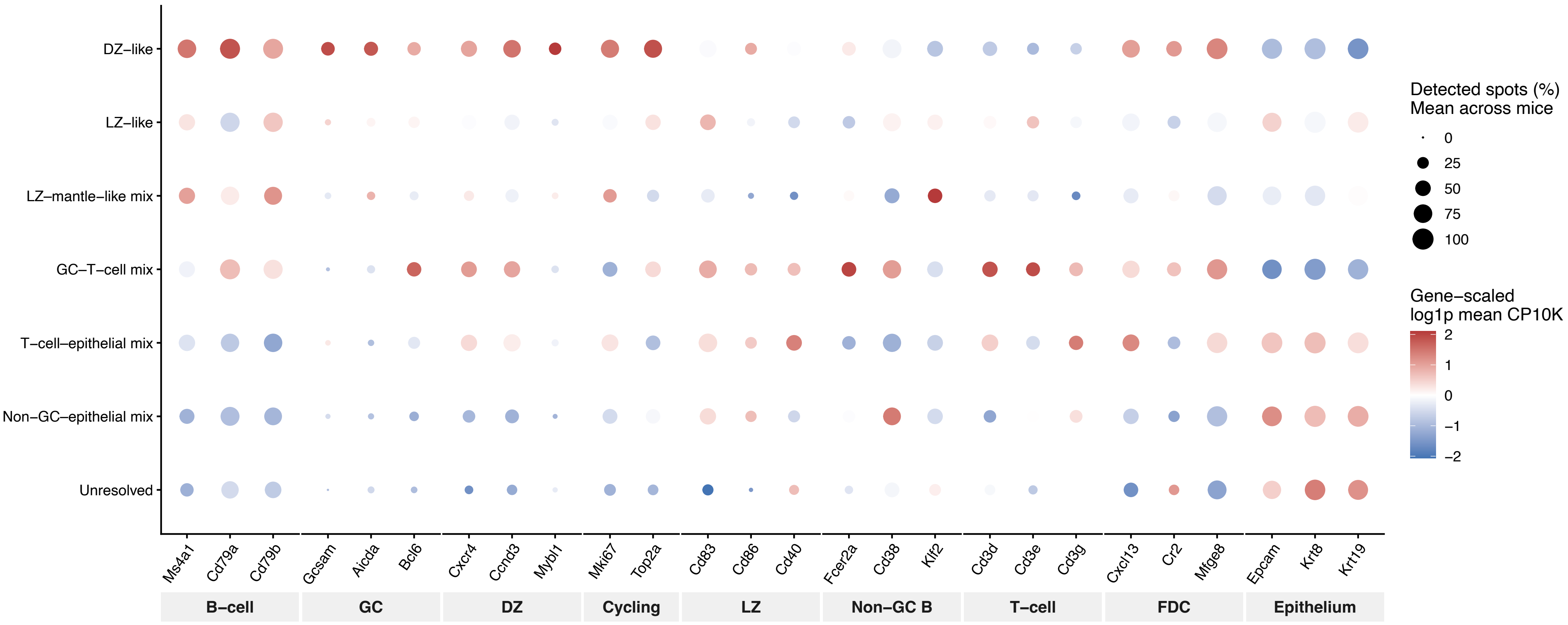


**Supplementary Figure S13 (continued). Spatial distribution, marker support, and size of colonic lymphoid structures.**
(C) Mean focus size per mouse, measured as Visium spots per structure. Circles represent mice, diamonds represent genotype means, and bars indicate SD. Sample sizes (WT/KO) are 8/7 for all structures, 5/5 for immature isolated lymphoid follicles (ILFs), and 8/6 for mature lymphoid follicles. T-signature-high variants are pooled with their parent classes. Displayed P values are from exact two-sided permutation tests of mouse-level means.
(D) Selected markers supporting the seven lymphoid spatial-compartment annotations. Color represents log1p mean counts per 10,000 (CP10K), scaled within each gene across compartments, and dot size represents the mean percentage of expressing spots. Mouse–compartment profiles with at least two spots receive equal mouse weight. GC, germinal center; DZ, dark zone; LZ, light zone.

### Supplementary Figure S14

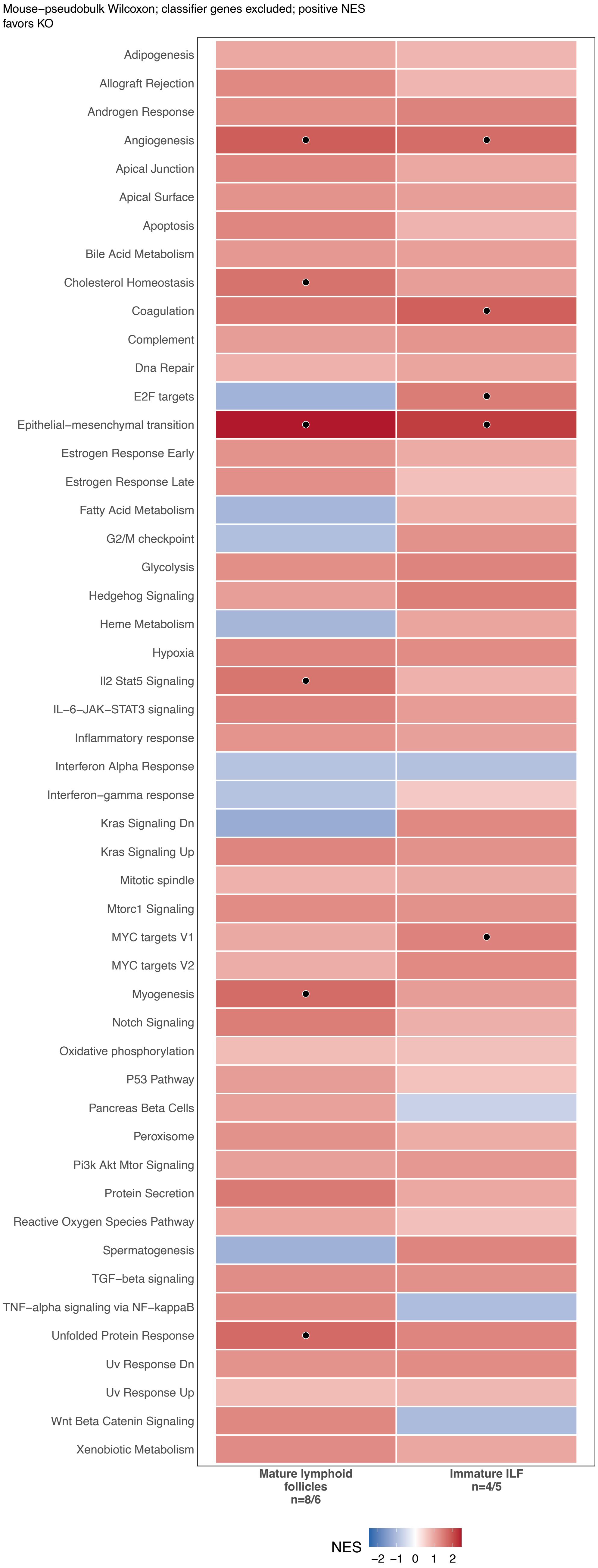


**Supplementary Figure S14. Hallmark pathway enrichment in mature lymphoid follicles and immature ILFs.**
Heatmap of Hallmark gene-set enrichment for KO versus WT comparisons within mature lymphoid follicles (8 WT and 6 KO mice) and immature isolated lymphoid follicles (ILFs; 4 WT and 5 KO mice). Expression comparisons used mouse-level pseudobulk profiles and Wilcoxon tests. Genes used for classification were excluded from pathway analysis. Rows represent Hallmark gene sets, and columns represent focus classes. Colors indicate normalized enrichment scores (NES), with positive values (red) indicating enrichment in KO and negative values (blue) indicating enrichment in WT. Black dots denote Benjamini–Hochberg false discovery rate ≤0.05 across the full tested Hallmark collection within each contrast. Sample sizes beneath the columns are shown as WT/KO.

### Supplementary Figure S15

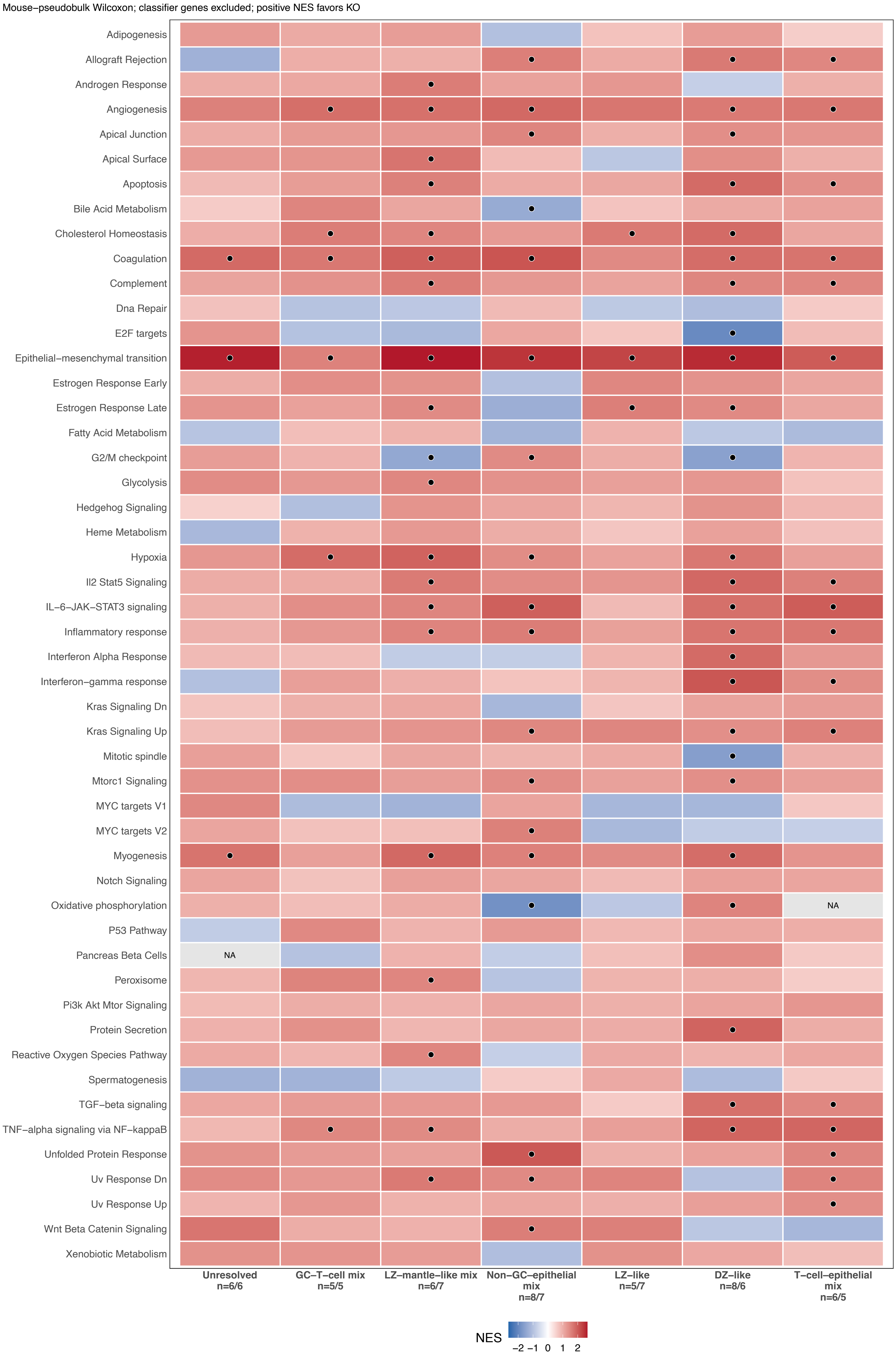



**Supplementary Figure S15. Hallmark pathway enrichment across lymphoid spatial compartments.**
Heatmap of Hallmark gene-set enrichment for KO versus WT comparisons within the seven annotated lymphoid spatial compartments. Expression comparisons used mouse-level pseudobulk profiles and Wilcoxon tests, with classifier genes excluded from pathway analysis. Colors indicate normalized enrichment scores (NES), with positive values (red) indicating enrichment in KO and negative values (blue) indicating enrichment in WT. Black dots denote Benjamini–Hochberg false discovery rate ≤0.05 across the full tested Hallmark collection within each contrast. Sample sizes beneath each column indicate the numbers of WT/KO mice contributing to that compartment. Gray cells labeled NA indicate unavailable results rather than zero enrichment. GC, germinal center; DZ, dark zone; LZ, light zone.

**Supplementary Figure S16**

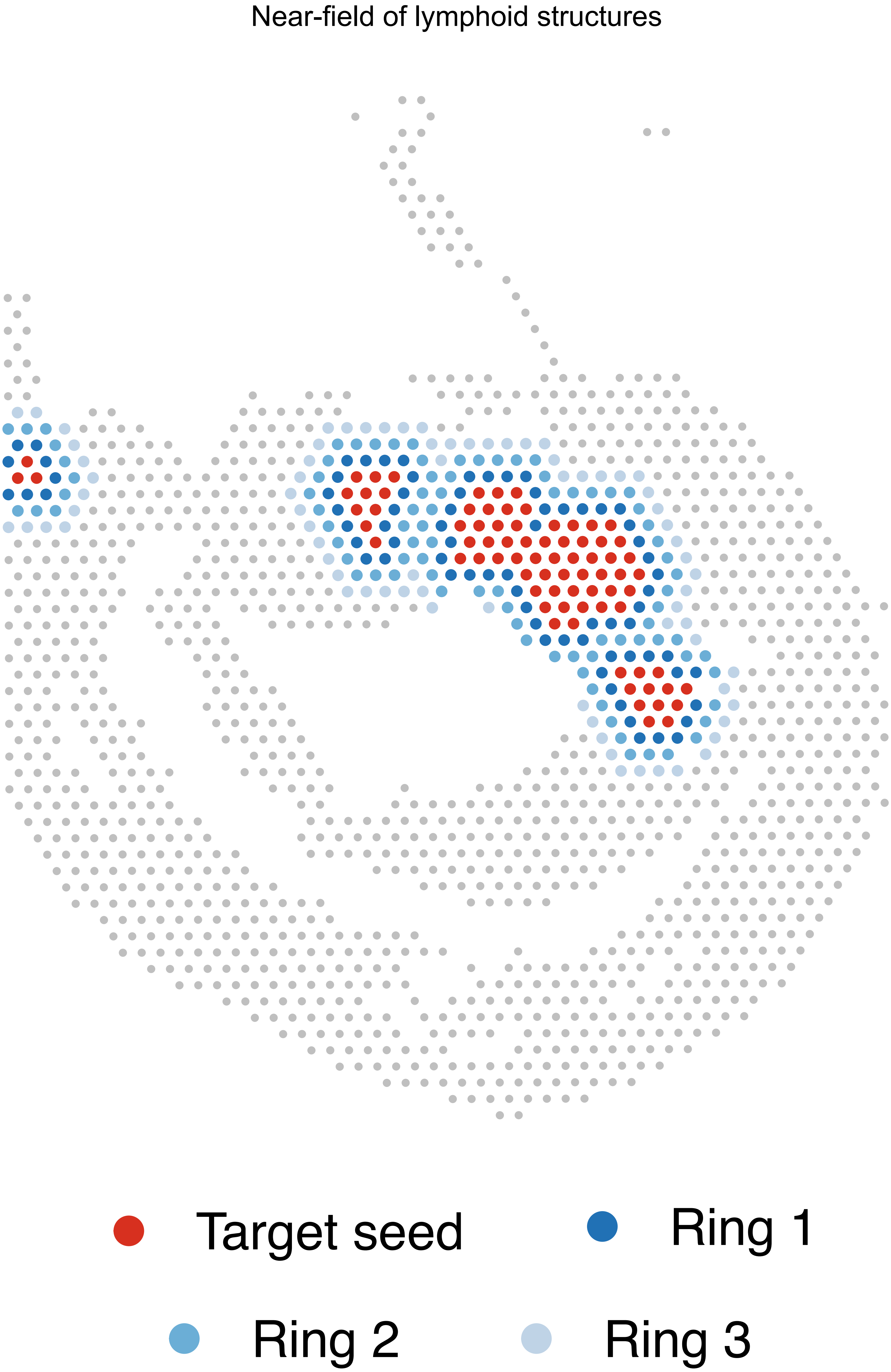


**Supplementary Figure S16. Definition of the tissue surrounding lymphoid structures.**
Representative Visium map from WT mouse 713 illustrating the surrounding-tissue domain used for spatial-pattern analyses. Red spots identify lymphoid structures. Dark, intermediate, and light blue indicate the first, second, and third external graph-distance rings, respectively. Ring 1 contains non-lymphoid spots directly adjacent to a lymphoid structure, and rings 2 and 3 extend by two and three adjacency steps. Gray spots indicate other tissue. Lymphoid interiors were excluded, and ring expansion could not traverse another lymphoid structure. The three rings around all structures within each mouse were combined into one analysis domain, counting overlapping spots once. This definition was applied separately to the eight WT and seven KO mice.
