## Supplementary Methods for "Loss of the RNA-binding protein PTBP1 in intestinal epithelial cells disrupts spatial organization of the mouse colonic mucosa"

### SUPPLEMENTAL METHODS

#### S1 Animals and experimental cohorts

Mice were raised and handled under the University of Illinois Urbana-Champaign Institutional Animal Care and Use Committee protocol 20119. The *Ptbp1* floxed and Villin-Cre lines were provided by Dr. Wenyan Mei [1]. Cre-negative mice served as wild-type (WT) controls. Intestinal epithelial cell (IEC)-specific knockout (KO) mice were *Ptbp1*$^{flox/flox}$; Villin-Cre$^{+/-}$. Sample processing and measurement order were randomized. Investigators were aware of genotype except during the blinded procedures described in S2–S4. Genotyping used the following primers, all written 5′ to 3′: floxed allele forward, CCCATAACTGTCCATAGACC; reverse, TGTTGGTAATGCCAGCACAG; Villin-Cre forward, TGTCCAATTTACTGACCGTACACC; reverse, CGCCTGAAGATATAGAAGATAATCG.

Mice were housed in groups of 3–5 under a 12-hour light/dark cycle at 21–23°C and 50%–60% relative humidity, with food and water available ad libitum. AIN-93M diet (Research Diets) was provided from postnatal day 21. Mice were on a C57BL/6 genetic background. Both male and female mice were used for histology, qPCR, western blotting and immunofluorescence. Mice were monitored daily in accordance with IACUC protocol 20119. No adverse events occurred during the study.

Detailed study plans were prepared before the study. No single primary outcome was designated. The study was not preregistered.

The experimental cohorts comprised 113 mice (54 WT and 59 KO), including the mouse whose Visium library was excluded after quality control. These cohorts comprised 36 WT and 41 KO mice for histological and biochemical analyses, 8 WT and 8 KO mice for spatial transcriptomics, 3 WT and 3 KO mice for colonic-segment immunofluorescence, and 7 WT and 7 KO mice for intestinal permeability (online supplemental figure S1). Published scRNA-seq data from six additional mice (three per genotype) were reanalyzed, giving 119 mice represented across the experimental cohorts and reused dataset.

No a priori power calculation was performed. Sample sizes for histological staining, immunofluorescence, qPCR, western blotting, and intestinal permeability were determined by the number of KO mice available at the time of each experiment. The spatial transcriptomics cohort size was determined by the number of available mice and the resources available for profiling. The scRNA-seq sample size was determined by the previously published dataset.

Animal inclusion criteria were specified before experimentation and comprised age matching for non-sequencing assays and litter matching for sequencing cohorts. No additional animal-level inclusion or exclusion criteria were specified. No animals were excluded from the non-spatial experimental cohorts. For spatial transcriptomics, library KO_691 was excluded because only 33.4% of reads were associated with tissue-covered spots, leaving eight WT and seven KO libraries. Quality-control criteria were established before genotype comparisons. Sample selection and quality-control procedures for individual assays and analyses are described in S2, S4, S6 and S10–S16.

Cohort sizes are summarized below. The mouse was the biological replicate; technical replicates, crypts, fields, cells, and spots were subsamples.

| Experiment | WT mice | KO mice | Sampling and analysis unit |
| --- | --- | --- | --- |
| Colon phenotyping cohort | 23 | 26 | Mouse |
| Swiss-roll histology subset | 10 | 11 | Crypt measurements summarized within mouse |
| Intestinal permeability assay | 7 | 7 | Mouse; 4-h plasma FITC–dextran endpoint |
| Colonic quantitative PCR | 26 | 30 | Mouse; technical duplicate reactions |
| Frozen-section immunofluorescence cohort | 6 | 5 | Mouse for REG3 quantification |
| Additional paraffin immunofluorescence cohort | 3 | 3 | Mouse; Ki-67 fractions averaged across crypts |
| Descriptive PTBP1 fluorescence validation | 1 | 1 | Two fields per mouse; no genotype-level inference |
| Western blotting | 4 | 4 | Mouse |

| Experiment | WT mice | KO mice | Sampling and analysis unit |
| --- | --- | --- | --- |
| Public single-cell RNA sequencing | 3 | 3 | Mouse is the biological replicate; some analyses test cells |
| Visium profiling before exclusion | 8 | 8 | One library per mouse |
| Visium after KO_691 exclusion | 8 | 7 | One library per mouse |

#### S2 Histology, morphometry and intestinal permeability

Six-week-old mice were euthanized by $CO_2$ asphyxiation, and colons were collected from 23 WT and 26 KO mice. A subset (10 WT/11 KO) was flushed with phosphate-buffered saline (PBS), opened longitudinally, and rolled from the distal end toward the proximal end to form Swiss rolls. Tissues were stored at −80°C until processing, embedded in Tissue-Tek optimal cutting temperature (OCT) compound (VWR), and cryosectioned at 10 µm using a Leica CM3050 S at −20°C. Sections were fixed in 95% ethanol for 15 seconds and stained with hematoxylin and eosin (H&E) as described previously [2]. Adjacent sections underwent Alcian blue–periodic acid–Schiff (AB–PAS) staining to detect acidic and neutral mucins [3]. Remaining sections were retained for subsequent experiments.

Slides were scanned using a Hamamatsu NanoZoomer system at 5×, 20×, and 40×. Crypt morphology was assessed in 10 randomly selected crypts per mouse from the proximal and distal colon. Crypt-length measurements included 10 WT and 11 KO mice; crypt-width and density measurements included five mice per genotype. Goblet cells were counted per crypt on AB–PAS sections from 10 mice per genotype by an investigator blinded to genotype, without regional stratification. Measurements were averaged within each mouse.

##### Intestinal permeability assay

Intestinal permeability was assessed in 15–18-week-old mice (seven WT and seven KO; four males and three females per group) by measuring circulating fluorescein isothiocyanate–conjugated dextran (FITC–dextran) after oral administration. Mice were fasted for 12 h with free access to water. FITC–dextran (average molecular weight, 4 kDa; Sigma-Aldrich, 46944) was freshly prepared in PBS at 60 mg/mL and administered by oral gavage at 150 µL per mouse (9 mg per mouse).

Blood samples (approximately 30–50 µL) were collected from the tail tip at 2 and 4 h after gavage into EDTA-containing amber tubes and immediately placed on ice. Plasma was separated by centrifugation at 6,200 × g for 5 min at 4°C. Samples were diluted 1:10 in PBS (8 µL plasma plus 72 µL PBS), and fluorescence was measured using a SpectraMax M2e multimode microplate reader (Molecular Devices) at excitation/emission wavelengths of 495/525 nm.

FITC–dextran standards prepared in PBS at 0.0375, 0.075, 0.15, 0.30 and 0.60 µg/mL were measured alongside the samples. FITC–dextran concentrations were interpolated from the standard curve and multiplied by 10 to account for the sample dilution, yielding concentrations in the original plasma. The 4-h measurements were used for the genotype comparison without subtraction of pre-gavage fluorescence. Each mouse was an independent biological replicate; genotypes were compared using a two-sided Welch’s t-test.

#### S3 RNA isolation and quantitative PCR

Whole-colon tissue (1 cm per mouse; 26 WT/30 KO) was flash-pulverized in liquid nitrogen and lysed in TRIzol (Thermo Fisher Scientific). RNA was purified using the Direct-zol RNA Miniprep Plus Kit (Zymo Research), and cDNA was synthesized using the High-Capacity cDNA Reverse Transcription Kit in an Applied Biosystems 2720 Thermal Cycler.

SYBR Green PCR Master Mix was used on an Applied Biosystems StepOnePlus or 7500 Real-Time PCR System. Reactions were performed in technical duplicate by an investigator blinded to group allocation. Relative transcript abundance was quantified against gene-specific serial-dilution standard curves [2] and normalized to the geometric mean of *Rpl7a*, *Actb*, and *Tbp* [4]. Primers are listed in online supplemental table S7.

#### S4 Immunofluorescence and image quantification

OCT Swiss-roll sections (6 WT/5 KO) and paraffin-embedded longitudinal sections from an additional cohort (3 WT/3 KO) were used. Paraffin tissue was sectioned at 7 µm using a Leica RM2255 rotary microtome and deparaffinized and rehydrated as previously described [2]. Immunofluorescence followed published procedures with section- and target-specific modifications [2, 5].

OCT sections were fixed in 4% paraformaldehyde, permeabilized, and blocked at room temperature in serum-containing buffer with 1% bovine serum albumin. Primary antibodies were incubated overnight at 4°C: mouse anti-PTBP1, clone A-4 (Santa Cruz Biotechnology, sc-515282; 1:50); anti-REG3B (Bio-Techne, AF5110; 1:100); and anti-REG3G (LifeSpan BioSciences, LS-B15393; 1:50). Paraffin sections for Ki-67 underwent heat-induced antigen retrieval before blocking and overnight incubation at 4°C with Alexa Fluor 488-conjugated anti-Ki-67, clone SolA15 (Thermo Fisher Scientific, 53-5698-82; 1:100). PTBP1 was detected with CruzFluor 488-conjugated mouse IgG3-binding protein (Santa Cruz Biotechnology, sc-533673; 1:100). REG3B and REG3G were detected with Alexa Fluor 555-conjugated donkey anti-sheep IgG (Abcam, ab150178; 1:500) and Alexa Fluor 488-conjugated goat anti-rabbit IgG (Abcam, ab150081; 1:500), respectively (online supplemental table S7). DAPI (Thermo Fisher Scientific, 62248; 1 µg/mL) was applied for 10 minutes. Slides were mounted in ProLong Gold Antifade Reagent and imaged on Zeiss LSM 700 or LSM 880 confocal microscopes at 20×, 40×, or 63×. Acquisition settings were held constant within each staining batch.

Image quantification was blinded and used QuPath 0.5.1 [6], Fiji/ImageJ 1.54p [7], and Python 3.13.3. For PTBP1 validation, DAPI-positive nuclei were segmented using top-hat background correction, adaptive local thresholding, and morphological filtering. Border-touching objects and objects outside 150–4,000 pixels were excluded. Mean nuclear PTBP1 fluorescence was measured using identical settings. Two nonoverlapping fields from one WT and one KO mouse provided descriptive validation only.

REG3 channels were separated, and well-oriented crypts with intact epithelial architecture were selected. REG3B quantification used five proximal and five distal crypts per mouse; REG3G used five representative crypts per mouse. Signal within epithelial crypt regions of interest (ROIs) was normalized to DAPI-positive nuclear area. Crypt values were averaged to one value per mouse, or one value per region per mouse for regional REG3B comparisons.

For Ki-67, epithelial crypt ROIs were annotated in QuPath, and all analyzable crypts in each acquired image were included. DAPI-positive epithelial nuclei were identified, and Ki-67 positivity was classified using a fixed fluorescence threshold established from background and representative fields before genotype comparison. Settings were applied uniformly within staining batch. The Ki-67-positive fraction was the number of positive epithelial nuclei divided by all DAPI-positive epithelial nuclei per crypt, followed by averaging across crypts within mouse.

#### S5 Protein isolation and Western blotting

Frozen whole-colon tissue from four mice per genotype was pulverized under liquid nitrogen and lysed in SDS-based buffer containing protease and phosphatase inhibitors [8]. Lysates from the same mice were separated by SDS-PAGE and transferred to PVDF membranes. Membranes were blocked with 5% nonfat dry milk and incubated with anti-phosphorylated STAT3 (pSTAT3; Tyr705) (Abcam, ab76315; 1:5,000), anti-total STAT3 (Cell Signaling Technology, 9139; 1:1,000) or mouse monoclonal IgG1 anti-β-actin (Santa Cruz Biotechnology, sc-47778; 1:1,000), followed by HRP-conjugated goat anti-rabbit IgG (Cell Signaling Technology, 7074S; 1:2,000) for pSTAT3 or HRP-conjugated horse anti-mouse IgG (Cell Signaling Technology, 7076S; 1:2,000) for total STAT3 and β-actin (online supplemental table S7). Where applicable, membranes were stripped and reprobed for β-actin.

Blots were developed with SuperSignal West Dura Extended Duration Substrate and imaged and quantified using the Thermo Fisher Scientific iBright system and analysis software. Each pSTAT3 and total STAT3 signal was normalized to its β-actin loading control, and the activation ratio was calculated as follows.

$$\frac{\left(\text{pSTAT3} / \beta\text{-actin}\right)}{\left(\text{total STAT3} / \beta\text{-actin}\right)}$$

#### S6 Single-cell preprocessing and annotation

Previously generated colonic single-cell RNA sequencing (scRNA-seq) data from three WT and three KO mice were obtained from BioProject PRJNA1027348. In the original study, three-month-old male WT and KO littermates were selected for scRNA-seq, with littermate status specified as an a priori inclusion criterion [5]. Reads were aligned to mm10 with GENCODE vM25 annotation [9] using STARsolo 2.7.11b [10], with --soloFeatures Gene SJ and otherwise default parameters to retain gene-expression and splice-junction counts.

Data were analyzed using Seurat 5.3.0 in R 4.4.2 [11]. Gene–barcode matrices were imported using Read10X(). Cells with > 500 and < 10,000 detected genes and < 20% mitochondrial transcripts were retained (online supplemental figure S2A). Samples were merged and normalized using SCTransform [12, 13]. Principal component analysis (PCA) used 3,000 variable features; the first 30 principal components (PCs) supported nearest-neighbor graphs, Leiden clustering, and uniform manifold approximation and projection (UMAP). Cell types were assigned using cluster-enriched markers identified with FindAllMarkers() and established canonical markers. IECs were identified using *Epcam*, *Vil1*, and *Cdh1*, subsetted and reclustered using the same workflow.

#### S7 Trajectory inference and epithelial indices

IEC trajectories were inferred using Monocle3 1.4.26 [14], with pseudotime rooted in the *Lgr5*-expressing stem-cell cluster.

Regional identity and crypt-depth maturation were scored using singscore 1.26.0 [15], based on within-cell gene ranks and centered gene-set scores. Regional markers were informed by published mouse-colon maps [16, 17]. The proximal program comprised *Car1*, *Hmgcs2*, *Mettl7b*, and *Fabp2*; the distal program comprised *Slc26a3*, *B4galt1*, *Ly6g*, *Prdx6*, *Tgm3*, *Eno3*, and *Car4*. The proximal–distal index was the centered proximal-minus-distal score, with positive values indicating proximal identity. Panels represented composite programs; *Slc26a3* and *Car4* are shared absorptive-lineage markers rather than exclusively distal markers.

Crypt-depth programs represented stem cells (*Lgr5*, *Olfm4*, *Ascl2*, *Smoc2*), transit-amplifying cells (TAC; *Mki67*, *Top2a*, *Tpx2*, *Ube2c*), absorptive progenitors (AP; *Mki67*, *Pcna*, *Car1*, *Slc26a3*), and mature colonocytes (*Car1*, *Slc26a3*, *Aqp8*, *Krt20*). Scores were standardized across cells and converted to relative state weights using a softmax transformation ($\beta = 1.5$). The weighted mean of ordered states 0–3 was centered by subtracting 1.5; positive values indicated crypt-top maturation and negative values crypt-base identity. Concordance with pseudotime was assessed by Spearman correlation.

Indices were summarized by the median for each sample–cell-type combination containing at least 10 cells. Linear mixed-effects models included cell type as a fixed effect and sample as a random intercept, with Tukey-adjusted pairwise contrasts from emmeans 2.0.2. For progenitor-position analysis, Stem and TAC cells were combined; the proportion with crypt-depth index $> 0$ was calculated per sample and compared between genotypes using Welch’s t-test.

#### S8 Epithelial differential expression and regulons

KO–WT expression differences were tested across pooled IECs and within annotated populations using Seurat FindMarkers, retaining genes detected in at least 25% of cells in either group. Differentially expressed genes (DEGs) required Bonferroni-adjusted $p < 0.05$ and an absolute $\log_2$ fold change ($|\log_2 FC|$) $> 1$. Using org.Mm.eg.db version 3.20.0, we identified pooled IEC DEGs annotated to the Gene Ontology terms “defense response” (GO:0006952) or “immune response” (GO:0006955), including their descendant terms, and counted genes annotated to both categories only once in the combined total (online supplemental table S2). Genes were mapped to Entrez identifiers using AnnotationDbi 1.68.0 and org.Mm.eg.db 3.20.0 and ranked by average $\log_2 FC$ for gene set enrichment analysis (GSEA) using clusterProfiler 4.14.6 [18, 19]. For proximal and distal mature colonocytes, WT-dominant and KO-dominant states were pooled within each regional lineage. KO *Krt13*+*Clu*+ distal mature colonocytes were compared with WT distal mature colonocytes. These tests used cells as observations; the lymphoid analyses in S14 used mouse-level pseudobulk profiles.

IEC regulons were inferred using pySCENIC 0.12.1 [20] with default parameters. Regulon area under the curve (AUC) scores were matched to IEC barcodes, added as a separate Seurat assay, and compared between KO and WT cells using two-sided Welch’s t-tests in SeuratExtend’s WaterfallPlot, without multiple-testing correction. Targets of the top 50 KO-enriched and top 50 WT-enriched regulons underwent Hallmark overrepresentation analysis using clusterProfiler and mouse Hallmark gene sets retrieved with msigdbr [21]. All regulon targets formed the background; enrichment p-values were Benjamini–Hochberg (BH)-adjusted, with a false discovery rate (FDR) $< 0.05$ considered significant. Heatmaps displayed mean AUC by cell type and genotype, scaled within regulon.

#### S9 Splice-junction analyses

STARsolo splice-junction coordinates and unique molecular identifier (UMI) counts were analyzed using the MARVEL 2.0.5 droplet workflow [22]. KO–WT junction usage was compared across pooled IECs and within annotated populations, using the pooling and genotype comparisons described in S8. $\Delta PSI$ was the KO-minus-WT difference in percent spliced in (PSI)/junction usage. Differential splice junctions (DSJs) required nominal $p < 0.05$ and $|\Delta PSI| \geq 5$ percentage points. Genes containing at least one DSJ were retained for enrichment analysis. *Ptbp1* junctions were mapped to transcript annotations and evaluated relative to the floxed exon 3–8 interval, chr10:79,858,752–79,860,194 in mm10.

Mouse PTBP1 cross-linking and immunoprecipitation (CLIP) annotations were obtained from POSTAR3 (accessed June 2026) [23]. Records supporting figure 4F originated from HITS-CLIP in C2C12 myoblasts (E-MTAB-414; ERR039255 and ERR039256) [24] and were labeled Piranha_0.01. CLIP annotations were matched by gene symbol to DSJ-associated genes to identify candidate direct targets by gene-level overlap. Reported counts summed database records, retaining transcript-specific annotations at identical coordinates; they therefore represent records rather than unique binding sites. Mouse-level mean floxed-region *Ptbp1* junction counts per IEC were compared using a one-sided Welch’s t-test for the prespecified reduction in KO compared with WT.

For online supplemental figure S7C, counts from two *Hnrnpa1* nonsense-mediated decay (NMD)-associated junctions were summed within each mouse and epithelial state and normalized as 10,000 × (summed junction counts + 1)/(summed *Hnrnpa1* expression + 1). WT and KO were compared within the same annotated state, including *Krt13*+*Clu*+ distal mature colonocytes, using one-sided Wilcoxon rank-sum tests (alternative: KO > WT), without multiple-testing correction.

#### S10 Visium profiling and epithelial analyses

Sixteen litter-matched male mice (8 WT/8 KO), aged 10–11 weeks, were euthanized by $CO_2$ asphyxiation. Colons were prepared as Swiss rolls, snap-frozen for 30 seconds in liquid nitrogen-chilled isopentane/2-methylbutane (99%; Thermo Fisher Scientific, 019387), embedded in Tissue-Tek OCT and stored at −80°C. Sequential 10 µm cryosections were placed directly onto 6.5 × 6.5 mm oligo-barcoded capture areas of 10x Genomics Visium Spatial Gene Expression slides and H&E stained. Visium processing was performed at the Cytometry and Microscopy to Omics core. Libraries were prepared using the Visium Spatial Gene Expression kit v1 (10x Genomics).

Libraries were sequenced on two Illumina NovaSeq 6000 S4 lanes, with 28-nt Read 1, 150-nt Read 2 and two 10-nt index reads. FASTQ files were generated and demultiplexed using Space Ranger 1.1. Subsequent analysis used Space Ranger count 3.0.1 with default parameters against mm10-2020-A, generating filtered gene-by-spot UMI count matrices and registered spatial coordinates. Across the 16 profiled libraries, 876–2,476 tissue-covered spots were detected; per-library median detected genes per spot ranged from 874 to 4,617, and RNA-read Q30 values were 90.4%–92.3%.

Data were analyzed in Seurat 5.3.0. Protein-coding genes were retained using Ensembl gene-biotype annotations, and ribosomal-protein genes were removed. KO_691 was excluded because only 33.4% of reads were associated with tissue-covered spots, leaving 8 WT and 7 KO libraries. Libraries were merged and SCTransform-normalized without further integration or batch correction. PCA used 3,000 variable features and 25 PCs for nearest-neighbor graphs, Leiden clustering [25], and UMAP. Compartment markers were identified using FindAllMarkers. Epithelial-associated spots were subsetted, SCTransform-normalized, and reclustered using 3,000 variable features and 25 PCs for nearest-neighbor graphs and UMAP. Leiden clustering used resolution 0.6. Retained clusters were annotated as six epithelial domains representing crypt-base and crypt-top regions of the proximal, middle, and distal colon.

Pooled epithelial KO–WT differential expression was tested in SCT-normalized spots using Seurat FindMarkers with the Wilcoxon rank-sum test. The same test was applied separately within each epithelial domain. Genes were required to be detected in at least 25% of spots in either genotype and to have an absolute average $\log_2$ fold change of at least 0.5. DEGs were retained at Bonferroni-adjusted $p \leq 0.05$. Positive $\log_2$ fold changes indicated higher expression in KO. These comparisons used individual spots as observations, without mouse-level aggregation. Domain markers were identified by comparing each domain with all other retained epithelial domains, pooling genotypes and using the same detection, fold-change, and adjusted-p thresholds while retaining positive markers only.

For GSEA, genes were tested using the same detection filter but without fold-change or significance filtering, then ranked by signed average $\log_2$ fold change (KO versus WT). Gene symbols were mapped to Entrez identifiers for Gene Ontology (GO) biological-process GSEA of pooled epithelial spots and individual domains. Within domains, duplicate identifiers retained the value with the largest absolute fold change. Domain-specific Hallmark GSEA used mouse gene sets retrieved with msigdbr. Analyses used clusterProfiler and gene sets containing 10–500 genes. BH correction was applied separately for each comparison and gene-set collection;

adjusted $p \leq 0.05$ defined significant enrichment. Positive and negative normalized enrichment scores indicated enrichment in KO and WT, respectively. Selected domain-specific pathway displays also included nonsignificant terms.

Spatial splice-junction analysis used MARVEL with STARsolo gene and junction counts matched to pooled epithelial spot barcodes. Gene counts were normalized to 10,000 per spot. Junctions were annotated using GENCODE vM25; novel junctions were excluded and analysis was restricted to protein-coding genes. Eligible genes were detected in >5% of spots in both genotypes, junctions in >5% of spots in either genotype, and mean $\log_2$(normalized gene expression + 1) across pooled spots exceeded 1. Junction usage was calculated from pooled junction counts divided by corresponding-gene counts, multiplied by 100. WT and KO were compared using 100 spot-label permutations without downsampling. DSJs required nominal $p < 0.05$ and an absolute junction-usage difference >5 percentage points. GO biological-process enrichment of associated genes used BH adjustment.

#### S11 Cell-state projection and colon unrolling

IEC states were projected from the scRNA-seq reference to Visium using Seurat SCT-normalized anchor transfer [26]. Transfer anchors were identified using FindTransferAnchors(), and MapQuery() generated prediction scores for each IEC state. Prediction scores were normalized to sum to one across IEC states within each spot, after replacing missing values with zero, and used to describe spatial epithelial patterns.

Unrolling included sections with preserved Swiss-roll architecture from three mice per genotype.

Paired-point line regions of interest (line ROIs) representing serosa-to-lumen transects across the epithelium were manually drawn in Fiji/ImageJ (V.1.54p), exported as ROI .zip files, and imported into R using read.ijzip() from the R package RImageJROI (V.0.1.3). For each line ROI, the two vertices were assigned as the serosal and luminal endpoints, denoted $u = \left(u_x, u_y\right)$ and $v = \left(v_x, v_y\right)$, respectively, based on the annotation orientation. Space Ranger spatial outputs provided full-resolution spot coordinates (tissue_positions.csv) and image scale factors (scalefactors_json.json), which were used to map spots to the high-resolution H&E image coordinate system. Only tissue-covered spots (in_tissue=1) were retained. The spot diameter in high-resolution pixels was calculated from the Space Ranger full-resolution spot diameter and high-resolution image scale factor $D_{\text{px}} = D_{\text{fullres}} h_{\text{hires}}$, where $D_{\text{fullres}}$ is the Space Ranger full-resolution spot diameter and $h_{\text{hires}}$ is the high-resolution image scale factor. The corresponding spot radius was calculated as $R = \frac{D_{\text{px}}}{2}$.

For each spot at position $p = (x, y)$ and each annotated transect, the normalized serosa–lumen coordinate was calculated by scalar projection $t = \frac{(x - u_x)(v_x - u_x) + (y - u_y)(v_y - u_y)}{(v_x - u_x)^2 + (v_y - u_y)^2}$, where $t = 0$ corresponds to the serosal endpoint and $t = 1$ corresponds to the luminal endpoint. The projected point on the transect was defined by $x_{\text{proj}} = u_x + t(v_x - u_x)$ and $y_{\text{proj}} = u_y + t(v_y - u_y)$, and the perpendicular distance from the spot to the transect was calculated as $d = \sqrt{(x - x_{\text{proj}})^2 + (y - y_{\text{proj}})^2}$. Spots were assigned to a transect if they satisfied $0 \le t \le 1$ and $d \le 1.2R$. When a spot met assignment criteria for multiple transects, it was assigned to the transect with the smallest perpendicular distance.

For colon unrolling, transects were ordered along the Swiss roll from proximal to distal colon and indexed as $i = 1, \ldots, n$, where $n$ is the total number of ordered transects in the tissue section. After ordering, the cumulative proximal–distal distance was initialized as $c_1 = 0$ and updated from successive serosal endpoints $u_i = (u_{x,i}, u_{y,i})$ as $c_i = c_{i-1} + \sqrt{(u_{x,i} - u_{x,i-1})^2 + (u_{y,i} - u_{y,i-1})^2}$ for $i = 2, \ldots, n$. For each spot assigned to transect $i$, the normalized proximal–distal coordinate was defined as $s = \frac{c_i}{c_n}$, where $s = 0$ corresponds to the proximal end and $s = 1$ corresponds to the distal end of the unrolled epithelium. For each assigned spot, the transect identifier, proximal–distal coordinate $(s)$, serosa–lumen coordinate $(t)$, and perpendicular distance $(d)$ were added to the Seurat object using AddMetaData().

Downstream spatial profiles of cell-state projection scores were generated by retaining spots with assigned $s$ and $t$ coordinates. For each axis, IEC-state scores were averaged within each mouse in 10 equal-width bins; genotype means and standard errors of the mean (SEMs) were then calculated across mice. Means and mean ± SEM bounds were smoothed separately using LOESS (span = 0.75, degree = 2), with negative lower bounds truncated at zero.

#### S12 Spatial co-expression networks

Weighted gene co-expression network analysis (WGCNA) [27] used epithelial Visium spots from three WT and three KO mice with valid unrolled coordinates. Raw counts were aggregated within mouse into five proximal–distal by three serosa–luminal equal-width bins spanning pooled coordinate ranges; bins with fewer than five spots were excluded. Genes were filtered using edgeR filterByExpr [28] with genotype groups and min.count = 5. Counts were TMM-normalized [29] and transformed to $\log_2$ counts per million (logCPM; prior.count = 1).

Signed co-expression networks used biweight midcorrelation and signed topological overlap [30]. The lowest tested soft-thresholding power achieving scale-free fit $R^2 \geq 0.8$ was selected; otherwise, the power with the highest fit was used. Modules contained at least 30 genes and were merged at cut height 0.25.

Module eigengenes were analyzed using maximum-likelihood linear mixed-effects models with lmerTest. Fixed effects were genotype, natural cubic splines for both spatial axes (3 degrees of freedom per axis), and genotype-by-spline interactions; mouse was a random intercept. Bins were weighted by spot count relative to the within-mouse mean. Each genotype-by-position interaction was tested by comparing the full model with a model omitting that interaction using a likelihood-ratio test. P-values were BH-adjusted across non-gray modules separately for each axis; adjusted $p < 0.05$ was considered significant.

For visualization, gene-level logCPM values were z-scored across mouse-specific bins and averaged within genotype and proximal–distal bin across available mouse-specific serosa–luminal bins. Thin lines represented individual genes and thick lines their module mean. GO biological-process enrichment was performed on module genes.

#### S13 Lymphoid structure identification and compartment assignment

##### Lymphoid focus identification and annotation

Lamina propria (LP) and lymphoid structure (LS) spots from the initial whole-tissue annotation (figure 5B–C) were reanalyzed using a weighted 60-gene lymphoid signature, including 14 literature-prioritized genes [31-34]. Original LS and LP labels supplied the training labels. Features required $\log_2$ fold change $\geq 0.35$, detection difference $\geq 0.10$, LS detection fraction $\geq 0.15$, and adjusted Wilcoxon $p \leq 0.01$, with a positive mean difference in at least 70% of at least four informative mice and a positive median mouse-level difference. Informative mice had at least five LS and 15 LP spots. Counts were log-normalized to 10,000 per spot; genes were standardized within mouse and clipped at ± 5. The score combined each spot’s signature score (65%) with the median over that spot and its immediate neighbors (35%). The cutoff (−0.043786) maximized mouse-balanced accuracy subject to mean specificity ≥ 0.90 against the original labels. Neighbors were connected within 1.25 native spot spacings. Foci required at least three connected score-positive spots and one spot with a detected priority gene or a score ≥ 0.249320.

Focus annotation combined marker detection, weighted program scores and spatial organization, followed by constrained nearest-prototype classification. Direct B-cell and follicular dendritic cell (FDC) support required scores ≥ 0.50 and the marker-detection criteria below. Molecular maturity required at least one B-supported spot, one FDC-supported spot, and a connected island of at least two B- or FDC-supported spots. Weaker B-cell and group 3 innate lymphoid cell/lymphoid tissue inducer (ILC3/LTi) support required scores ≥ 0.15 and the corresponding marker-detection criteria below. Prototype classification required at least two broad supporting programs and normalized distance separation ≥ 0.25; lower-confidence foci remained Unassigned.

Marker programs, relative weights and direct detection criteria used for focus annotation are listed below.

| Program | Genes with weights | Direct support per spot |
| --- | --- | --- |
| ILC3/LTi | *Rorc* 2; *Il7r* 1.5; *Ccr6* 1.5; *Kit* 1 | At least 2 genes including *Rorc*; ≥3 usable program genes overall |
| B follicle | *Ms4a1* 2; *Cd79a* 2; *Cd79b* 1.5; *Cd19* 1.5 | At least 2 genes including *Ms4a1* or *Cd79a*; ≥3 usable overall |
| FDC network | *Cxcl13* 2; *Cr2* 2; *Mfge8* 0.5 | Both *Cxcl13* and *Cr2*; ≥2 usable overall |
| T cell | *Cd3d* 2; *Cd3e* 2; *Trbc1* 1; *Trbc2* 1 | At least 2 genes including *Cd3d* or *Cd3e*; ≥2 usable overall |
| *Ccl19*/Ccl21 stroma | *Ccl19* 2; *Ccl21a* 2 | Both genes |

| Program | Genes with weights | Direct support per spot |
| --- | --- | --- |
| HEV support | *Madcam1* 2 | *Madcam1*; optional supporting program |
| GC identity | *Gcsam* 2; *Nuggc* 2; *Rgs13* 1.5; *S1pr2* 1.5; *Aicda* 1.5; *Bcl6* 1 | At least 2 genes including *Gcsam*, *Nuggc*, *Rgs13* or *S1pr2*; ≥3 usable overall |
| DZ | *Cxcr4* 2; *Ccnd3* 2; *Mcm5*, *Mcm7*, *Pcna*, *Cenpf*, *Ccnb1* and *Cdk1* each 0.5 | At least 2 genes including *Cxcr4* or *Ccnd3*; ≥3 usable overall |
| LZ | *Cd83* 2; *Cd86* 2; *H2-DMa* 1; *H2-Oa* 1; *Nfkbia* 1 | At least 2 genes including *Cd83* or *Cd86*; ≥3 usable overall |

FDC, follicular dendritic cell; GC, germinal center; HEV, high endothelial venule; ILC3/LTi, group 3 innate lymphoid cell/lymphoid tissue inducer; DZ, dark zone; LZ, light zone.

Developing structures were classified as immature isolated lymphoid follicles (ILFs); mature isolated lymphoid follicles and colonic-patch candidates were combined as mature lymphoid follicles. Review reassigned three initially immature foci as Unassigned and added a descriptive T-signature-high modifier to seven immature and four mature foci. This modifier was assigned by review rather than a numerical T-score cutoff. Final assignments were projected onto matched H&E images (figure 7B; online supplemental figure S13B).

Focus-level UMAP (figure 7A) used 17 standardized features describing marker-support fractions, B/FDC and T-cell islands, B/T topology, and GC score summaries, with five neighbors, cosine distance, and min_dist = 0.1. Each point represented one focus. UMAP visualized similarities; annotations were determined from marker and spatial evidence.

Focus-class marker dotplots summarized counts per 10,000 (CP10K) and the fraction of expressing spots within each focus, averaged across foci within mouse and class, then across mice with equal mouse weight. Color represents log1p mean CP10K and dot size the mean expressing-spot percentage (online supplemental figure S13A).

##### Lymphoid structure frequency and size per mouse

Frequency was calculated as foci per 1,000 tissue spots for each mouse, including zero-count mice. T-signature-high variants were pooled with their parent categories. Unassigned foci were included in the all-structure category but excluded from immature and mature categories.

Genotype mean differences were tested by exhaustive two-sided permutation across all 6,435 assignments of eight WT and seven KO mice.

Focus size was the number of Visium spots per focus, averaged within mouse and category. Mice without a focus in that category were excluded: all structures, 8 WT/7 KO; immature ILFs, 5 WT/5 KO; mature lymphoid follicles, 8 WT/6 KO. T-signature-high variants were pooled with parent categories, and Unassigned foci were included in the all-structure measure. Mouse-mean differences were tested by exhaustive two-sided genotype-label permutation preserving group sizes. Frequency and size plots show mouse-level values and genotype mean ± standard deviation (SD) (figure 7C; online supplemental figure S13C).

##### Annotation of lymphoid spatial compartments

B-follicle, GC-identity, DZ and LZ scores were weighted means of within-mouse standardized marker expression, standardized with equal total weight per mouse and averaged over each spot and its immediate neighbors. Smoothing and connected-island calculations were restricted to the same physical focus.

The four smoothed scores were centered without further variance scaling and subjected to PCA. Leiden clustering used two PCs, 20 neighbors and resolution 0.8. Ten clusters were consolidated into seven marker-supported compartments: DZ-like, LZ-like, LZ–mantle-like mix, GC–T-cell mix, T-cell–epithelial mix, Non-GC–epithelial mix, and Unresolved. UMAP and H&E projections visualized these compartments.

Compartment marker dotplots used mouse–compartment profiles with at least two spots, averaged with equal mouse weight. Color represented log1p mean CP10K scaled within gene across compartments; dot size represented the mean detected-spot percentage (online supplemental figure S13D).

#### S14 Lymphoid differential expression and Hallmark enrichment

KO–WT expression comparisons used mouse-level pseudobulk profiles and Wilcoxon tests within lymphoid compartments. Classifier genes were excluded from Hallmark GSEA. Positive normalized enrichment scores indicated KO enrichment and negative scores WT enrichment; $FDR < 0.05$ denoted significance. The selected LZ-like and DZ-like comparisons included 5 WT/7 KO and 8 WT/6 KO mice, respectively (figure 7F; online supplemental figure S15).

The same framework was applied to mature lymphoid follicles (8 WT/6 KO) and immature ILFs (4 WT/5 KO; online supplemental figure S14). Other compartment comparisons included Unresolved (6 WT/6 KO), GC–T-cell mix (5/5), LZ–mantle-like mix (6/7), Non-GC–epithelial mix (8/7), and T-cell–epithelial mix (6/5; online supplemental figure S15).

#### S15 Single-cell reference annotation and spatial abundance estimation

##### Single-cell reanalysis and non-IEC annotation

The same colonic scRNA-seq dataset was reanalyzed in Scanpy 1.11.5 [35] to refine non-IEC annotations. Cells met the quality-control criteria in S6, and genes detected in at least three cells were retained. Counts were normalized to 10,000 per cell and log1p-transformed. The 3,000 most highly variable genes were selected with sample as the batch key, scaled without zero-centering, and capped at 10. A neighbor graph used 30 PCs and 15 neighbors; Leiden clustering used resolution 0.8.

Clusters were manually annotated using canonical markers, Wilcoxon-ranked markers, and marker-panel scores. Epithelial clusters were combined into one IEC category. The reference comprised 7,711 cells (3,584 IECs and 4,127 non-IECs), assigned to 15 categories. Non-IEC cells were displayed in the full-reference UMAP; marker dotplots used gene-scaled mean log-normalized expression and expressing-cell percentages (online supplemental figure S12). Annotations were transferred to raw-count cells for cell2location signature estimation.

##### Spatial abundance estimation using the single-cell reference

cell2location 0.1.5 [36] used raw counts. Reference gene filtering used cell_count_cutoff = 5, cell_percentage_cutoff2 = 0.03, and nonz_mean_cutoff = 1.12, retaining 14,632 genes. Negative-binomial regression estimated reference signatures with sample-specific batch effects over 500 epochs. Spatial mapping used 13,763 shared genes across 15 libraries, sample-specific batches, an expected 30 cells per location, and detection_alpha = 20. Reference and spatial posterior estimates used 1,000 samples. Cell2location-inferred B-cell abundance within DZ-like compartments was expressed as cells per spot (figure 7G). Spots were averaged within each focus, and foci were weighted equally within each mouse (8 WT/6 KO). Genotypes were compared using an exhaustive two-sided mouse-label permutation test.

### S16 Spatial pattern analyses around lymphoid structures

#### Spatial domains and pattern detection within mice

Analyses included 27,638 quality-controlled tissue spots from eight WT and seven KO mice. Surrounding tissue comprised the first three external graph-distance rings around all lymphoid structures. Adjacency connected spots within 1.25 native spot spacings. Ring expansion excluded lymphoid interiors and could not traverse another structure. Rings were combined within mouse, counting overlapping spots once, to define one surrounding-tissue domain per mouse (online supplemental figure S16).

Eligible domains contained at least 20 spots and ten adjacency edges. Genes required expression in at least three spots and ten total counts; mitochondrial genes were excluded. Expression was log1p-normalized to 10,000 counts using complete spot library sizes. Tests used expression and physical coordinates separately for each mouse.

SPARK-X assessed expression–location association with library-size adjustment [37]. Moran’s I used a one-sided analytical test for positive spatial autocorrelation [38]. Mark-weighted Ripley’s K [39] used two-sided permutation analysis with 9,999 permutations over radii of 0–3.1 spot pitches in 0.1 increments. Within each mouse and method, p-values were BH-adjusted across testable genes before classifier-gene exclusion. Spatial patterns were called at $q < 0.05$; ineligible results were untestable, not negative.

#### Genotype comparison and pathway overrepresentation

After excluding 88 classifier genes, 10,789 eligible genes were tested per method. For each gene, genotype differences in the proportion of mice with a detected spatial pattern were assessed by two-sided Fisher’s exact tests, requiring at least three testable mice per genotype. Eligibility was gene-specific (*S100a9*: 4 WT/5 KO). Method-specific lists used $p < 0.05$. Direction indicated more frequent spatial-pattern detection, not higher transcript abundance (figure 7H).

GO biological-process overrepresentation used each method’s tested-gene background and ancestor-inclusive mouse annotations from org.Mm.eg.db 3.20.0 and GO.db 3.20.0. Analysis required at least three selected mapped genes and gene sets of 10–500 genes. Upper-tail hypergeometric p-values were BH-adjusted across tested terms separately for each method and reporting set; $q < 0.05$ denoted significance (figure 7I).

##### Spatial visualization of *S100a9*

*S100a9* expression was visualized in representative WT and KO sections using Seurat SpatialFeaturePlot with feature-wise color scaling and no user-specified expression cutoffs.

#### S17 Statistical conventions and software

The mouse was the independent biological replicate for phenotypic measurements, quantitative PCR, inferential immunofluorescence, and Western blotting; nested measurements were averaged within mouse or mouse–region. The PTBP1 comparison of one mouse per genotype was descriptive. Body-weight trajectories used a mixed-effects model with genotype, age, and their interaction as fixed effects and mouse as the repeated factor, followed by Šídák-adjusted genotype comparisons at each age. Genotype comparisons for *Reg3b* and *Reg3g* qPCR, REG3B and REG3G immunofluorescence, and the pSTAT3/STAT3 ratio (figure 3D, E, and I) used two-sided Mann–Whitney U tests; proximal and distal REG3B measurements were tested separately. Other two-group mouse comparisons used two-sided Welch’s t-tests unless stated otherwise; associations were tested with Spearman correlation. Data are presented as mean ± SD unless specified otherwise; body-weight trajectories and spatial profiles are shown as mean ± SEM.

Differential IEC subtype proportions were analyzed using propeller in the speckle R package [40], with sample as the replicate and genotype as the grouping variable. Spatial epithelial domain proportions were also analyzed using propeller, with each mouse as the replicate and genotype as the grouping variable. Proportions were calculated among retained annotated epithelial spots within each mouse. Significance was assessed after FDR adjustment. Analysis-specific units, tests, and multiple-testing corrections are described above.

Statistical assumptions were checked and satisfied. Where applicable, normality was assessed using Shapiro–Wilk tests and Q–Q plots of observations or model residuals. Checks also addressed independence, measurement scale, distributional assumptions and influential observations, together with residual behavior, variance structure, model convergence and permutation exchangeability, as applicable. Spatial analyses checked expression–coordinate alignment, neighbor structure and null-model specification; enrichment analyses checked gene identifiers, the eligible background and gene-set membership.

Phenotypic analyses used GraphPad Prism 11.0.2; computational analyses used R 4.4.2, Python 3.13.3, and the software versions specified above.

#### Supplemental effect estimate for figure 7K

Using the 0–0.15 µg/mL working calibration applied in the figure 7K analysis and the 10-fold dilution correction, the mean KO−WT difference in 4-h FITC–dextran concentration was 0.298 µg/mL (95% CI 0.060–0.536 µg/mL; two-sided Welch’s t-test, $p = 0.0195$; seven mice per genotype). The confidence interval is conditional on the fitted calibration and does not include calibration uncertainty.
